# Evolutionary integration through time reflects a mosaic of constraint and adaptation

**DOI:** 10.64898/2026.12.15.774215

**Authors:** Alexus S. Roberts-Hugghis, Edward D. Burress, Kassandra L. Ford, Katherine A. Corn, Kory M. Evans, David Haberthür, Marcel P. Haesler, Ruslan Hlushchuk, Mary A. Kishe, Mikki Law, Nick Peoples, Pooja Singh, Ole Seehausen

## Abstract

Evolutionary integration continues to be investigated across diverse biological systems to understand its relationship with phenotypic diversification. To date, studies have primarily quantified integration across extant species without considering ancestral covariance patterns. However, inferring how integration strength and structure emerge as diversification unfolds can clarify whether it signifies ancestral constraint or ecological adaptation. With oral and pharyngeal jaw morphology from 169 ecomorphologically diverse Neotropical and Lake Victoria cichlid species, we introduce an approach to reconstruct the evolution of integration through time. Using this approach, we examine how evolutionary history and trophic diversification impact the trajectory of integration over macroevolutionary versus microevolutionary timescales. Integration between the two jaw systems decays through time to moderate strength in both radiations, though this occurs more rapidly and extensively during adaptive radiation in Lake Victoria. Conversely, integration within each jaw system remains relatively constant at low strength throughout diversification in both radiations. Though trophic diversification does not impact the long-term trajectory of integration, integration strength varies between contemporary guilds. Altogether, our analyses suggest that integration reflects a mosaic of evolutionary contingency, functional constraint, and ecological adaptation, depending on the phylogenetic and structural scale. Thus, a comparative, through-time lens is critical when assessing patterns of integration.

## Main

Integration – the correlated evolution of traits or sets of traits across a group of related species^1,2^ – is often deemed a mediator of phenotypic diversification. As such, many studies have aimed to uncover the processes generating macroevolutionary patterns of trait covariance. Evolutionary trait relationships have been found to reflect hierarchical and interacting intrinsic properties, such as the degree of genetic variation, genetic architecture, and its expression given genetic linkage, epistasis, and pleiotropy^3–7^; as well as the timing, rate, plasticity, and constraints of development^8–13^. Extrinsic functional demands can also impact trait relationships as biomechanically coupled traits respond in concert to selection regimes^12,14–17^. Despite understanding the processes shaping patterns of evolutionary integration, the rate at which covariance structure evolves in response to changing intrinsic and extrinsic conditions remains unclear (but see refs. 18, 19). Interrogating shifts in integration patterns through time and examining how these shifts vary across taxonomic groups, we can better understand influences on phenotypic covariance structure and how it relates to differences in the trajectory, extent, and rate of phenotypic diversification across the tree of life.

The fish feeding apparatus provides an excellent model to explore the feedbacks between functional ecology and integration as this system is composed of hundreds of musculoskeletal elements that work and evolve in coordination to perform prey capture (oral jaws) and processing (pharyngeal jaws) functions^20–23^. Current literature provides extensive evidence that functional coordination among oral jaw components supports the acquisition of specific prey types^24–28^, where a trade-off between force and mobility plays a substantial role in the evolution of this mechanical system^29–35^. As trophic morphology shifts along and orthogonal to the primary suction–biting axis of variation^36–38^, trait covariance structure among feeding elements is also modified^34,39–41^. Exemplifying how key functional transitions can alter trait covariance structure at the macroevolutionary scale, pharyngognathy – a specialized pharyngeal jaw configuration found in some ray-finned fish groups that strengthens the capacity to process hard prey – has been shown to increase integration across the feeding system^5,42,43^. When such ecomorphological transitions occur rapidly and repeatedly, such as during the process of adaptive radiation when a lineage proliferates into a diverse assemblage of ecomorphological specialists^44,45^, trait covariance structure changes and may also impact the process of adaptive radiation itself ^2,46,47^. Evolutionary integration may weaken as lineages diverge from the ancestral state of genetic, developmental, and/or functional properties^7,48,49^ and expand into new ecomorphological guilds that necessitate differences in covariance structure^50,51^. On the other hand, evolutionary integration may remain or even strengthen if stronger trait relationships lead to greater adaptive diversification^52,53^. By examining patterns of trait covariance through time and at varying structural scales within speciose, well-characterized adaptive radiations, we can identify how ancestral constraint and ecological adaptation contribute to shifts in the strength and structure of evolutionary integration.

Boasting over 1,700 described species that represent ∼10% of all freshwater fishes, the family Cichlidae is composed of major radiations endemic to Central and South American river systems, African river systems, East African Great Lakes, and two smaller radiations in India and Madagascar^54^. Whereas African riverine, Malagasy, and Indian cichlids comprise non-adaptive radiations characterized by allopatric sister species that express a mostly conserved phenotype^55^, those in the African Great Lakes are classic adaptive radiations with many closely related species existing in sympatry and displaying highly divergent phenotypes associated with ecological specialization. As a continental radiation, Neotropical cichlids represent a diverse assemblage of species distributed across highly connected lotic environments where many sympatric species are in larger rivers^56^, and there is evidence that several major subclades represent adaptive radiations^57,58^. From specialized piscivores to midwater plankton feeders, sifting detritivores, biting algivores, and more – Cichlidae showcases the incredible ecomorphological diversity present in acanthomorph fishes which have primarily diversified in the world’s ocean, but are otherwise underrepresented in freshwaters^37,59–61^. Thus, cichlids provide an excellent system to investigate the relationship between evolutionary integration and ecological diversification.

Here, we quantify metrics of evolutionary variance and covariance among oral and pharyngeal jaw structures across a representative assortment of Neotropical cichlids (NT) that have gradually diversified over ∼50-65 million years and Lake Victoria cichlids (LV) that have explosively diversified in the last ∼15 thousand years^62–64^. Contrasting the two radiations and trophic guilds within each radiation, we ask if and how patterns of trait covariance are impacted by evolutionary history and/or trophic ecology, and whether the relationship with either of these factors differs between diversification processes that have unfolded over macroevolutionary versus essentially microevolutionary timescales. Combining ancestral character estimation and simulation analyses in a phylogenetic comparative framework, we put forth an approach to reconstruct the evolution of integration through a clade’s history. With this approach, we quantified the strength of trait covariance over the course of adaptive radiation in NT and LV, thus determining to what extent integration observed among the products of each radiation reflect ancestral constraint versus ecological adaptation. We show that evolutionary integration is a complex product of interacting intrinsic and extrinsic factors that operate with temporal heterogeneity over the course of adaptive radiation, where the through-time trajectory of integration and its rate of change are strongly influenced by structural scale and evolutionary history.

## Results

We captured the diversity of feeding morphology in Neotropical and Lake Victoria cichlids using linear measurements characterizing the size, shape, and functionality of oral and pharyngeal jaw structures. With 20 shape ratios (Fig. 1) from over 500 specimens (Supplementary Table 1), traits were averaged across specimens and log-transformed, resulting in species mean, log shape ratios for 85 NT and 84 LV species (Supplementary Table 2). Adapting previous classifications, species were categorized into eight trophic guilds including omnivores (NT = 19; LV = 9), invertivores (NT = 14; LV = 20), piscivores (NT = 17; LV = 11), algivores (NT = 9; LV = 9), molluscivores (NT = 1; LV = 12), planktivores (NT = 1; LV = 17), non-sifting detritivores (NT = 9; LV = 6), and sifting detritivores (NT = 15; LV = 0), allowing us to examine the impact of ecology on variance-covariance patterns (Supplementary Table 2). Two time-calibrated, molecular phylogenies^65,66^ were used to conduct analyses within a phylogenetic comparative framework.

**Fig. 1:**
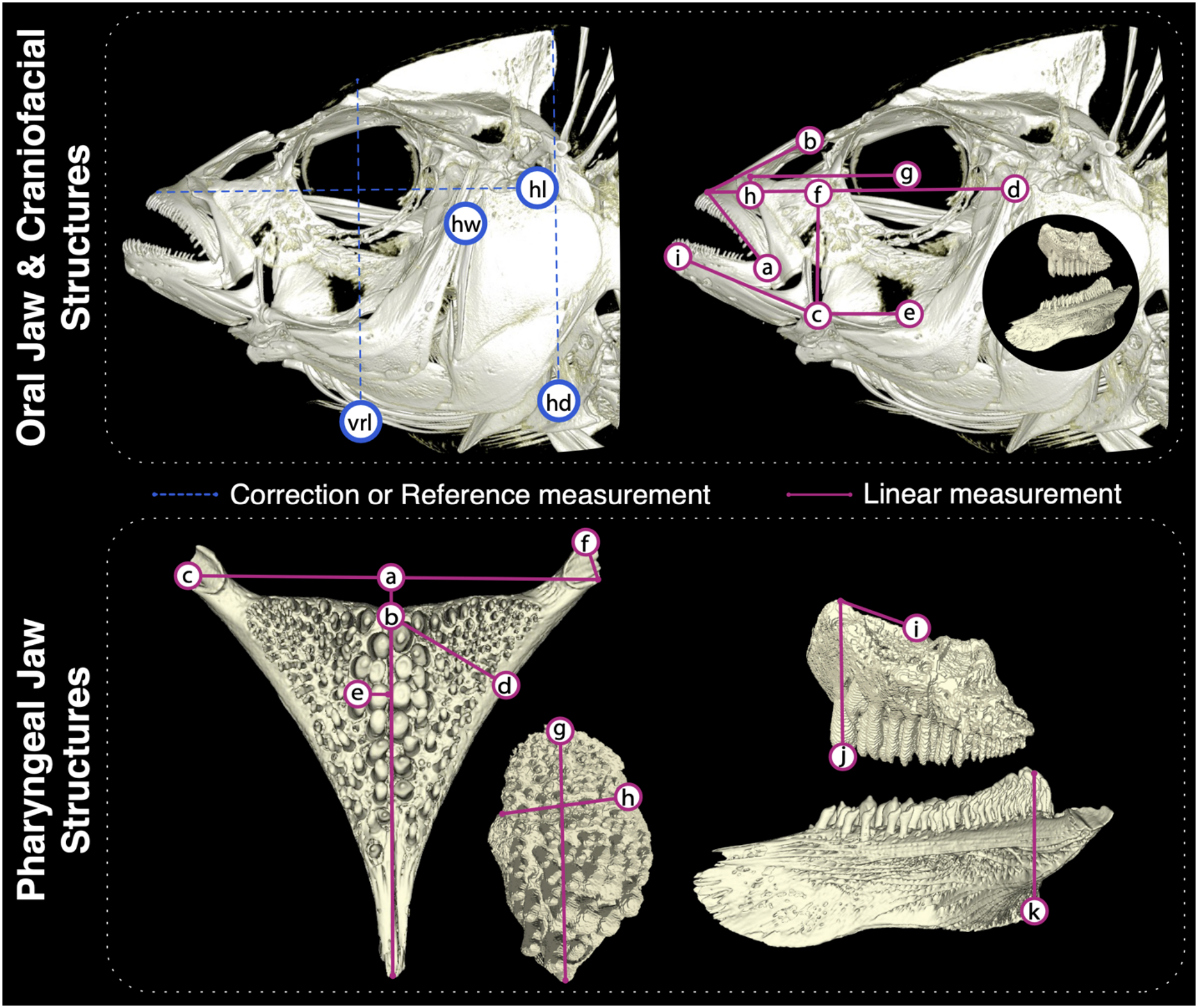
Linear measurements characterizing the size, shape, and functionality of the cichlid feeding system, depicted with Lake Victoria invertivore, *Paralabidochromis crassilabris*. Craniofacial traits used for geometric size correction and/or reference lines include head length (hl; also used as the horizontal reference line), head depth (hd), head width (hw; i.e., distance between the lateral edges of the cranium), and the vertical reference line (vrl). Oral jaws were characterized by measures of premaxillary dentigerous arm length (a), premaxillary ascending process length (b), gape (c; i.e., distance between the left and right lower jaw joints), oral cavity length (d), the horizontal and vertical positions of the lower jaw (e, f) and the maxilla-nasal joints (g, h), and lower oral jaw length (i). Inset image in righthand skull depicts the relative size and position of the pharyngeal jaws, characterized by measures of lower pharyngeal jaw length (a), suture length (b), posterior process width (c), posterior keel depth (k), dentigerous surface width (d), tooth width (e; averaged across the three largest teeth), and LE4 insertion length (f); as well as upper pharyngeal jaw length (g), suture width (h), anterior depth (j), and facet length (i).

### Tip-based phenotypic variance

A phylogenetic principal components analysis (pPCA) reveals the extraordinary phenotypic diversity showcased by Neotropical and Lake Victoria cichlids (Fig. 2A-B; Supplementary Table 3). Capturing ∼35.2% of the variance, pPC1 distinguishes species primarily based on pharyngeal jaw robustness, especially within the upper pharyngeal jaws. Here, species with wider pharyngeal jaw structures, larger pharyngeal teeth, and longer upper pharyngeal jaws – frequently found in guilds that heavily process their prey (e.g., molluscivores) – cluster towards positive pPC1 values. On the negative end of this axis, we find species belonging to several trophic guilds that feature more elongate lower pharyngeal jaws, typically papilliform pharyngeal teeth, and shorter upper pharyngeal jaws. Explaining ∼18% of the variance, pPC2 differentiates species based on the lengths of oral jaw structures where features become shorter and heads are more laterally compressed as pPC2 scores decrease.

**Fig. 2:**
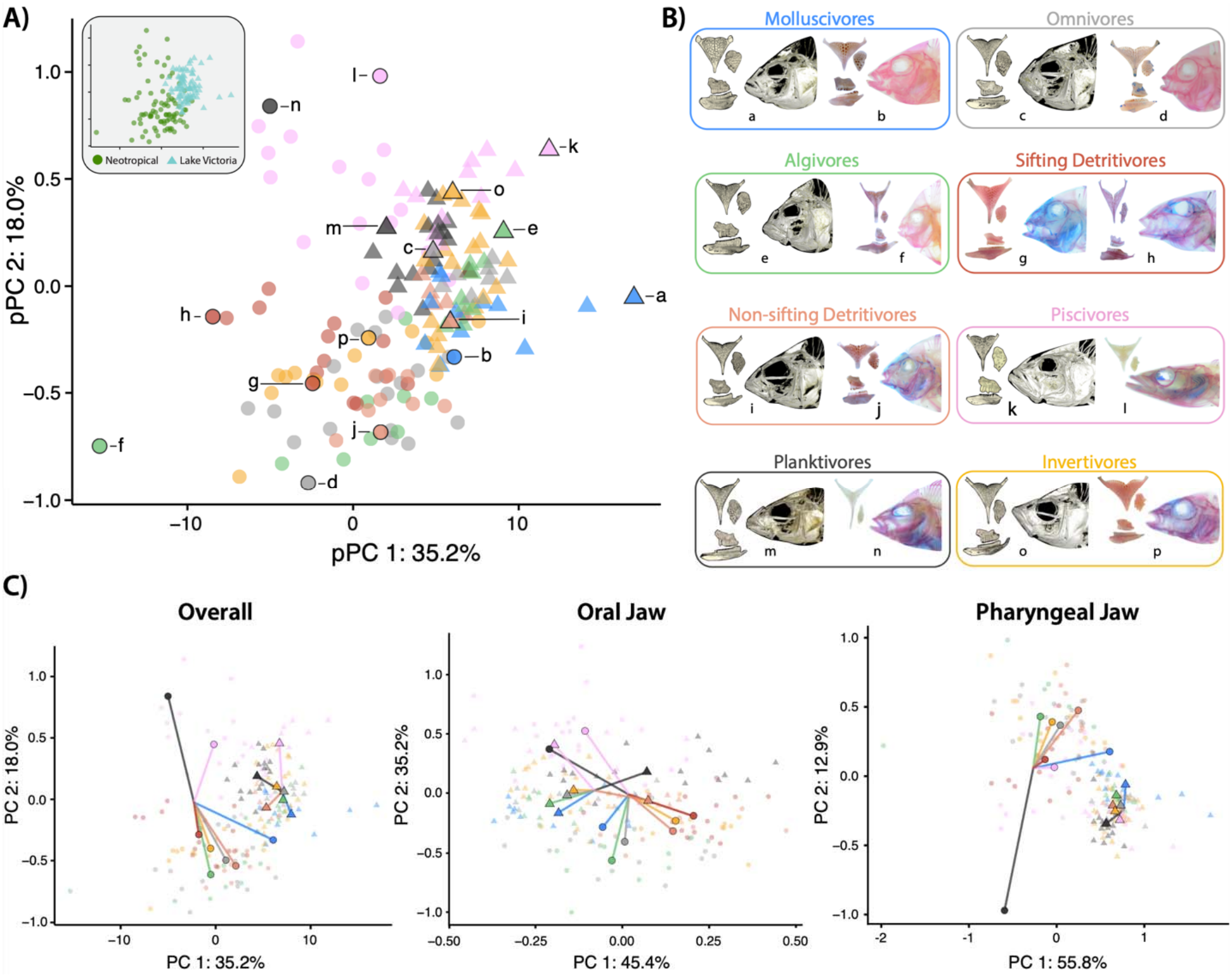
**(A)** Phylomorphospaces of 20 feeding-related traits depict the ecomorphological diversity present across trophic guilds in Neotropical and Lake Victoria cichlid radiations (inset). **(B)** Images exemplify select species in each trophic guild including *Labrochromis cf. theliodon* (a), *Herichthys cyanoguttatus* (b), *Neochromis sp. “unicuspid scraper”* (c), *Cleithracara maronii* (d), *Mbipia lutea* (e), *Symphysodon discus* (f), *Gymnogeophagus balzanii* (g), *Satanoperca daemon* (h), *Enterochromis cinctus* (i), *Vieja bifasciatus* (j), *Pyxichromis orthostoma* (k), *Crenicichla alta* (l), *Harpagochromis thereuterion* (m), *Chaetobranchus flavescens* (n), *Tridontochromis sp.* (o), and *Chiapheros grammodes* (p). **(C)** Guild-specific evolutionary trajectories from each radiation’s ancestral phenotype in phylomorphospaces of all traits (n = 20), oral jaw and craniofacial traits (n = 9), and pharyngeal jaw traits (n = 11).

Contrasting patterns of phenotypic disparity between the two radiations, Neotropical cichlids show significantly more variance than Lake Victoria cichlids when analyzing the full multivariate trait dataset, each jaw system, and 17 of 20 univariate traits (Figs. 2A & 3; Extended Data Fig. 1). These differences are primarily driven by the ecomorphological diversity in Neotropical piscivores, algivores, and invertivores. Considering radiation-specific patterns, piscivores and algivores show significantly more variance than other NT guilds, while piscivores and molluscivores show significantly more variance than other LV guilds (Fig. 3; Extended Data Fig. 2). Not only are these guilds more disparate, but they also occupy greater proportions of unique morphospace relative to other guilds within their respective radiations (Fig. 3). These unique guild-specific phenomes reflect the many significant differences in mean univariate trait values between trophic guilds (Extended Data Figs. 3 & 4).

**Fig. 3:**
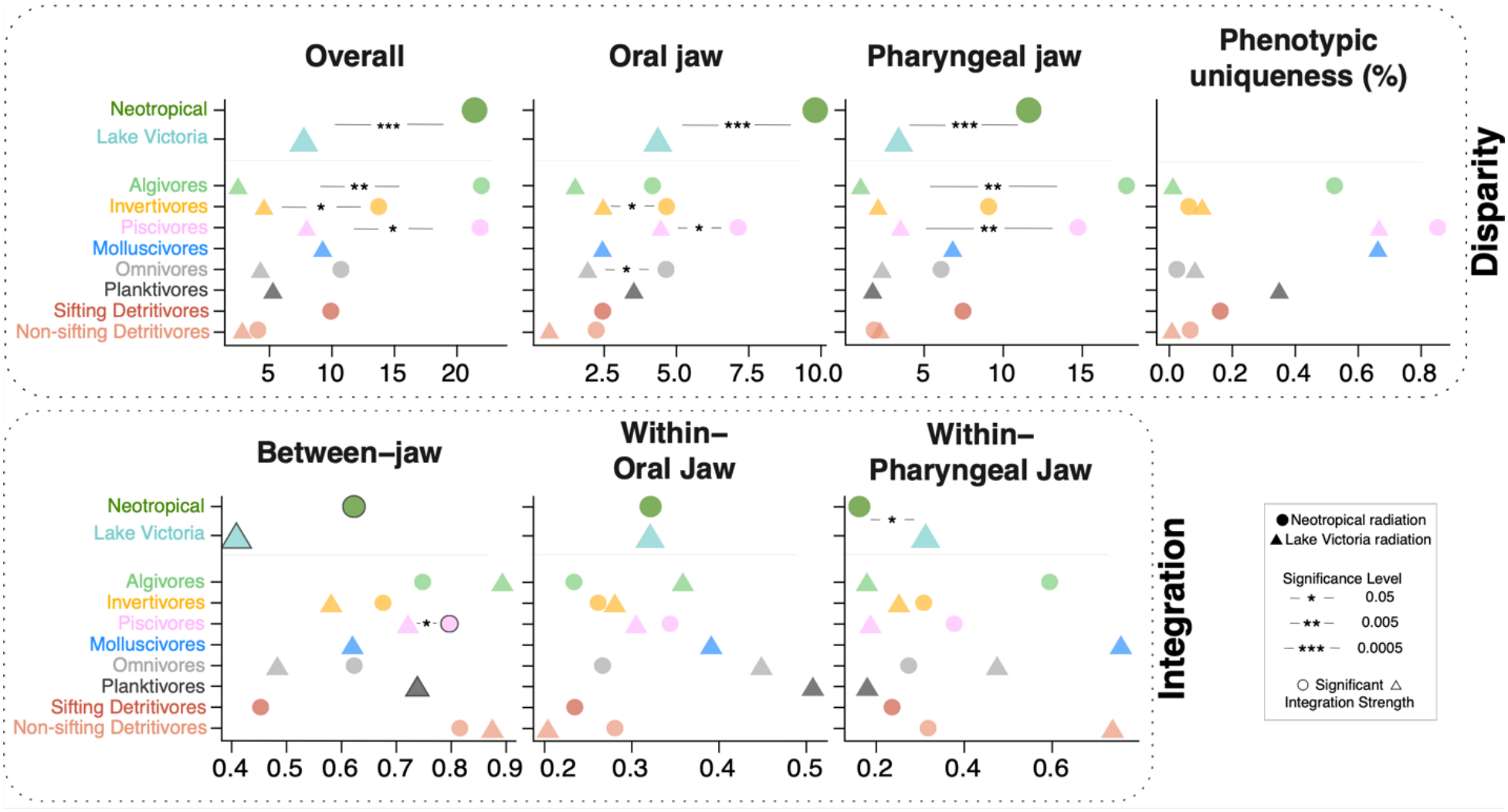
Tip-based estimates of phenotypic variance and covariance depicted for Neotropical and Lake Victoria radiations and each radiation’s trophic guilds. Phenotypic disparity computed across full-dimensional datasets of all traits (n = 20), oral jaw and craniofacial traits (n = 9), and pharyngeal jaw traits (n = 11). Phenotypic uniqueness represents the fraction of unique phenotypic space occupied by each guild across the first 4 phylogenetic principal component axes. Evolutionary integration between (rPLS) and within (Vrel) oral and pharyngeal jaw systems, where outlined shapes indicate significant integration (effect size ≥ 1.75 or p ≤ 0.05). Asterisks between plot points indicate significant pairwise differences between the radiations. Significant pairwise differences between guilds within each radiation are presented in Extended Data Figs. 2 and 5.

**Fig. 4:**
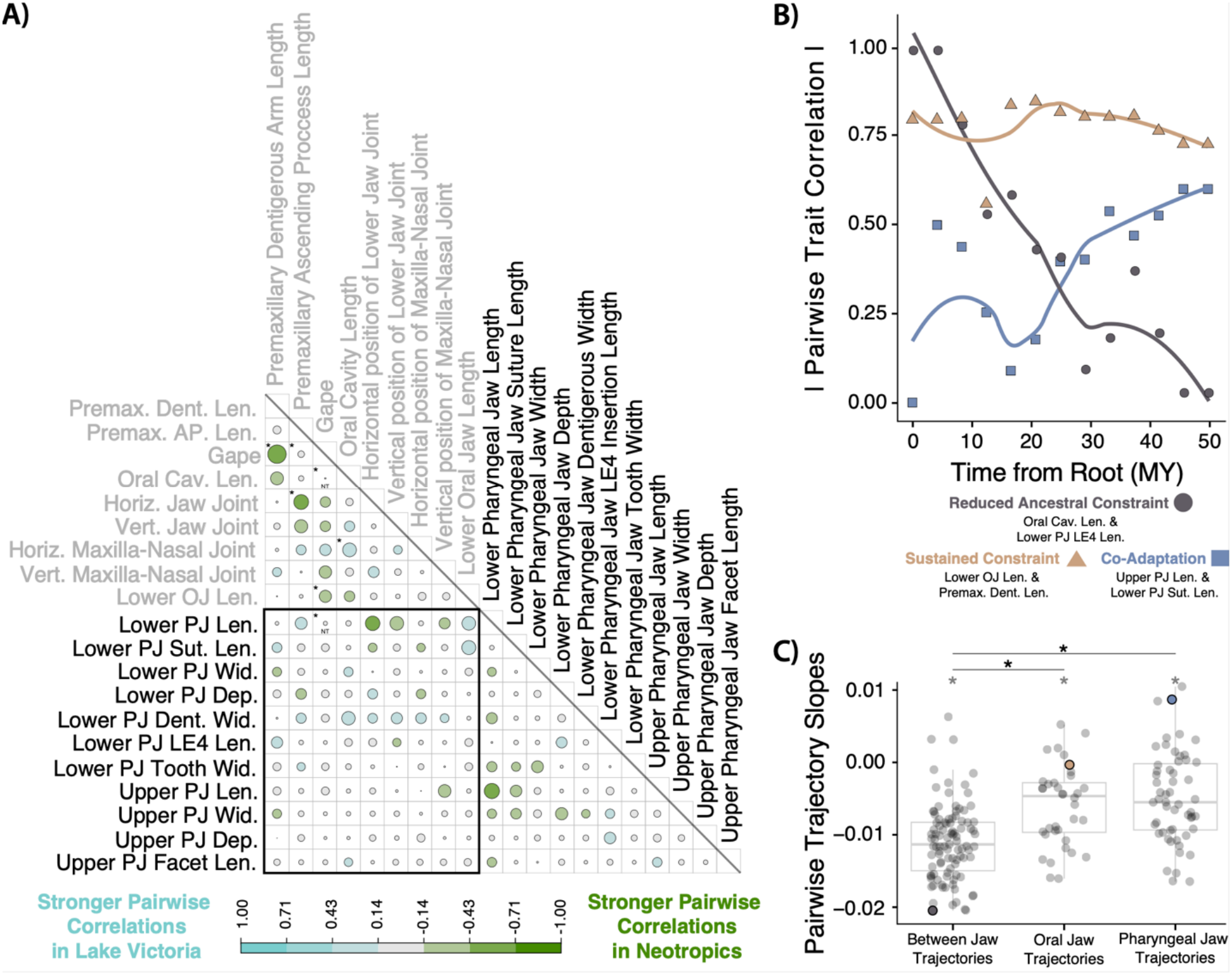
**(A)** Differences in tip-based estimates of pairwise trait correlations in Lake Victoria and Neotropical cichlid radiations. Circle size and color represent the difference in absolute value correlation strength and the radiation with the stronger correlation, respectively. Asterisks indicate a significant difference between the two pairwise correlations (p ≤ 0.05) given a Bonferroni p-value correction. The black box outlines pairwise correlations between oral (gray text) and pharyngeal (black text) jaw traits. **(B)** Pairwise trait correlations exemplifying alternative trajectories in absolute value correlation strength through the course of adaptive radiation as seen in Neotropical cichlids. **(C)** Distributions of trajectory slopes from linear regressions of pairwise traits correlations through time as seen in Neotropical cichlids. Highlighted points indicate the slopes of trajectories depicted in panel B. Asterisks indicate a significant difference between each unit’s mean slope and zero (gray; p ≤ 0.05) and between unit means (black; p ≤ 0.05).

Despite differences in the magnitude of phenotypic disparity, guild-specific evolutionary trajectories are quite similar between Neotropical and Lake Victoria cichlids (Fig. 2C). This is especially true regarding piscivores, omnivores, and algivores whose diversification in the two radiations follows parallel evolutionary trajectories from distinct ancestral phenotypes. In contrast, a few groups (e.g., molluscivores and non-sifting detritivores) appear to converge in morphospace. We note that these patterns can be obscured as pharyngeal jaws have diversified far less in LV and trajectories can differ when examining oral and pharyngeal jaws separately. For example, though invertivore pharyngeal jaws do not show different evolutionary paths, the radiations seemingly diverge in oral jaw evolution. Altogether, these results illustrate that NT and LV cichlids largely diversify in parallel, despite differences in the ancestral phenotype and the extent of divergence from this phenotype.

### Tip-based evolutionary covariance

Regardless of radiation or trophic guild, evolutionary integration *between* the oral and pharyngeal jaws is typically moderate to high among extant species groups (Fig. 3), suggesting that the two jaw systems exhibit considerable evolutionary coupling. Between-jaw integration strength is significant in the Neotropical and Lake Victoria radiations, however there is no significant difference between the radiations despite a markedly higher estimate in NT. Though integration strength varies between trophic guilds, the only significant differences are in regard to piscivores, where NT species have stronger integration than those in LV; and NT piscivores have significantly stronger integration than NT sifting detritivores (Extended Data Fig. 5). We note that similarities in multivariate covariance strength are not indicative of identical covariance structure as there is substantial variation in the strength of pairwise trait correlations when comparing radiations (Fig. 4A; Extended Data Fig. 6; Supplementary Fig. 1) and trophic guilds within each radiation (Extended Data Figs. 7 & 8). Altogether, these findings suggest that the oral and pharyngeal jaws coevolve strongly, though the degree to which this occurs varies between trophic guilds.

Evolutionary integration *within* each of the oral and pharyngeal jaw systems is typically low to moderate among extant species groups, unlike between-jaw integration (Fig. 3). This suggests that structures within each functional unit evolve with a relatively high degree of independence, despite strong integration between the two jaw systems. We find that Neotropical and Lake Victoria cichlids do not differ in oral jaw integration strength, but LV cichlids show significantly stronger pharyngeal jaw integration. The prevalence of molluscivores in the LV dataset may be influencing this pattern, as they show significantly stronger pharyngeal jaw integration than four other LV guilds (Extended Data Fig. 5). Further, when the radiation-wide contrast is restricted to guilds with similar representation in both radiations (i.e., excluding molluscivores, planktivores, and sifting detritivores), pharyngeal jaw integration decreases to ∼0.18 in LV while increasing slightly to ∼0.18 in NT, resulting in no significant difference between the radiations (pairwise Z = 0.003, p = 1.00). Despite few statistically significant differences in multivariate within-jaw integration strength (Extended Data Fig. 5), each radiation and guilds within each radiation present a unique mosaic of pairwise trait correlations (Fig. 4A; Extended Data Figs. 6, 7, & 8), suggesting that evolutionary history, guild-specific functional demands, and their interaction affect covariance structure within each jaw system, especially regarding the pharyngeal jaws.

### Evolutionary integration through time

We propose an approach to infer changes in phenotypic covariance strength and structure throughout a radiation’s evolutionary history (see Materials & Methods). Following ancestral character estimation of trait values at internal nodes and trimming each radiation-specific phylogeny to specified time intervals, trait values from either the ancestral or descendant node are assigned to terminal branches within each interval based on temporal proximity in the complete phylogeny. We then compute bi- and multivariate estimates of evolutionary covariance across reconstructed tips in each interval and compare empirical results to those generated from ∼1000 datasets simulated under correlated Brownian Motion. Evaluating the trajectory of evolutionary integration through time in light of trophic and lineage diversification patterns, we gain insight on how phenotypic trait covariance evolves with shifting genetic, developmental, and functional constraints^2,48^; and, ultimately, contextualize covariance patterns seen among extant species. If contemporary estimates of evolutionary integration primarily reflect divergence from the ancestral condition where covariance structure has been successively reduced or reorganized as constraining processes have successively relaxed (i.e., evolutionary contingency), we predict integration to decrease from a radiation’s onset to the present. In contrast, if contemporary estimates primarily reflect a derived state where co-selection has induced functional and genetic coupling, we would expect evolutionary integration to strengthen from a radiation’s onset to the present. Lastly, if contemporary estimates reflect conservation of genetic and/or developmental covariance structure^11,67^ or functional constraints reinforced by stabilizing selection^68^, evolutionary integration would likely remain stable over the course of adaptive radiation. We note that these predictions are specific to functional traits that diversify through adaptive radiation.

Focusing on the Neotropical radiation, we first confirm that shifts in covariance structure through evolutionary time can be reconstructed by examining pairwise trait correlations within each individual jaw system and between the two jaw systems (Fig. 4B). Though most pairwise trait correlations have weakened over time, several have strengthened or remained relatively constant (Fig. 4C; Extended Data Fig. 9A; a pattern also found among Lake Victoria cichlids [Extended Data Fig. 9]). Regarding multivariate covariance patterns, NT cichlids display a gradual dampening of between-jaw integration from the radiation’s onset to the present, where most values fall within the Brownian null expectation (Fig. 5A). Estimates drop below the null expectation during ∼32-40 and ∼44-48 million years from the root (Myr), suggesting significantly weakened between-jaw integration in these phases of NT evolution. Examining a representative stochastic character map of trophic diversification, the deviations from the null coincide with the colonization of Mesoamerica by Heroine cichlids and the associated adaptive radiation there, whereas the subsequent increases may reflect the phenotypic diversification of guilds that have elevated between-jaw integration, including piscivores and non-sifting detritivores (Fig. 5C; Extended Data Fig. 5). In contrast to the gradual, negative trend in between-jaw integration, within-jaw integration in both the oral and pharyngeal jaw systems decreases immediately after the onset of NT diversification and then remains relatively constant through time, where all values stay within the null expected range (Fig. 5D). Thus, within-jaw integration does not strengthen or weaken significantly during trophic diversification among NT cichlids.

**Fig. 5:**
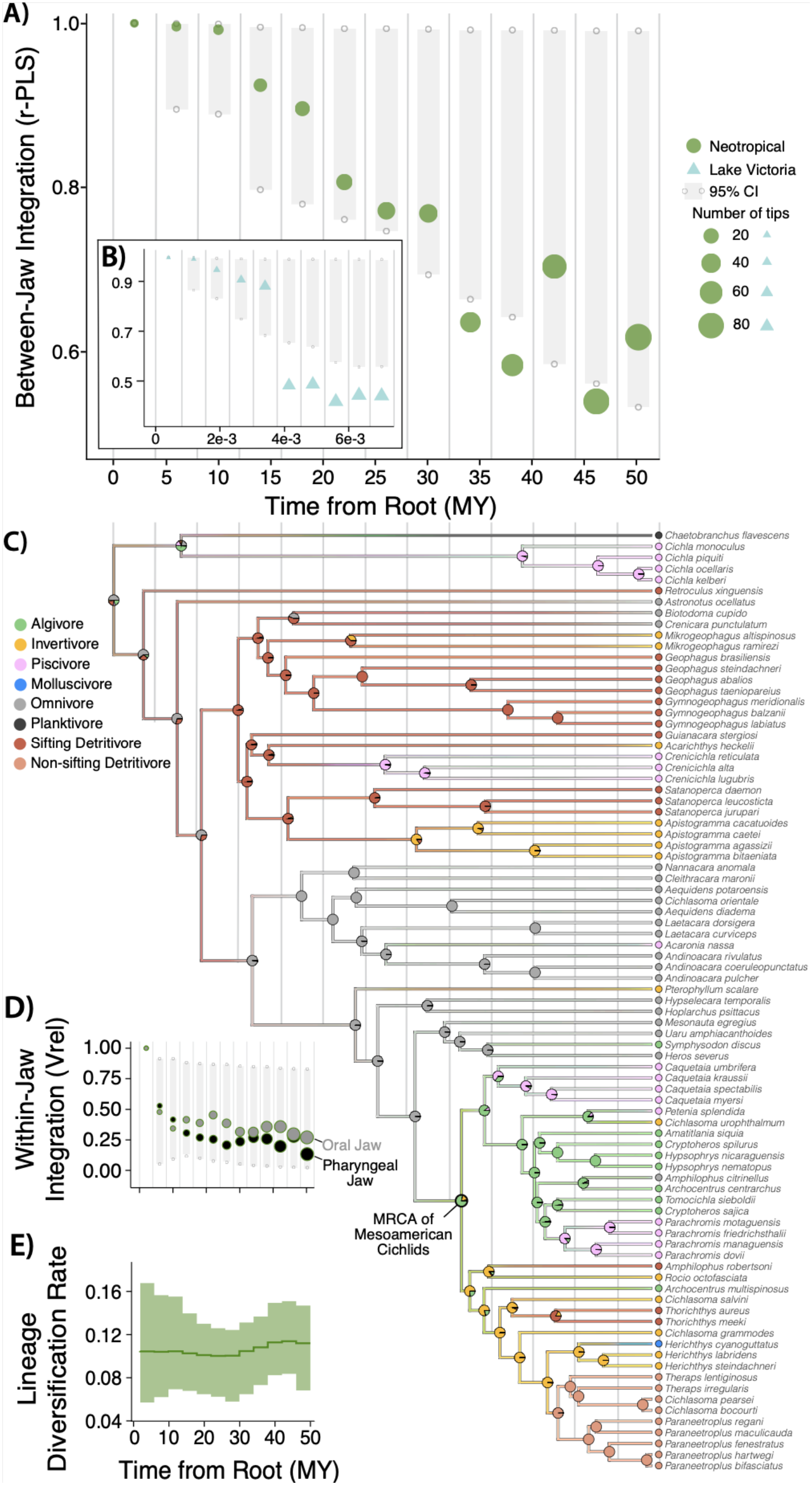
Integration through time analyses in Neotropical **(A, D)** and Lake Victoria **(B)** cichlid radiations. **(C)** Ancestral state estimation of trophic ecology in Neotropical cichlids depicted with a representative stochastic character map. **(E)** Net lineage diversification rates among Neotropical cichlids as estimated with an episodic birth-death model.

Unlike the gradual decline in between-jaw integration in Neotropical cichlids, the Lake Victoria radiation shows a rapid and considerable decrease in between-jaw integration between ∼3.0-4.5 thousand years after the onset of diversification (Kyr) and then remains relatively constant until the present (Fig. 5B; Extended Data Fig. 10A). As LV integration decreases, it not only drops below the radiation’s Brownian null expectation, but also below the integration strength of the extant NT radiation following its ∼50 million years of evolution. This shift does not appear to be closely tied with the emergence of a specific trophic guild, but rather simultaneous trophic diversification across the LV radiation (Extended Data Fig. 10B). Regarding within-jaw integration patterns, oral jaw integration remains relatively constant through time, while pharyngeal jaw integration increases between ∼3.75-5.25 Kyr before decreasing again (Extended Data Fig. 10C). This pattern likely reflects diversification within molluscivores and non-sifting detritivores as both guilds show elevated pharyngeal jaw integration in LV (Extended Data Figs. 5 & 10B). Despite fluctuations in pharyngeal jaw integration strength, estimates in both jaw systems fall within the null expected ranges.

Estimating lineage diversification rate (LDR) using an episodic birth-death model, we find that net LDR is stable before increasing slightly from ∼32-48 Myr in the Neotropics (Fig. 5E), while it is high and stable at the onset of Lake Victoria’s radiation before halving around 4 Kyr and then gradually decreasing until the present (Extended Data Fig. 10D). Though these trajectories of lineage diversification differ, both radiations show an association between a change in LDR, trophic diversification, and between-jaw integration that deviates from the Brownian null expectation. This suggests that adaptive radiation is associated with evolutionary decoupling of the two jaw systems. However, there is little evidence that changes in integration strength are exclusively associated with increasing lineage diversification rates, as the two radiations show different LDR trajectories as between-jaw integration falls below the Brownian null expectation.

## Discussion

Observing the evolution of trait covariance over the course of adaptive radiation is critical to understanding contemporary patterns of evolutionary integration and phenotypic diversity. Specifically, determining whether integration increases, decreases, or remains stable through a clade’s evolutionary history can clarify whether integration reflects a derived condition indicative of ecological adaptation; remnants of ancestral constraint that has relaxed over time; or a conserved state due to sustained constraint. To date, the evolution of trait covariance throughout the entirety of a radiation’s history has not been examined. Studies using fossil specimens representing many species of Phanerozoic crinoids^18^ and two Late Pleistocene carnivorans^19^ suggest that the structure and magnitude of phenotypic integration do indeed evolve over geological timescales. As major temporal and geographical gaps remain in the actinopterygian fossil record combined with a paucity of fully articulated fossilized fishes^69–71^, we put forth a method to infer the evolution of trait covariance using ancestral character estimation and simulated trait evolution along a time-calibrated phylogenetic tree. By contrasting patterns of phenotypic diversity and evolutionary integration through time (ITT) between rapidly and gradually diversifying cichlid radiations, we aimed to shed light on the role of integration in the process of adaptive radiation. We find evidence that Neotropical and Lake Victoria cichlids have evolved similar ecomorphological phenotypes where integration is weak to moderate within the oral and pharyngeal jaws, but moderate to strong between the two jaw systems among extant species in both radiations. While within-jaw integration appears to have been relatively constant at low values through much of each radiation’s history, between-jaw integration appears to have been much stronger closer to the onset of each radiation and primarily decayed through time, though this decay occurred at dramatically different rates. Temporal fluctuations in between- and within-jaw integration strength can reflect trophic diversification, though these shifts do not alter the predominant trajectory of integration through time. Altogether, these results suggest that evolutionary integration reflects both ancestral constraints that must be overcome for novel phenotypes to arise, and a combination of functional and developmental constraints that limit the complete evolutionary independence of jaw structures.

### Ancestral constraint and ecological adaptation influence trait covariance

Assessing integration through time in Neotropical and Lake Victoria cichlid radiations, we find evidence that present-day patterns of variance-covariance reflect an evolutionary mosaic^72^ shaped by both contingency – the notion that evolutionary outcomes are dependent on the ancestral starting point, developmental biases, and stochastic processes through time – and determinism – a tendency to traverse similar adaptive landscapes due to shared ecological opportunities and selection regimes^73^. First, the between-jaw ITT suggests that integration between oral and pharyngeal jaws primarily reflects declining ancestral constraint, as between-jaw integration decreases significantly during diversification in both radiations (Fig. 5A-B; Extended Data Fig. 10A). Supporting the idea that modularity promotes diversification^67,74–76^, we find that divergence from nearly complete coupling of the two jaw systems coincides with the evolution of novel ecomorphs (Fig. 5C; Extended Data Fig. 10B) along varying evolutionary trajectories (Fig. 2C). The resulting ecomorphological specialists are characterized by unique between-jaw covariance structure, where guild-specific patterns reflect functionally-relevant coevolutionary relationships that are concealed in radiation-wide analyses (Fig. 3; Extended Data Figs. 5, 7, & 8). Deviations from the negative trajectory of between-jaw integration in the course of an adaptive radiation can reflect the emergence of new guilds or extreme phenotypes where the strength of integration differs notably from the pre-existing, radiation-wide level of integration. For example, increased integration during ∼40-44 MYr in the NT cichlid radiation coincides with the emergence of all non-sifting detritivores and several specialized piscivores (Fig. 5A-B), both of which have high between-jaw integration among extant species (Fig. 3; Extended Data Fig. 5). These guild-specific patterns suggest that between-jaw integration strength does, at least in part, reflect adaptation. However, trophic diversification (i.e., evolutionary determinism) does not appear to influence the long-term trajectory of radiation-wide between-jaw integration to the same degree as ancestral constraint (i.e., evolutionary contingency).

Though integration within the oral and pharyngeal jaw systems decreases almost immediately after the onset of Neotropical and Lake Victoria cichlid diversification (i.e., in association with the first speciation events), estimates then remain relatively constant throughout the remainder of each radiation’s evolutionary history (Fig. 5D; Extended Data Fig. 10C). The consistency of these estimates at low to moderate values suggests that reduced trait covariance supports diversification within each jaw system, but that some functional and/or developmental constraints underlying trait relationships cannot be overcome with time. Here again, within-jaw integration may partly reflect adaptation as estimates, especially those within the pharyngeal jaws, vary between trophic guilds (Fig. 3; Extended Data Fig. 5). The role of evolutionary determinism is also supported by Lake Victoria’s pharyngeal jaw ITT as estimates are increased from ∼3-5.3 Kyr during diversification within molluscivores and non-sifting detritivores, both of which have high pharyngeal jaw integration. Despite some influence of guild-specific covariance structure, the long-term trajectory of radiation-wide within-jaw integration seems to be relatively stable where structures within each jaw system evolve with a high degree of independence that is acquired almost immediately after onset of adaptive radiation.

An interesting point emerges regarding the relationship between integration and phenotypic diversification when comparing integration patterns at different structural scales. Whether assessing radiation- or guild-specific patterns, the strength of within-jaw integration rarely exceeds that of between-jaw integration (Fig. 3). This is likely because evolutionary decoupling of the oral and pharyngeal jaws is strongly limited by shared functional demands^41,42,77^ and overlapping developmental pathways^6,78^ characteristic to pharyngognathous fishes (i.e., cichlids, labrids, and a few other groups). The stability of between-jaw integration in Lake Victoria from ∼4 Kyr until the present following its rapid decay, and at a level above within-jaw integration, provides further evidence of such constraint. We cannot be sure whether between-jaw integration would continue decreasing as diversification progresses in either radiation, but it seems that trait covariance within and between jaw systems can only be resolved to a certain extent. This raises questions about the ability to correlate differences in integration strength with differences in the magnitude and/or rate of phenotypic evolution as many have aimed to do. Several studies suggest that strong, system-wide integration restricts diversification due to difficulty exploring novel trait space without compromising a system’s functional integrity^77,79–82^. In some cases, this restriction is overcome via evolutionary decoupling of associated structures and the development of modular systems that allow semi-autonomous evolution of structural subunits^76,82–88^. In contrast, evolutionary integration has also been shown to facilitate the emergence of extreme and even novel phenotypes due to adaptive co-evolution of an entire system along evolutionary lines of least resistance^9,52,89–94^. Following these and other studies that provide mixed support for the impact of strong trait covariance, we find no clear relationship between disparity and integration strength. For example, although piscivores and invertivores have comparable oral jaw integration strength in both radiations, piscivores have significantly greater oral jaw disparity. Similarly, LV piscivores and molluscivores show comparable pharyngeal jaw disparity despite molluscivores having significantly stronger pharyngeal jaw integration (Fig. 3; Extended Data Figs. 2 & 5). Instead of directly influencing the extent or rate of diversification, it is possible that evolutionary integration between and within major functional units synergistically facilitates bounded phenotypic diversification. In this scenario, we hypothesize that the direction of divergence from the ancestral phenotype would be dictated by the adaptive landscape^48,53,90^. Multivariate covariance structure would then mediate evolution along (between-unit integration) and orthogonal to (within-unit integration) this major axis of variation^88,90,91,93^, where the evolution of specific trait combinations would arise from pairwise covariance structure^18,19,34^. We emphasize that the interplay between phenotypic diversity and evolutionary integration can only be understood by studying mosaic patterns of evolutionary covariance in extant species groups in light of the through-time dynamics yielding such patterns.

### Evolutionary history may mediate trait covariance

Despite being three orders of magnitude younger than the Neotropical radiation, present-day Lake Victoria cichlids show greater decoupling of oral and pharyngeal jaw evolution (Fig. 3) resulting from an almost instantaneous decay of integration strength between ∼2.25-4.5 thousand years after the onset of diversification (Fig. 5B; Extended Data Fig. 10A). This rapid loss of ancestral, between-jaw integration may be attributable to the radiation’s hybrid swarm origin and fusion-fission dynamics^66,95^. Across African cichlid radiations, there is ample evidence linking hybrid-ancestry to a lineage’s increased potential to adaptively radiate (Victoria^95^; Tanganyika^96^; Mweru^97^; Malawi^98^). In each case, interspecific mating permits the rapid generation of unusual haplotypic variation and novel allele combinations that can give rise to extreme phenotypes (i.e., transgressive segregation) or entirely novel trait combinations^99–101^. Experimental evidence from African cichlids supports this inference^102–104^. As genetic and phenotypic variance increases, ancestral constraints are broken and populations can gain access to new ecological resources and adaptive zones^46^. Because patterns of phenotypic and evolutionary integration manifest from variational structure at multiple biological levels^105^, it is possible that the rapid decrease in between-jaw integration in the course of the Lake Victoria radiation, reflects, at least in part, a rapid reduction and/or restructuring of genetic linkage following repeated hybridization events at the radiation’s onset^66^ and the resulting modular genetic architectures underlying these traits^7^.

### Parallelism in trophic divergence

Though Neotropical and Lake Victoria cichlid radiations differ in some of their variance-covariance patterns, there are many commonalities in the evolutionary outcomes. Neotropical cichlids do show significantly more phenotypic disparity (Fig. 3; Extended Data Fig. 1), supporting findings of a positive relationship between disparity and clade age in cichlids^106–108^. However, the radiations show no distinction in their mean shapes (Extended Data Fig. 1) and the 2.5-fold difference in overall disparity is modest given their 3,700-fold age difference. In this context, our reconstruction of guild evolution through time suggests that ecomorphological disparity accumulated gradually throughout NT cichlid diversification (Fig. 5C & E), but rapidly in the LV radiation before phenotypic diversification slowed (Extended Data Fig. 10B & D).

Despite differences in the rate of phenotypic diversification, guild-specific divergence from each radiation’s ancestral phenotype often follows parallel paths through morphospace and rarely shows convergence (Fig. 2C). This, along with statistically similar covariance structure when comparing common guilds in the Neotropical and Lake Victoria radiations (Fig. 3; Extended Data Fig. 6), suggests similar guild-specific responses to functional demands (i.e., evolutionary determinism), but that their evolutionary trajectories are dependent on the ancestral, radiation-specific starting point and constraints (i.e., evolutionary contingency). Thus, the overlap in radiation-wide ecomorphological diversity likely reflects the evolution of similar combinations of ecomorphological characters within common trophic guilds. A key example is seen in piscivores which have the most phenotypic disparity in both radiations (Extended Data Fig. 2) and similar evolutionary trajectories (Fig. 2C), especially regarding oral jaw and craniofacial morphology. From classic suction feeding species (e.g., *Parachromis dovii*, NT; *Harpagochromis vonlinnei,* LV)^108,109^, to species with extremely elongate phenotypes that primarily feed via ram-biting (e.g., *Crenicichla alta*, NT)^57^, to paedophages that grasp and shake eggs and fry free from the oral cavity of mouth-brooding heterospecifics (e.g., *Lipochromis cryptodon*, LV)^110,111^, to species with extreme upper oral jaw mobility that almost exclusively consume evasive prey via ambush suction-feeding (e.g., *Petenia splendida*, NT; *Pyxichromis orthostoma*, LV)^108,109,112^ – piscivorous cichlids in NT and LV show incredible breadth in feeding morphologies and behaviors along similar axes of diversity. Regarding molluscivores, which seemingly show convergence in pharyngeal jaw morphology, it is important to note that Lake Victoria comprises oral shellers (e.g., *Ptyochromis*, primarily above the LV centroid) and pharyngeal crushers (e.g., *Labrochromis,* below the LV centroid; Fig. 2C) where the latter are functionally similar to the singular NT molluscivore included here. Thus, we do find signals of parallel evolution in this guild, but the presence of two, independently evolved ecomorphs in LV obscures this pattern, illustrating additional nuance that is not accounted for when using broad guild categories as we do here. Altogether, these findings provide further evidence that the two radiations have evolved along parallel axes of ecomorphological diversity, where phylogenetic history, some differences in evolutionary processes, and chance have resulted in non-convergent variance-covariance patterns^58,106,113–115^.

## Conclusion

Evolutionary integration is thought to play a critical role in the diversification of complex functional systems, but studies have predominantly examined patterns across extant species without explicitly estimating trajectories of changes from the ancestral condition. Reconstructing and the evolution of integration through time in two major cichlid radiations that diversify on macro- and microevolutionary timescales, we emphasize that integration results from the interaction of constraint and adaptation throughout evolutionary history. Our novel integration through time analysis provides insight on which processes lead to present-day trait variance-covariance patterns and how they compare between radiations. Thus, we propose that temporal analyses of variance-covariance are imperative to infer the causes of trait integration and its interplay with ecomorphological diversification.

## Materials & Methods

### Study specimens & phenotypic data

We examined 85 Neotropical (NT) and 84 Lake Victoria (LV) cichlid species (Family Cichlidae) with an average of 5 and 2 specimens per species, respectively. For Neotropical species, we used previously published morphological^43,116^ and ecological^117^ datasets from 388 adult, cleared and stained specimens (Supplementary Table 1). Lake Victoria specimens were obtained over several decades of research in the southern part of Lake Victoria (Tanzania) using trawling, gill netting, and angling^7,66,111,118^. All specimens were fixed in formalin and stored in 70% ethanol prior to µCT scanning, which took place at imaging facilities at the University of Bern, University of Fribourg, and Rice University. At the University of Bern, individual specimens were scanned on a Bruker SkyScan 2214 (Bruker microCT, Kontich, Belgium). Using ethanol-soaked blocks of foam, individual fish were stabilized in a custom-made, 3D sample holder^119^ and wrapped in parafilm to prevent drying. Following the procedures of a previous study^120^, the SkyScan machine was set to optimal geometrical magnification and x-ray source settings based on the individual’s size, (all .log files available on Github^121^). At the University of Fribourg, individual specimens were stabilized using sponges in PET bottles. Bottles were filled with ethanol and closed using parafilm to prevent specimens from drying. Scans were completed using a Bruker SkyScan 2211 with settings based on the size of the individual. Finally, specimens scanned at Rice University were wrapped in cheesecloth and stabilized in size appropriate Falcon or 3D printed tubes using packing peanuts. Tubes were heat sealed prior to scanning with a Bruker SkyScan 1273. Raw tomographic data from all scans were reconstructed into 3D image stacks with NRecon (Bruker microCT, Kontich, Belgium). Resulting isometric voxel sizes varied between ∼4-35μm, ∼8-45μm, ∼7-30μm for the Bern, Fribourg, and Rice datasets, respectively. In total, we collected morphological measurements from 146 adult Lake Victoria specimens (Supplementary Table 1).

Our sampling of Neotropical and Lake Victoria genera (50% and 95% sampling of genera, respectively), captures the full range of ecomorphological diversity within these radiations^61,110,122,123^. For LV samples, we used Avizo (version 2023.2; Thermo Fisher Scientific, Massachusetts, USA), to orient specimens, segment select structures, and collect linear measurements to characterize the size, shape, and functionality of the oral jaw, pharyngeal jaw, and craniofacial structures (Fig. 1; Supplementary Materials). We visually assessed the overlap of individual measurements from scanned (LV), and cleared and stained specimens (NT) in morphospace to ensure that measurements were comparable despite originating from different data types. Further, analyses of variance confirm that there are no significant differences in the mean values of NT and LV univariate traits (Extended Data Fig. 1). From the raw measurements, nine oral jaw and craniofacial traits were computed and assessed including premaxillary dentigerous arm length, premaxillary ascending process length, gape, oral cavity length, the horizontal and vertical positions of the lower jaw and the maxilla-nasal joints, and lower oral jaw length. Eleven pharyngeal jaw traits were also assessed including lower pharyngeal jaw length, suture length, posterior process width, posterior keel depth, tooth width (averaged across the three largest teeth), and fourth levator externus (LE4) insertion length (i.e., the attachment point of the muscular sling); as well as upper pharyngeal jaw length, suture width, anterior depth, and the facet length. Additionally, we analyzed three traits to capture the oral jaw kinematic diversity among study species, including opening and closing mechanical advantage as well as kinesis – a trait describing the total amount of shape change in the oral four-bar linkage system given a fixed rotation of the lower oral jaw^124^. Because these traits are incommensurate with linear traits^125^, they were analyzed separately. Detailed descriptions of the measurements, guides to measuring specimens in Avizo, and results from the analyses of oral jaw kinematic traits are available in the Supplementary Materials.

Linear measurements for each specimen were converted to shape ratios by dividing each trait value by the geometric mean of major dimensions of head size (i.e., head length, head width, and head depth), thus capturing allometry-based shape variation^126–128^. Shape ratios were then averaged across specimens and log-transformed to achieve normal distributions, resulting in species means that were used for all analyses (Supplementary Table 2). For select analyses, log shape ratios were converted to standard normal deviates (i.e., z-scores) using the *scale* function^129^ to ensure commensurate scales across all measurements^125,130^.

### Trophic ecology data

Adapting previous classifications of Neotropical cichlids^117^, species were divided into eight trophic guilds based on stomach content analyses^131^, field observations of feeding behavior, and assignments in existing literature^37,111,116–118,122,131–149^ (Supplementary Table 2). Omnivores (NT = 19; LV = 9) consume a mixture of plant and animal materials, but typically are not species that consume fishes, and rarely molluscs or other attached prey items. Invertivores (NT = 14; LV = 20) primarily consume soft-bodied invertebrates and crustaceans. Piscivores (NT = 17; LV = 11) predate upon other fishes as well as fish larvae and eggs from mouthbrooding cichlid females. Algivores (NT = 9; LV = 9) consume plant materials scraped or picked from the substrate, but exclude phytoplanktivores. Molluscivores (NT = 1; LV = 12) consume significant amounts of snails, clams, and sometimes other hard-shelled organisms; they include species that use oral shelling and pharyngeal crushing strategies. Planktivores (NT = 1; LV = 17) predominantly consume zooplankton from the water column and, in some cases, filter these organisms using densely packed gill rakers. Finally, detritivores – consumers of decaying plant materials as well as living and dead, sinking diatoms – are separated into two guilds. Non-sifting detritivores (NT = 9; LV = 6) pick and suck these materials from the substrate and the water column just above the substrate, whereas sifting detritivores (NT = 15; LV = 0) plunge their rostrum into the substrate to intake detritus and expel inedible items from the mouth or sift them through their gill arches. We acknowledge that these guilds are not innately discrete categories especially for certain groups (e.g., omnivores) where a mixture of materials is consumed and can vary drastically based on season and habitat^150,151^. This is especially relevant considering our species sampling from tropical riverine ecosystems where prey abundance and predator-prey interactions vary temporally with precipitation patterns^152^. However, we argue that this method of discretizing trophic ecology allows us to investigate relationships between ecology, morphology, and integration. We note that we combined several trophic guilds classically distinguished in African Great Lake cichlids^59,122^ into fewer categories to permit statistically powerful phylogenetic comparison and comparison with the Neotropical radiation.

### Phylogenetic comparative framework

A series of phylogenetic comparative analyses was executed to assess and contrast patterns of phenotypic trait variance and covariance within different subsets of the data. We estimated metrics of phenotypic diversity including disparity, mean shape, phenotypic uniqueness, and strength of trait covariance. For each metric, we examined multivariate patterns across all 20 traits and within the oral (9 traits) and pharyngeal (11 traits) jaw units separately. Uni- or bivariate (e.g., pairwise) patterns were also assessed where noted. To understand the impact of trophic ecology on these patterns, we computed and compared diversity metrics between trophic guilds within each radiation (e.g., LV omnivores versus LV piscivores). To investigate commonalities and differences between an old, gradually evolved cichlid radiation and a very recent rapid radiation, we computed and compared diversity metrics between all species in NT and LV radiations and as well as the subset of species within the five trophic guilds that are present in both radiations (e.g., NT omnivores versus LV omnivores), including omnivores, invertivores, algivores, piscivores, and non-sifting detritivores. Analyses were primarily completed in R v. 4.5.1^153^ and plots were primarily produced in GGPLOT2 v. 3.5.2^154^.

Two time-calibrated molecular phylogenies were used to complete all comparative analyses in a phylogenetic context. Following the previously published analysis of this Neotropical cichlid dataset^43^, we used a molecular phylogeny of ray-finned fishes^65^. For species absent from the phylogeny, the topological position of the most closely related congeneric was used as a proxy. Four substitutions were made, including the topological positions of *Apistogramma hoignei* for *Apistogramma cacatuoides*, *Cichlasoma dimerus* for *Cichlasoma orientale*, *Pterophyllum leopoldi* for *Pterophyllum scalare*, and *Amatitlania nigrofasciata* for *Amatitlania siquia*. We used a recently published molecular phylogeny of the Lake Victoria cichlid radiation^66^ that did not require any topological substitutions and ensured strong genomic resolution of this incredibly young clade. For analyses requiring a tree with all study species, we generated a comprehensive phylogeny following procedures in previous study of tetrapods^155^. Here, we used several functions in GEIGER v. 2.0.11^156,157^ and APE v. 5.8-1^158^ to graft each radiation’s phylogeny onto a clade-based backbone tree that was time-calibrated using clade and outgroup divergence estimates from timetree.org^159^. When computing metrics for an individual trophic guild within a radiation (e.g., LV omnivores), the radiation-specific tree was trimmed to the appropriate species.

### Tip-based phenotypic variance

Phenotypic variance was visualized using a phylogenetic principal component analysis (pPCA) on the correlation matrix of log shape ratios using the *phyl.pca* function^160^ in PHYTOOLS v. 2.5-2^161^. *Morphol.disparity*^162–164^ in GEOMORPH v. 4.0.10^165–168^ was used to quantify and compare the magnitude of phenotypic variation. Here, we used log shape ratios to estimate interspecific disparity for multivariate trait subsets and for each individual trait. Phylogenetic multivariate analyses of variance (phylogenetic MANOVAs) were used to determine whether there are significant differences in mean shape. Using the *procD.pgls* function^169–173^ in GEOMORPH and the full-dimensional dataset, these analyses were performed on trait z-scores over 10,000 iterations under a Brownian Motion (BM) model. This same method was used to perform univariate phylogenetic ANOVAs on each phenotypic trait. In addition to estimating differences in mean shape, we determined the proportion of phenotypic space occupied by each trophic guild within a radiation that is not shared with any other guild within the same radiation (i.e., phenotypic uniqueness) using hypervolumes. As hypervolume analyses are most reliable when using orthogonal variables^174,175^, we assessed pPC scores from the first four axes of radiation-specific pPCAs within the *hypervolume_guassian* function in HYPERVOLUME v. 3.1.6^176^. These axes account for a cumulative 72.6% and 76.1% of variance in the Neotropical and Lake Victoria radiation, respectively. We generated radiation-specific hypervolume pairs consisting of a hypervolume for an individual trophic guild and another for the subset of species excluding the guild in question. Comparing paired hypervolumes, we estimated the fraction of unique shape space occupied by each guild based on the *hv_set* and *hv_stats* functions in HYPERVOLUME. Phenotypic uniqueness was not compared between radiations to avoid conflating biological differences and those due to comparing measurements from cleared and stained specimens (NT specimens) versus µCT scans (LV specimens).

### Tip-based evolutionary covariance

To understand fine-scale differences in trait covariance, we assessed pairwise relationships between all 20 phenotypic traits for each radiation and each trophic guild within each radiation. Here, we produced evolutionary correlation matrices by calculating pairwise correlations between phylogenetic independent contrasts (PICs) for each trait using the *pic*^177^ and *cor.test*^178,179^ functions in APE and STATS v 4.5.1^153^, respectively. Following procedures in a previous study^77^, we removed pairwise correlations that were not stronger than expected under simulated uncorrelated Brownian Motion. The difference between the absolute value of each group’s correlation matrix were visualized with the *corrplot* function^180,181^ in CORRPLOT v.0.95^182^ where correlation strengths were statistically compared using the *paired.r* function in PSYCH^183^ and p-values were adjusted with a Bonferroni correction. Finally, we computed each trait’s average pairwise correlation strength across all species in each radiation and each trophic guild within each radiation.

We examined multivariate patterns of evolutionary covariance and independence using multiple strategies. First, we quantified the strength of evolutionary integration *between* oral and pharyngeal jaw systems using the *phylo.integration* function^171–173,184,185^ in GEOMORPH. The strength of between-jaw integration was computed over 10,000 iterations on trait z-scores for each radiation and each trophic guild within each radiation. Estimates were then compared between groups with the *compare.pls* function^171,173^ in GEOMORPH. Second, the degree of evolutionary covariance *within* each jaw system was estimated using trait z-scores with the *integration.Vrel* function^186,187^ and compared using the *compare.ZVrel* function^187^ in GEOMORPH. A major consideration regarding the radiation level comparisons is that a few trophic guilds are not evenly represented in the Neotropical and Lake Victoria datasets including molluscivores and planktivores (only one species in each of these guilds in NT), as well as sifting detritivores (absent in LV). To ensure that differences in integration strength between the radiations are not exaggerated or dampened by any of these guilds, we re-estimated between- and within-jaw integration in NT and LV radiations with only species in the five trophic guilds prevalent in *both* clades. This resulted in very minor changes in Neotropical integration estimates, but increased between-jaw integration strength (between-jaw – rpls = 0.61, Z = 3.37) and decreased within-jaw integration strength in Lake Victoria (within-oral jaw – Vrel = 0.25, Z = 1.33; within-pharyngeal jaw – Vrel = 0.18, Z = 1.13). Despite changes in each LV integration estimate, the only comparison yielding a notable change is that of within-pharyngeal jaw integration where there was no longer a significant difference between the two radiations.

### Evolutionary integration through time

To understand if and how evolutionary covariance changes over the course of adaptive radiation, we propose a new method that we refer to as integration through time (ITT). Here, we used Neotropical cichlids to model changes in trait covariance throughout the evolutionary history of an old radiation. To do this, we first conducted an ancestral character estimation of all 20 phenotypic traits across the NT phylogeny using log shape ratios within the *fastAnc* function^161^ in PHYTOOLS. Using the proximity model within the *slice.tree* function^188^ in DISPRITY v. 1.9^188–191^, we trimmed the phylogeny at ∼4 million year increments from the root to the tips of the tree. This resulted in 13 time intervals where 3-64 branches within each timeframe were transformed to terminal branches and trait values at the resulting terminal nodes were assigned from the ancestral or descendant node, depending on temporal proximity. For each time interval, trait data was then normalized and used to compute bi- and multivariate measures of evolutionary covariance. Using the previously outlined approach to assess pairwise trait correlations, we determined whether trait correlations can change through evolutionary time. Here, we estimated correlation matrices across species in each time interval to establish that correlations can indeed strengthen, weaken, and remain relatively constant through adaptive radiation. Between- and within-jaw evolutionary integration was then estimated using the *phylo.integration* and *integration.Vrel* functions, respectively.

To determine whether our estimates of multivariate integration fall within or outside of each time interval’s expected range, we used the *sim.corrs* function^161,192^ in PHYTOOLS to simulate ∼1,000 trait datasets across the Neotropical phylogeny under a correlated Brownian Motion model of evolution. As simulated datasets were generated with uniform variance-covariance matrices, subsets of 111 matrices had normalized variances and equal off-diagonal elements reflecting low (i.e., 0.1-0.3), medium (i.e., 0.4-0.6), or high (i.e., 0.7-0.9) trait covariance. The aforementioned integration through time procedures were performed on each simulated dataset, thus generating a null distribution of integration estimates for each time interval. Once empirical estimates were placed within the null distribution, we evaluated the trajectory of integration through time.

The same series of analyses was applied to the Lake Victoria radiation to determine the trajectory of evolutionary integration throughout the brief evolutionary history of this young clade. Here, the phylogeny was sliced into ten ∼740 year increments, where the number of reconstructed tips in each time interval ranged from 3 to 54. Finally, we compared the integration through time patterns between the Neotropical and Lake Victoria radiations.

### Ancestral trophic ecology and lineage diversification rates

For both radiations, we examined whether shifts in evolutionary integration aligned with patterns of trophic and lineage diversification. Regarding trophic diversification, we generated a distribution of 500 stochastic character maps with the *make.simmap* function^161,193–197^ in PHYTOOLS, where trophic guild was used as the discrete character. Visually assessing trophic diversification patterns in the same time intervals as the integration through time analyses, we evaluated whether the emergence of novel trophic guilds and/or diversification within the guilds aligned with changes in the strength of evolutionary integration.

To estimate lineage diversification rates, we implemented an episodic birth-death model in RevBayes v. 1.3.2^198^. Given the same number of time intervals as the integration through time analyses (Neotropical = 13; Lake Victoria = 10) and the assumption that speciation and extinction rates only change between time intervals, this model enabled us to evaluate whether shifts in net diversification rate and integration strength are aligned. Unique global scale hyperpriors, estimated with the *setMRFGlobalScaleHyperpriorNShifts*^199^ function in the R package REVGADGETS v. 1.2.1^200^, controlled each radiation’s rate variation (NT = 0.030; LV = 0.044). The prior distribution of log-scaled speciation and extinction rates followed a Horseshoe Markov random field model^201^, ensuring autocorrelation of rates in adjacent time intervals. Each radiation was also assigned a unique sampling fraction based on the number of species included herein versus the total number of described species in the radiation (NT = 0.142; LV = 0.168). Given these priors, model parameters were estimated with a Markov Chain Monte Carlo (MCMC) which included two independent runs over 500,000 and 1,500,000 generations for NT and LV, respectively. Following the first 10% of generations (i.e., burn-in; NT = 50,000; LV = 150,000), parameters were sampled every 10 generations. We evaluated model convergence with the *checkConvergence* function in the R package CONVENIENCE v. 1.0.0^202^ and, after removing an additional 25% of the combined run generations, we visualized net diversification rates using the *processDivRates* function in REVGADGETS.

## Acknowledgements

We extend sincere thanks to the Tanzanian Fisheries Research Institute (TAFIRI) for their support in studying Lake Victoria cichlids over the last three decades, especially Mohammed Haluna and Mhoja Kayeba who played critical roles in accessing and navigating the lake as well as fish collection. We thank A. Mahulu, C. Mlay, B. Borges Calegari, C. Waldock, B. Wegscheider, L. Jardim De Queiroz, D. Josi, B. Sulser, and others from the Institute for Ecology and Evolution for their support and input during this project. Funding was provided by EAWAG and a Swiss National Science Foundation grant 163338 to O.S.

## Author Contributions

A.S.R.H. and O.S. conceptualized the study. O.S. oversaw Lake Victoria fieldwork and specimen collection, and identified all specimens. M.A.K. provided institutional support for Lake Victoria fieldwork. K.L.F., K.M.E., D.H., M.P.H., R.H., and M.L. performed and processed µCT scans. A.S.R.H. and E.D.B. chemically processed and collected morphological data from cleared stained specimens (previously published). A.S.R.H. collected morphological data from µCT scans. E.D.B. and O.S. contributed trophic ecology data. A.S.R.H., M.L., and N.P. contributed high resolution images of specimens. A.S.R.H. designed, performed, and interpreted comparative analyses; visualized results; and drafted the original manuscript with critical input from O.S., K.A.C., N.P. and P.S. A.S.R.H. led manuscript review and revision with contributions from E.D.B., K.L.F., K.A.C., K.M.E., D.H., M.P.H., M.L., N.P., P.S., and O.S.

## Data & Code Availability

µCT scan and .log files of Lake Victoria specimens have been archived in the BioImage Archive under DOI: 10.6019/S-BIAD2928 (*currently private for peer review; see line 1206 for more information)*. Any pre-existing morphological data used are provided in Supplementary Tables 1 and 2 with museum accession codes where applicable. Data and results regarding the three kinematic traits are included in Supplementary Tables 1, 2, and 4; as well as Supplementary Figures 2-5. µCT scan materials and measurement guidelines are available on Github^119,121^ and in the Supplementary Materials, respectively. Scripts for R and RevBayes as well as inputs needed to replicate analyses (i.e., morphological data, time-calibrated phylogenies) are available on Data Dryad under DOI: 10.5061/dryad.wwpzgmt32 (*currently private for peer review; see line 1202 for more information*).

## Ethics Declarations

The authors declare no competing interests. Generative AI was used solely to troubleshoot code for data analysis and visualization. Authors reviewed and edited all proposed solutions and take full responsibility for all publication contents.

## Extended Data Figures

**Extended Data Fig. 1:**
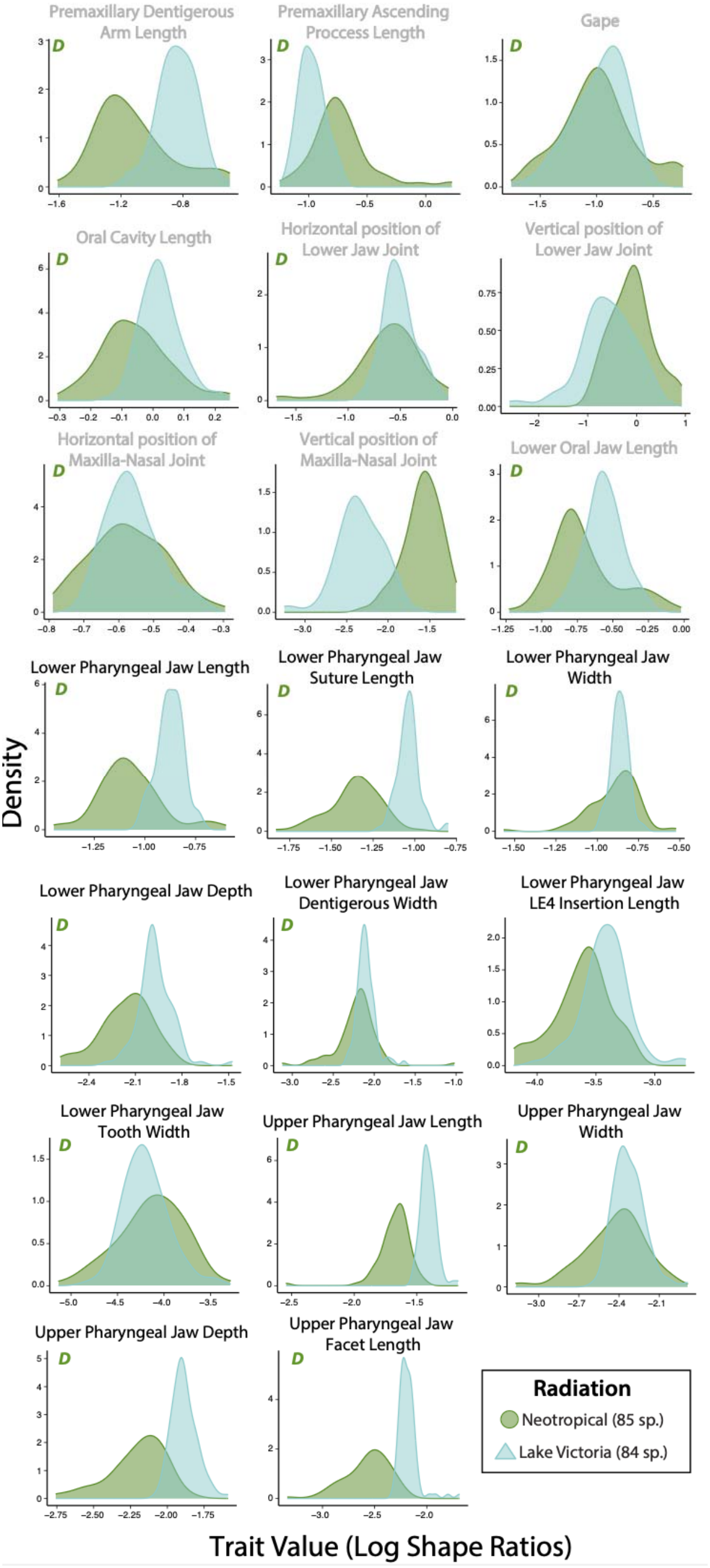
Interspecific variation in log shape ratios for oral (gray titles) and pharyngeal (black titles) jaw traits in each radiation, noting differences in disparity (D) and mean shape (MS; none). Multivariate differences in disparity are reported in Fig. 3 and Extended Data Fig. 2; there are no differences in multivariate mean shape. Raw measurements for each specimen, mean log shape ratios for each species, and detailed trait definitions are available in the Supplementary Materials.

**Extended Data Fig. 2:**
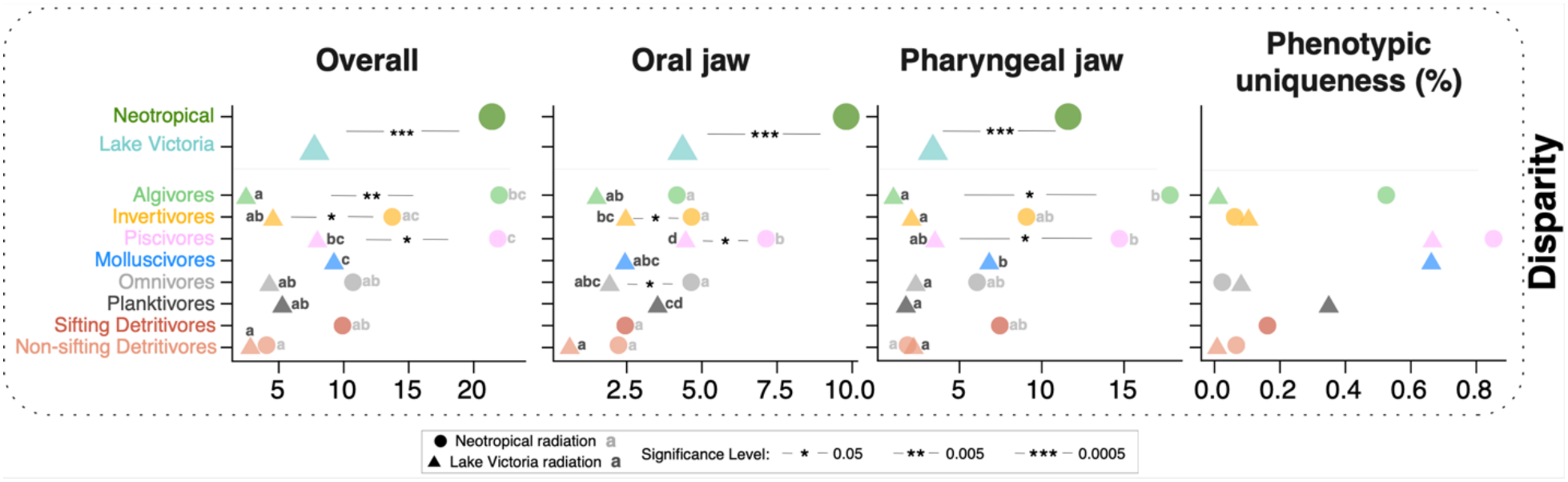
Comparisons of phenotypic variance among trophic guilds within each radiation, where a shared letter indicates statistically similar variance. Phenotypic disparity computed across full-dimensional datasets of all traits (n = 20), oral jaw and craniofacial traits (n = 9), and pharyngeal jaw traits (n = 11). Phenotypic uniqueness represents the fraction of unique phenotypic space occupied by each guild across the first 4 phylogenetic principal component axes. Asterisks between plot points indicate significant pairwise differences between the radiations.

**Extended Data Fig. 3:**
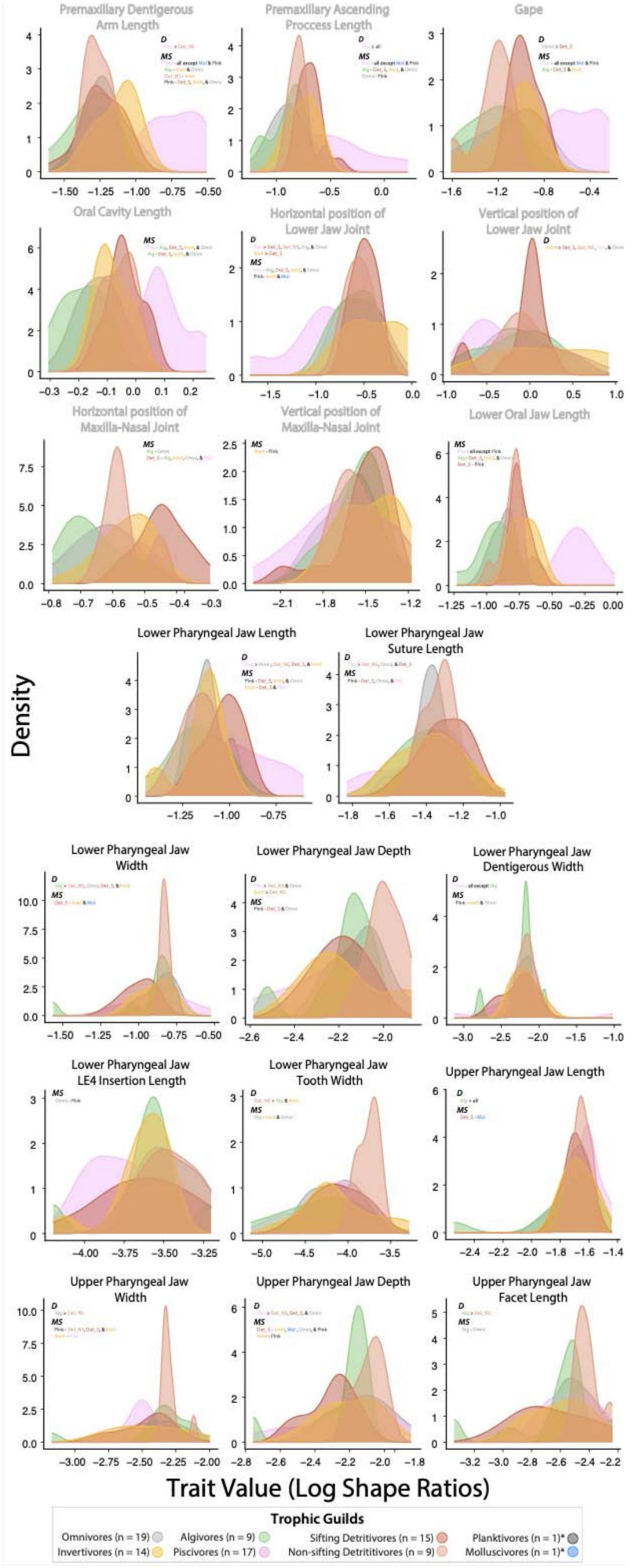
Interspecific variation in log shape ratios for oral (gray titles) and pharyngeal (black titles) jaw traits across Neotropical cichlid trophic guilds, noting differences in disparity (D) and mean shape (MS). Multivariate differences in disparity are reported in Fig. 3 and Extended Data Fig. 2. Differences in multivariate mean shape given all traits (n = 20) include algivores – invertivores, omnivores, and piscivores; sifting detritivores and piscivores; invertivores – piscivores and planktivores; and omnivores – piscivores and planktivores. Differences in multivariate mean shape given oral jaw traits (n = 9) include algivores – sifting detritivores, invertivores, omnivores, and piscivores; non-sifting detritivores and piscivores; sifting detritivores – omnivores, piscivore, and planktivores; invertivores – piscivores and planktivores; and omnivores – piscivores and planktivores. Differences in multivariate mean shape given pharyngeal jaw traits (n = 11) include planktivores – invertivores and omnivores. Raw measurements for each specimen, mean log shape ratios for each species, and detailed trait definitions are available in the Supplementary Materials.

**Extended Data Fig. 4:**
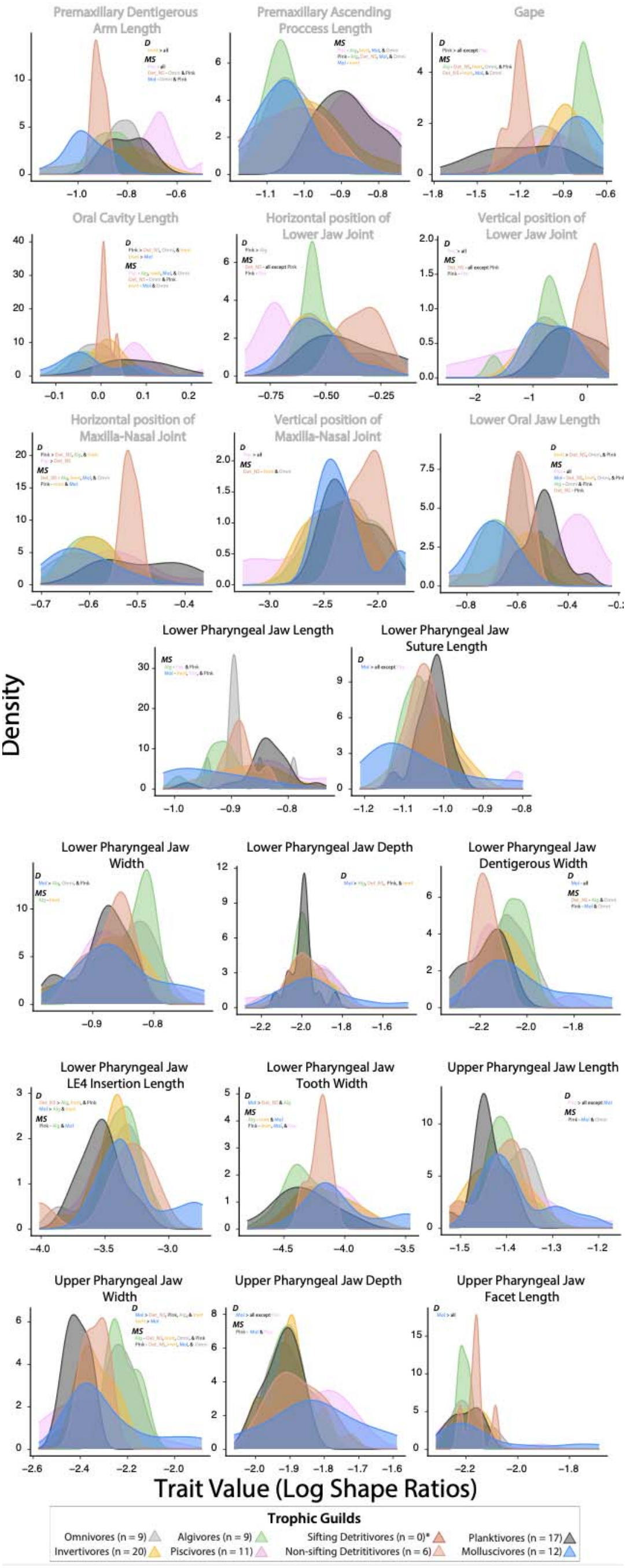
Interspecific variation in log shape ratios for oral (gray titles) and pharyngeal (black titles) jaw traits across Lake Victoria cichlid trophic guilds, noting differences in disparity (D) and mean shape (MS). Multivariate differences in disparity are reported in Fig. 3 and Extended Data Fig. 2. Differences in multivariate mean shape given all traits (n = 20) include algivores – non-sifting detritivores, invertivores, piscivores, and planktivores; non-sifting detritivores – invertivores, omnivores, and piscivores; and planktivores – invertivores, molluscivores, and piscivores. Differences in multivariate mean shape given oral jaw traits (n = 9) include algivores – non-sifting detritivores, piscivores, and planktivores; non-sifting detritivores – invertivores, molluscivores, omnivores, and piscivores; planktivores – invertivores, molluscivores, and piscivores; as well as piscivores and molluscivores. Differences in multivariate mean shape given pharyngeal jaw traits (n = 11) include algivores and invertivores; as well as planktivores – algivores, invertivores, and molluscivores. Raw measurements for each specimen, mean log shape ratios for each species, and detailed trait definitions are available in the Supplementary Materials.

**Extended Data Fig. 5:**
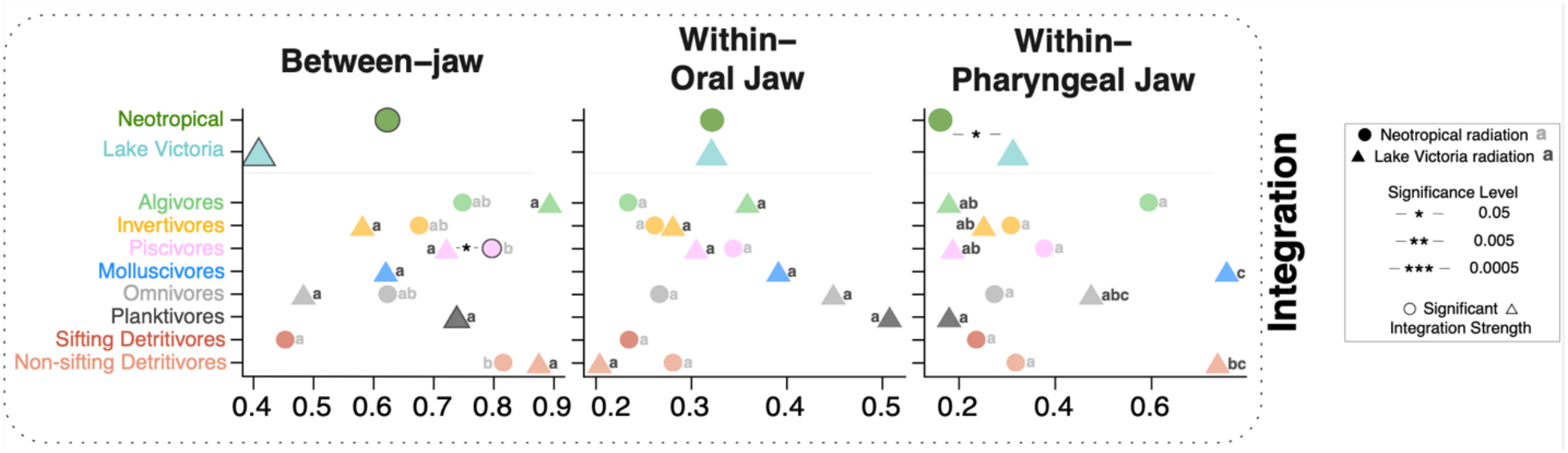
Comparisons of evolutionary covariance among trophic guilds within each radiation, where a shared letter indicates statistically similar integration strength. Tip-based estimates of evolutionary integration between (rPLS) and within (Vrel) oral and pharyngeal jaw systems, where outlined shapes indicate significant values (effect size ≥ 1.75 or p ≤ 0.05). Asterisks between plot points indicate significant pairwise differences between the radiations.

**Extended Data Fig. 6:**
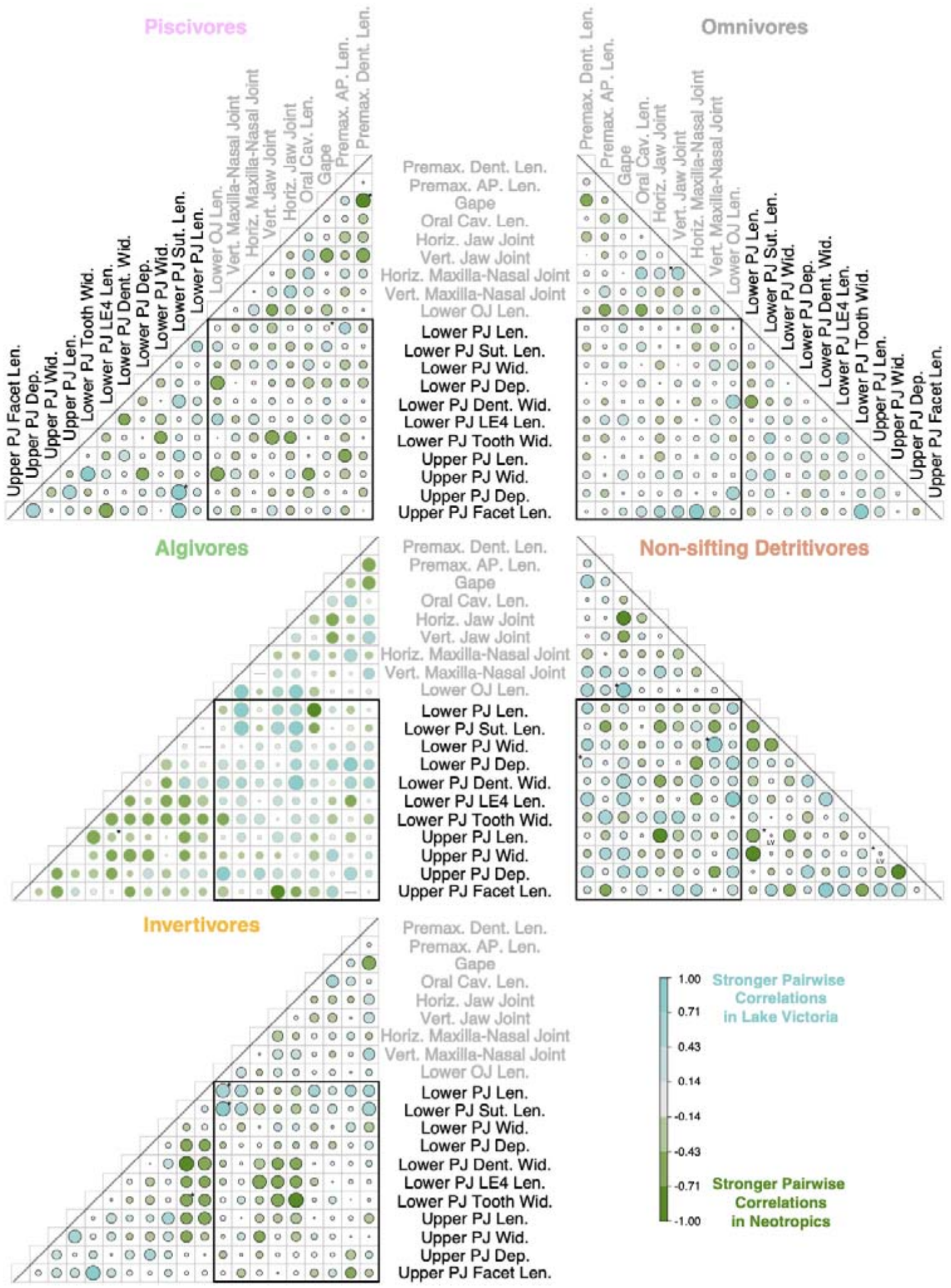
Differences in tip-based estimates of pairwise trait correlations in Lake Victoria and Neotropical trophic guilds. Circle size and color represent the difference in absolute value correlation strength and the radiation with the stronger correlation, respectively. Asterisks indicate a significant difference between the two pairwise correlations (p ≤ 0.05) given a Bonferroni p-value correction. The black box outlines pairwise correlations between oral (gray text) and pharyngeal (black text) jaw traits. Dashes indicate that pairwise correlations are not greater than those found between traits simulated under Brownian Motion in either radiation.

**Extended Data Fig. 7:**
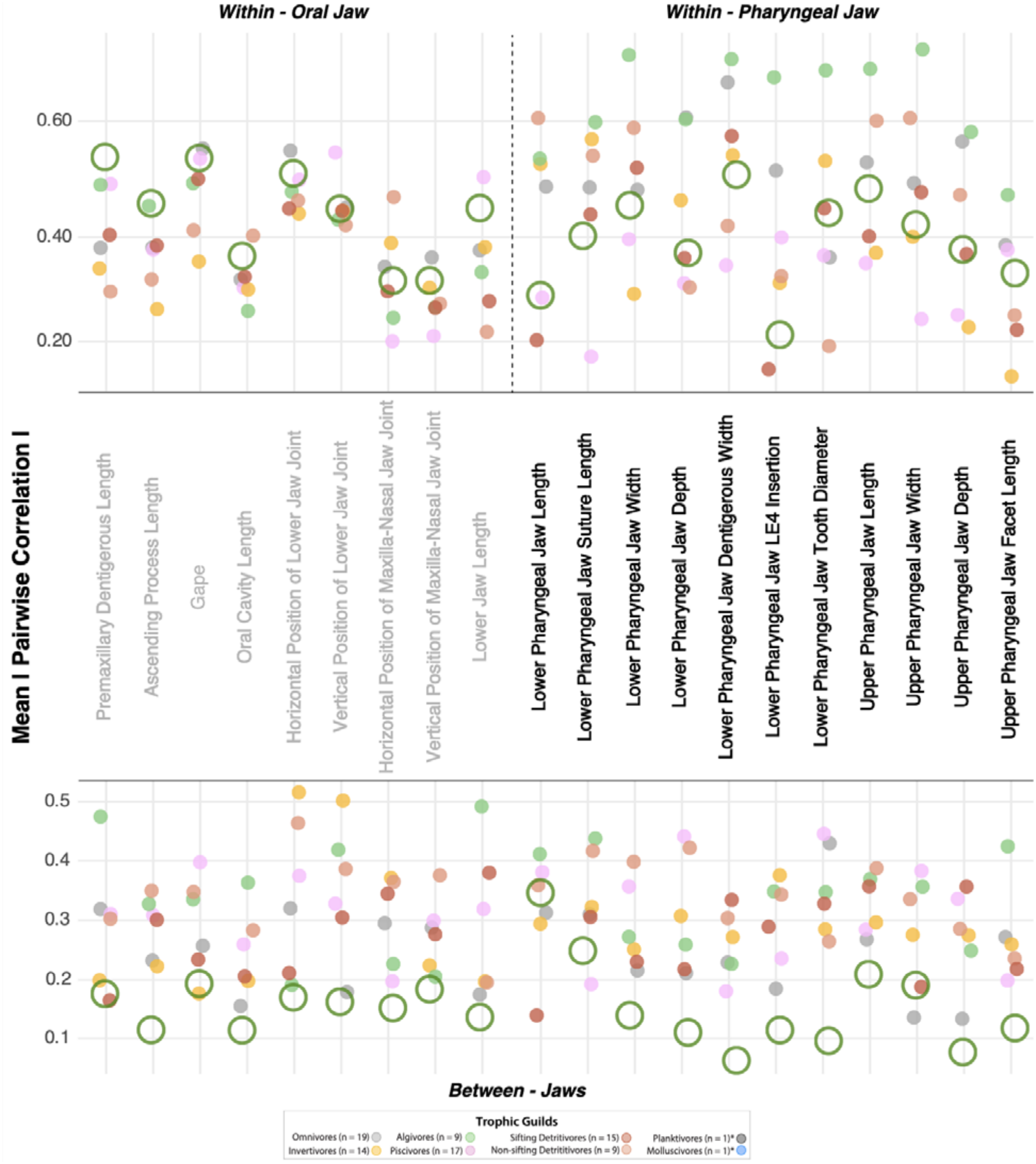
Mean absolute value pairwise correlations within and between oral and pharyngeal jaw traits in each trophic guild in the Neotropical radiation. Hollow green circles represent the radiation-wide average.

**Extended Data Fig. 8:**
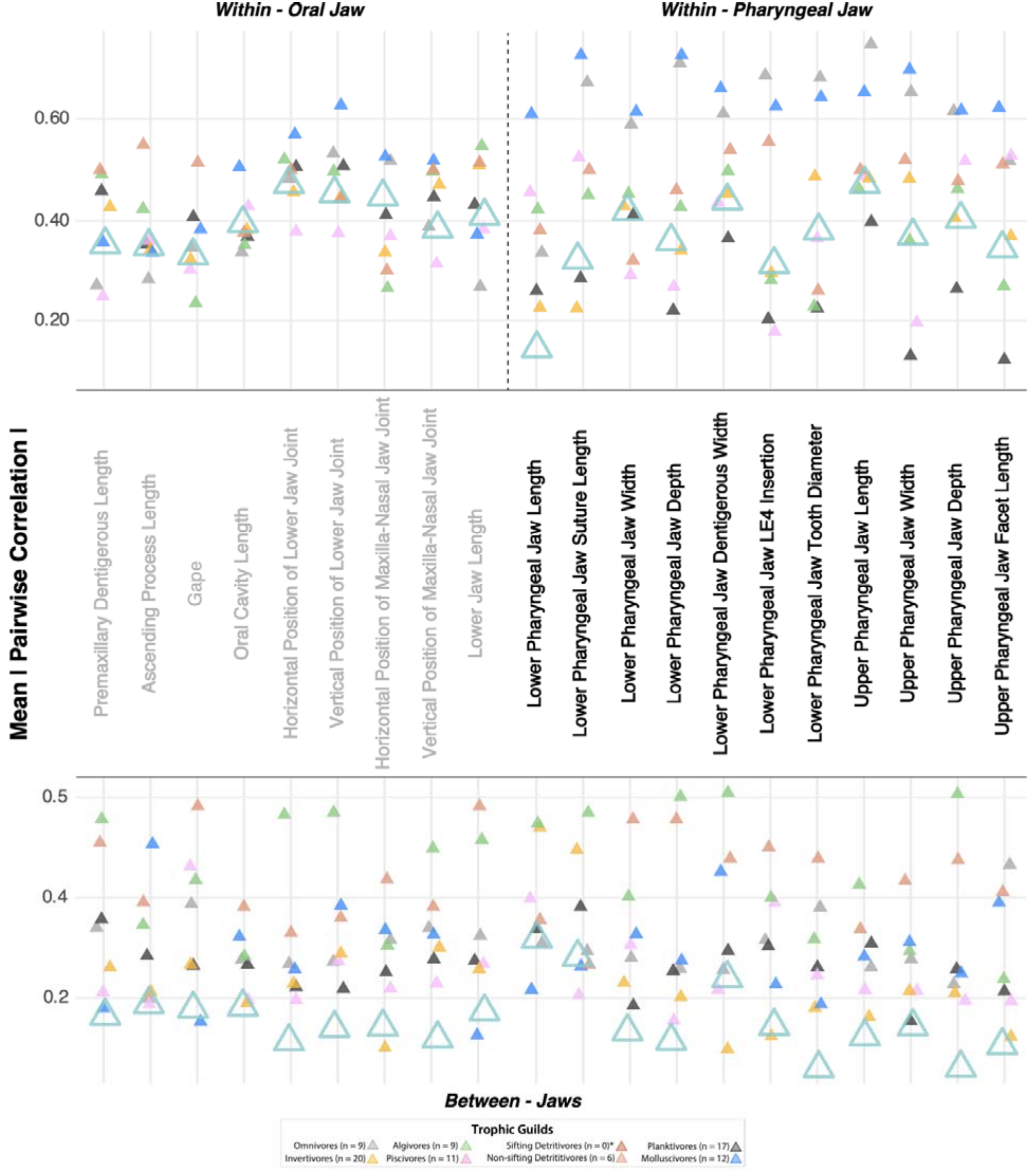
Mean absolute value pairwise correlations within and between oral and pharyngeal jaw traits in each trophic guild in the Lake Victoria radiation. Hollow blue triangles represent the radiation-wide average.

**Extended Data Fig. 9:**
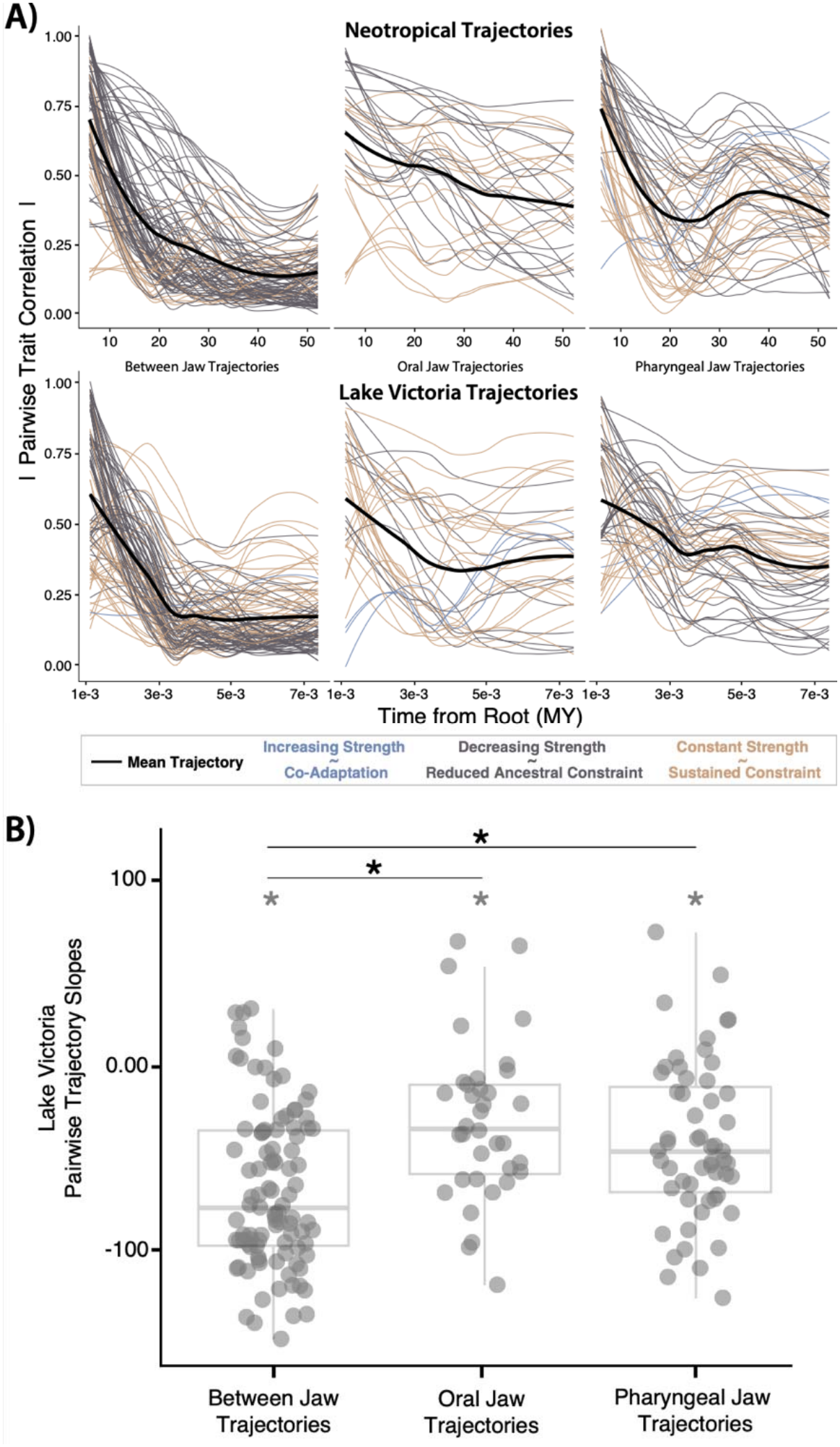
A) Trajectories of absolute value pairwise trait correlations through the course of adaptive radiation in Neotropical and Lake Victoria cichlids. Colors represent a significantly positive (blue), negative (gray), or constant (tan) slope computed from a linear regression of each individual pairwise relationship (n = 190; p ≤ 0.05), though many slopes lose statistical significance (i.e., are considered constant) when using a Bonferroni p-value correction. **(B)** Distributions of trajectory slopes from linear regressions of pairwise traits correlations through time as seen in Lake Victoria cichlids. Asterisks indicate a significant difference between each unit’s mean slope and zero (gray; p ≤ 0.05) and between unit means (black; p ≤ 0.05).

**Extended Data Fig. 10:**
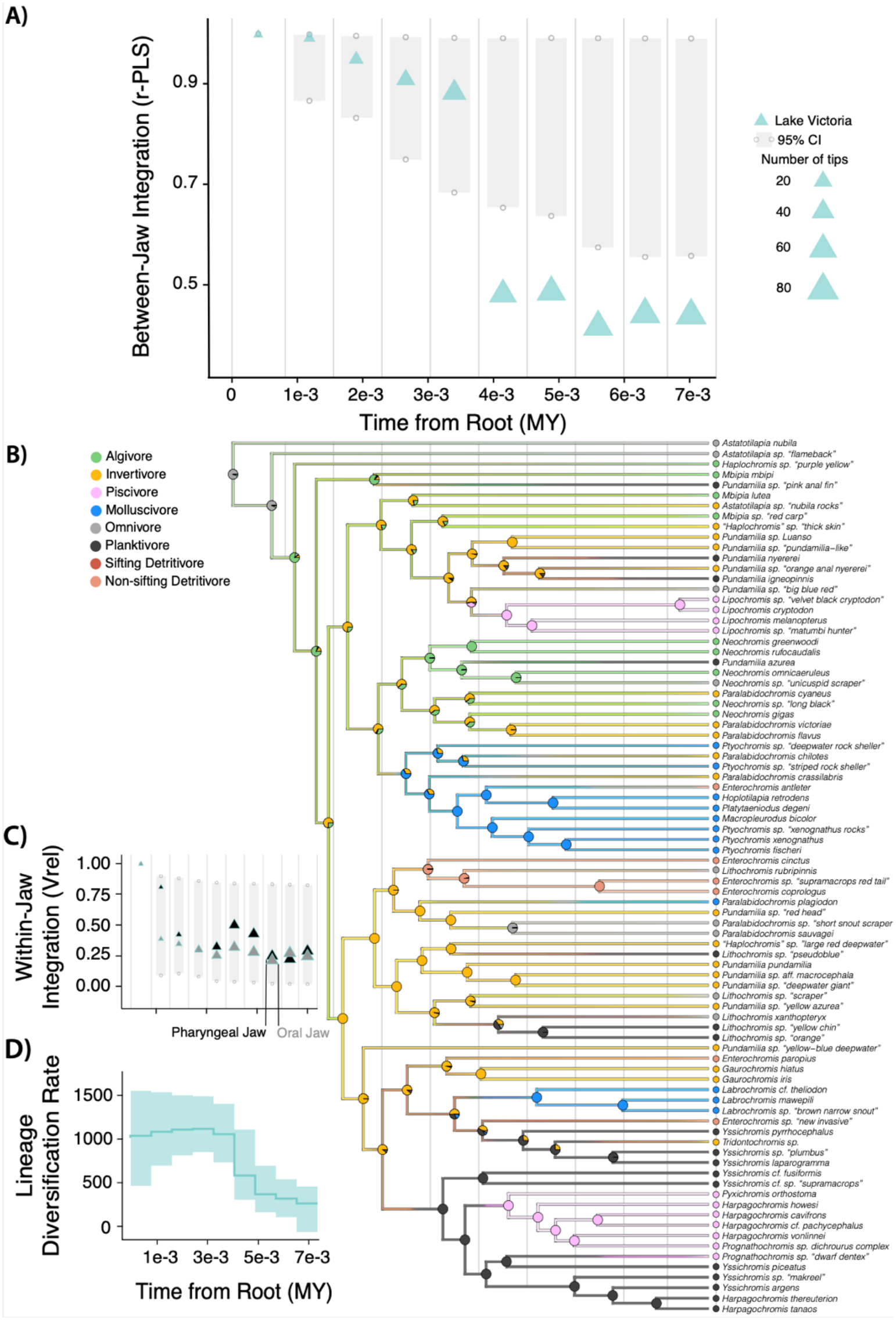
: (A, **C)** Integration through time analyses in the Lake Victoria cichlid radiation. **(B)** Ancestral state estimation of trophic ecology in Lake Victoria cichlids depicted with a representative stochastic character map. **(D)** Net lineage diversification rates among Lake Victoria cichlids as estimated with an episodic birth-death model.

**Supplementary Figure 1:**
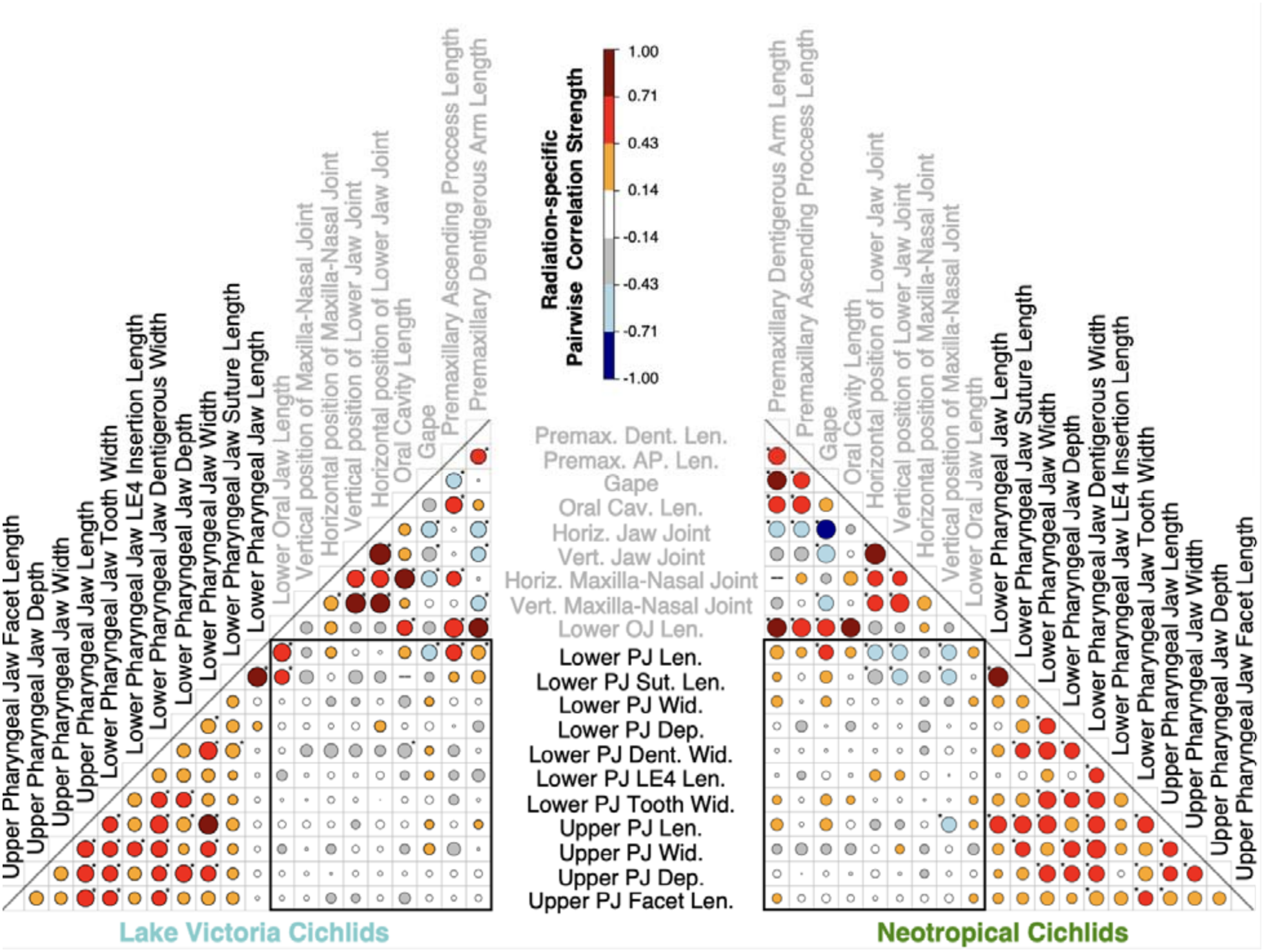
Pairwise trait correlation matrices for Lake Victoria and Neotropical cichlid radiations. Asterisks indicate a significant pairwise correlation (p ≤ 0.05) given a Bonferroni p-value correction. Dashes indicate that pairwise correlations are not greater than those found between traits simulated under Brownian Motion. The black box outlines pairwise correlations between oral (gray text) and pharyngeal (black text) jaw traits.

**Supplementary Figure 2:**
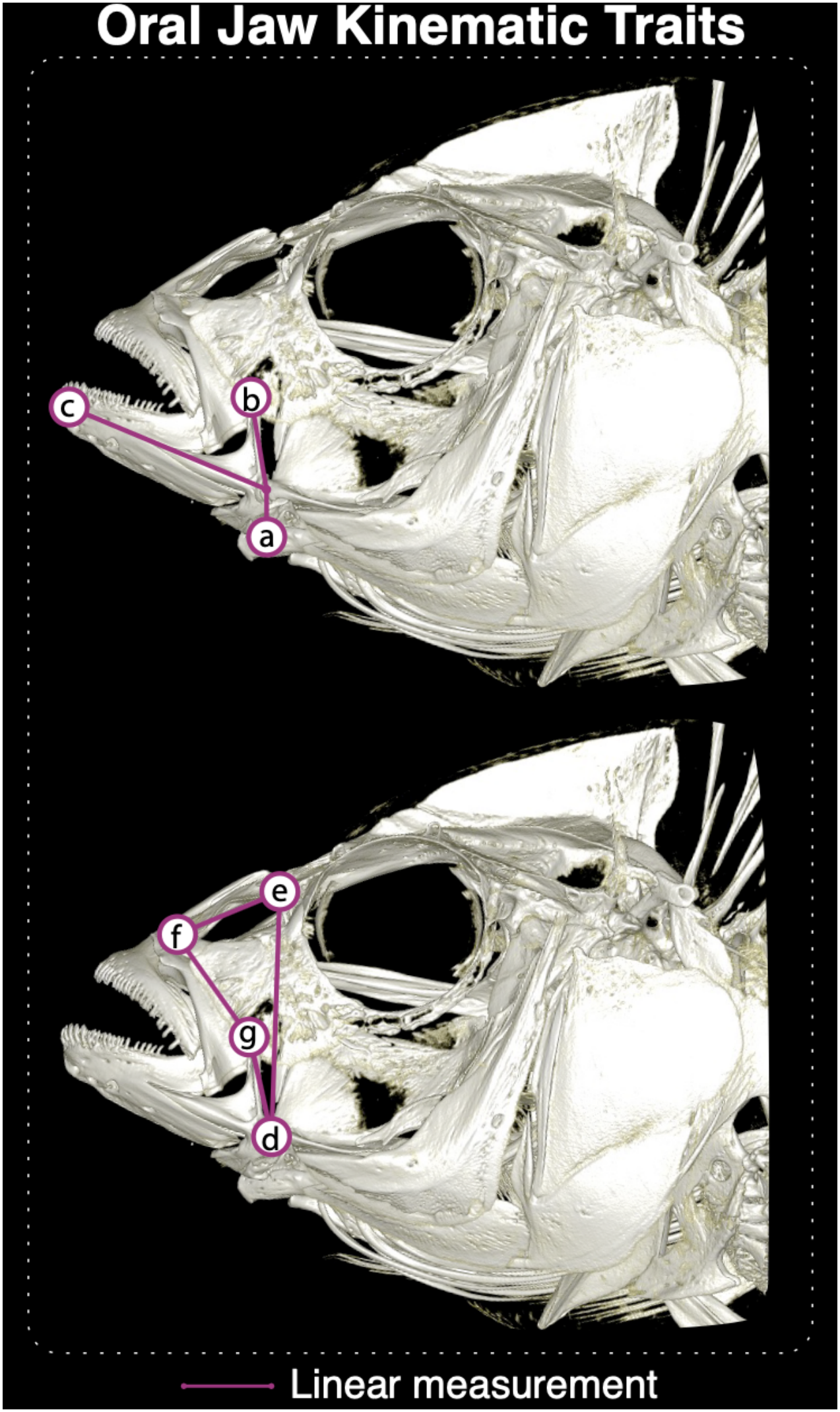
Three oral jaw lever ratios were used to characterize the kinematic diversity of the cichlid feeding system, depicted with Lake Victoria invertivore, *Paralabidochromis crassilabris*. Opening and closing mechanical advantage were computed by dividing opening and closing in-levers (a, b) by lower oral jaw length (i.e., out-lever; c). Oral jaw kinesis – a trait describing the total amount of shape change in the oral four-bar linkage system given a fixed rotation of the lower oral jaw^124^ – was computed by using measures of the fixed (d-e), nasal (e-f), maxilla (f-g), and jaw (g-d) linkages. As these measurements are size-independent lever ratios, they were not size scaled using the geometric mean of head size. Lever ratios were averaged across specimens and log-transformed to achieve normal distributions, resulting in species means (Supplementary Table 3) that were analyzed separately from linear measurements due to incommensurate scaling^125^. For select analyses, log shape ratios were converted to standard normal deviates (i.e., z-scores) using the *scale* function^128^ to ensure commensurate units and scales across all measurements^125,130^.

**Supplementary Figure 3:**
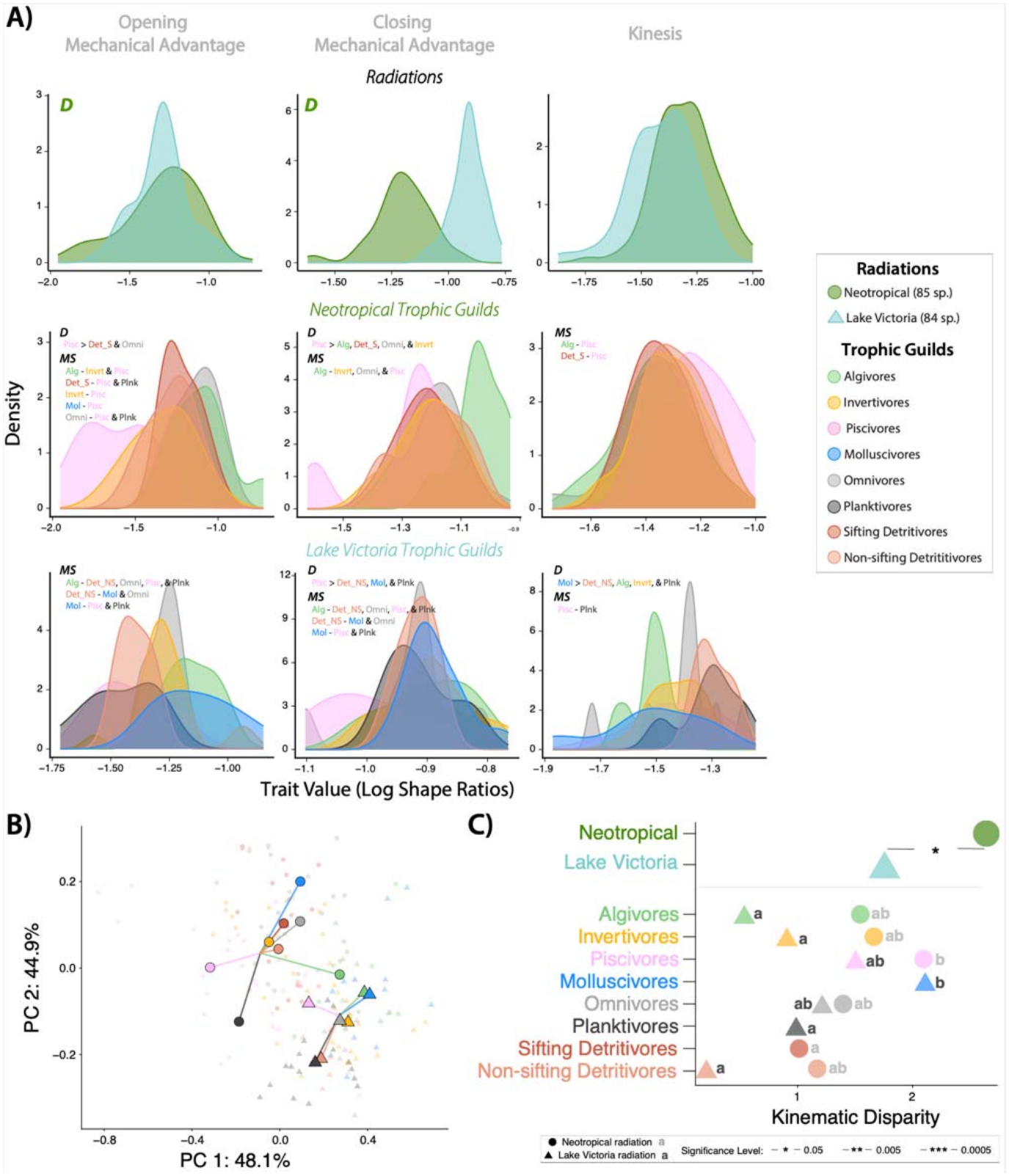
A) Interspecific variation in log lever ratios for three oral jaw kinematic traits across the radiations and each radiation’s trophic guilds noting differences in disparity (D) and mean shape (MS). Differences in multivariate mean shape given all three traits among Neotropical cichlids include algivores and invertivores; and piscivores – algivores, sifting detritivores, invertivores, and omnivores. Among Lake Victoria cichlids, multivariate mean shape differences include algivores – non-sifting detritivores and planktivores; non-sifting detritivores – invertivores and molluscivores; and planktivores – invertivores, molluscivores, and piscivores. Raw measurements for each specimen, log lever ratios for each species, and detailed trait definitions are available in Supplementary Tables 1 & 2 and the Supplementary Materials. (B) Guild-specific evolutionary trajectories from each radiation’s ancestral phenotype in a phylomorphospace of oral jaw kinematic traits (n = 3). (C) Comparisons of kinematic variance, where asterisks between plot points indicate significant pairwise differences between the radiations and a shared letter indicates statistically similar variance between trophic guilds within the specified radiation.

**Supplementary Figure 4:**
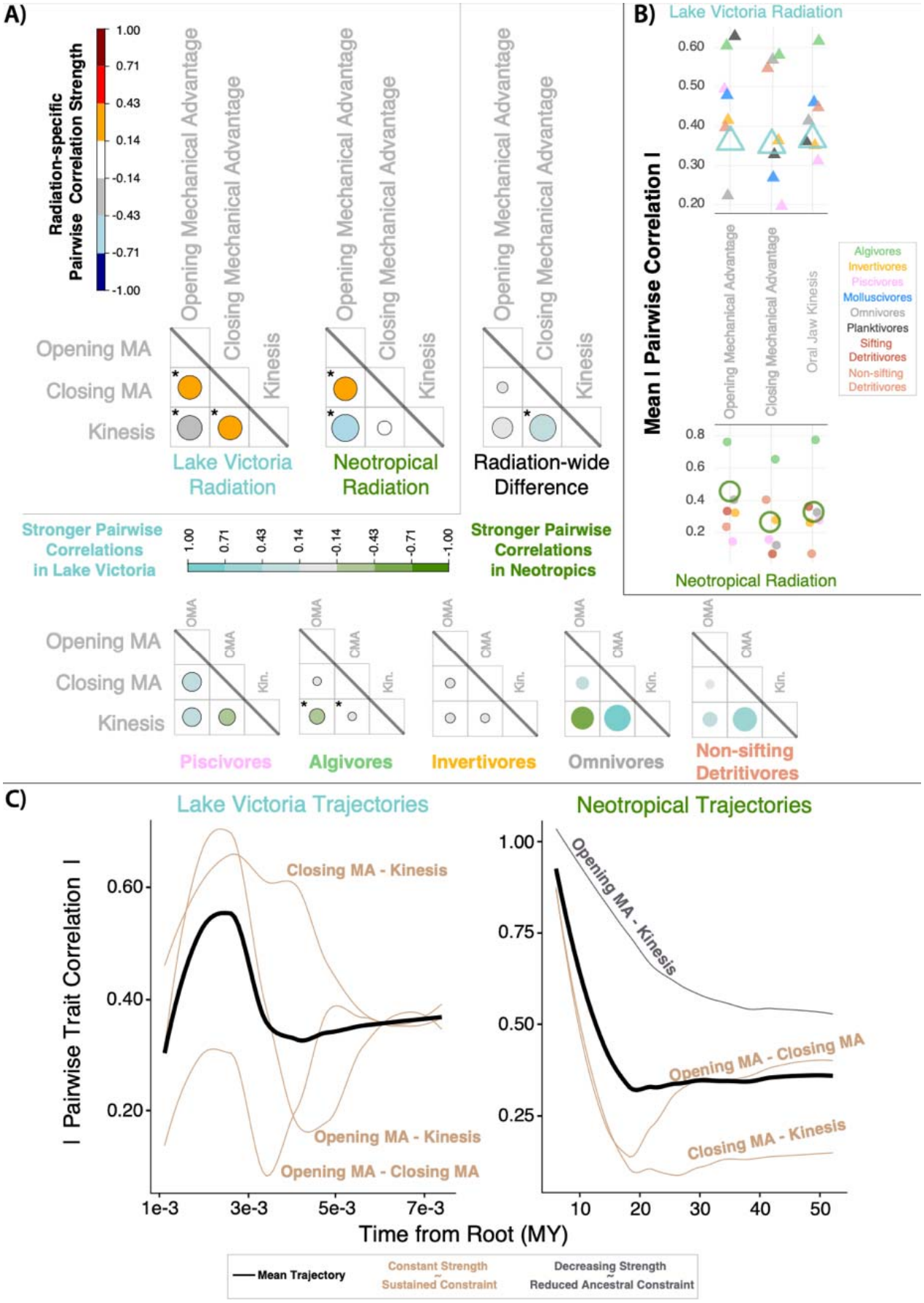
A) Pairwise trait correlation matrices for oral jaw kinematic traits in Lake Victoria and Neotropical cichlid radiations, as well as the differences in the absolute value of each pairwise correlation across all species in each radiation and the subset of species within each trophic guild. Asterisks indicate a significant pairwise correlation or a significant difference between the two pairwise correlations (p ≤ 0.05) given a Bonferroni p-value correction. (B) Mean absolute value pairwise correlations between oral jaw kinematic traits summarized by trophic guild in each radiation. Hollow shapes represent the radiation-wide average. (C) Trajectories of absolute value pairwise trait correlations through the course of adaptive radiation in Lake Victoria and Neotropical cichlids. Colors represent a significantly positive (blue), negative (gray), or constant (tan) slope computed from a linear regression of each individual pairwise relationship (n = 3; p ≤ 0.05) given a Bonferroni p-value correction.

**Supplementary Figure 5:**
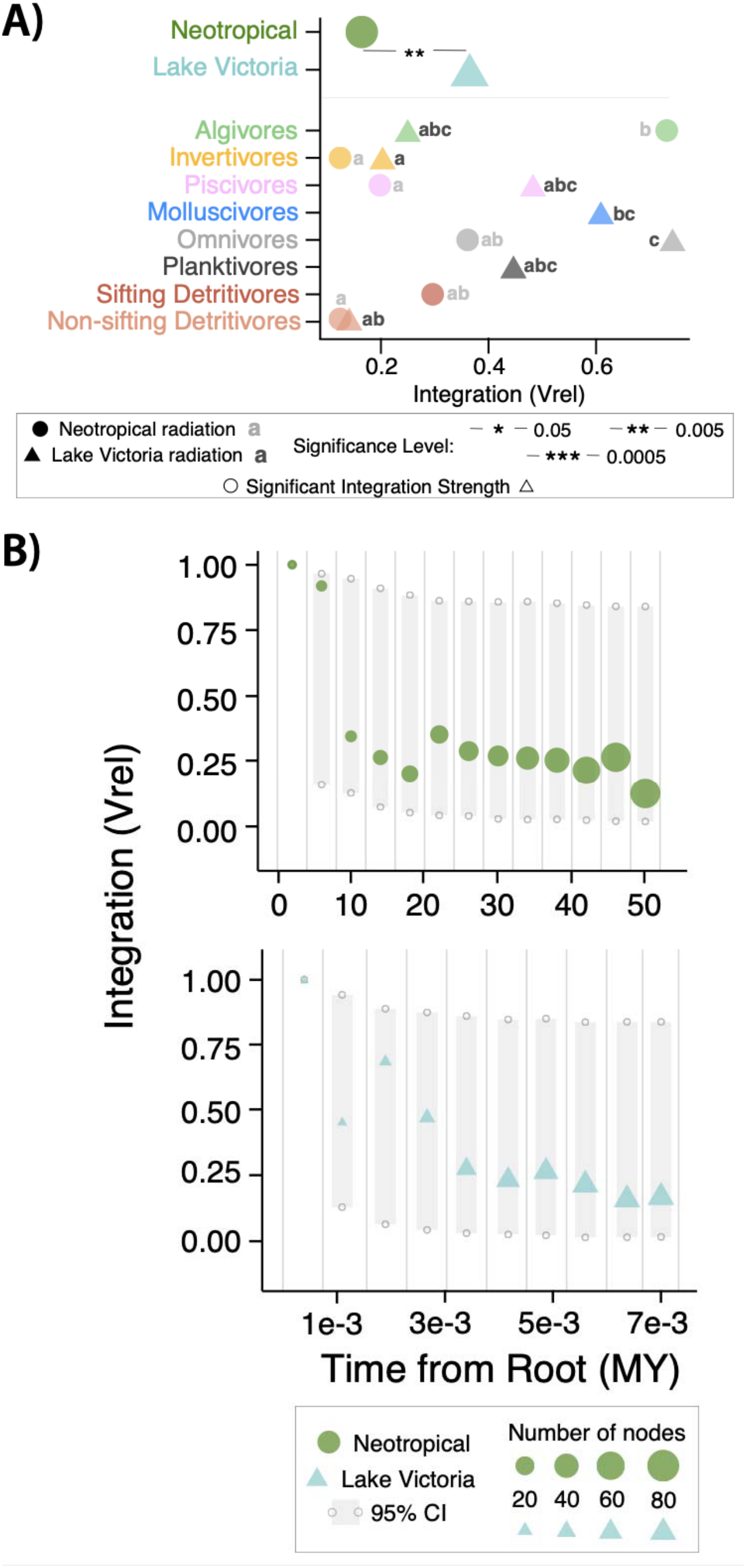
A) Tip-based estimates of evolutionary integration (Vrel) among oral jaw kinematic traits (n = 3), where outlined shapes indicate significant values (effect size ≥ 1.75). Asterisks between plot points indicate significant pairwise differences between the radiations and a shared letter indicates statistically similar covariance between trophic guilds within the specified radiation. (B) Integration through time analyses in Neotropical and Lake Victoria cichlid radiations for oral jaw kinematic traits (n = 3). The evolutionary integration between kinematic and pharyngeal jaw traits was not estimated as trait scales are incommensurate.

## Supplementary Figures, Tables, & Materials

**Supplementary Table 1* —** Raw morphological data for 534 specimens. We include additional information regarding each specimens’ museum accession number where applicable and family classification (Fishbase, May 2026). Additional species information can be found in the species level data in Supplementary Table 2. Detailed descriptions of the measurements and guides to measuring specimens in Avizo are available in the Supplementary materials. µCT scans of Lake Victoria specimens can be accessed on BioImage Archive under DOI: 10.6019/S-BIAD2928**.

**Supplementary Table 2* —** Log-shape ratios for 23 morphological and functional traits across 169 cichlid species. Detailed descriptions of the measurements and guides to measuring specimens in Avizo are available in the Supplementary materials. We include additional information regarding each species’ scientific name according to Fishbase (November 2026) if it differs from the name on the tree, the species used as proxy for taxa in the dataset that are not present on the phylogenetic tree (n = 4), family classification (Fishbase, May 2026), trophic guild assignment and references, and the number of specimens that comprise each species’ average trait values.

*\*Both supplementary data tables 1 and 2 have been deposited on Data Dryad at* https://doi.org/10.5061/dryad.wwpzgmt32*, and will be publicly available upon manuscript acceptance. Please contact me (alexus.roberts [at] unibe [dot] ch or alexusrh [dot] phd [at] gmail [dot] com) with questions or to interest in accessing the data*.

*\*\*µCT scans of Lake Victoria specimens archived on BioImage Archive are embargoed until May 1, 2027 due to use in multiple publications undergoing review. Please contact me (alexus.roberts [at] unibe [dot] ch or alexusrh [dot] phd [at] gmail [dot] com) with questions or to interest in accessing the data*.

**Supplementary Table 3:**
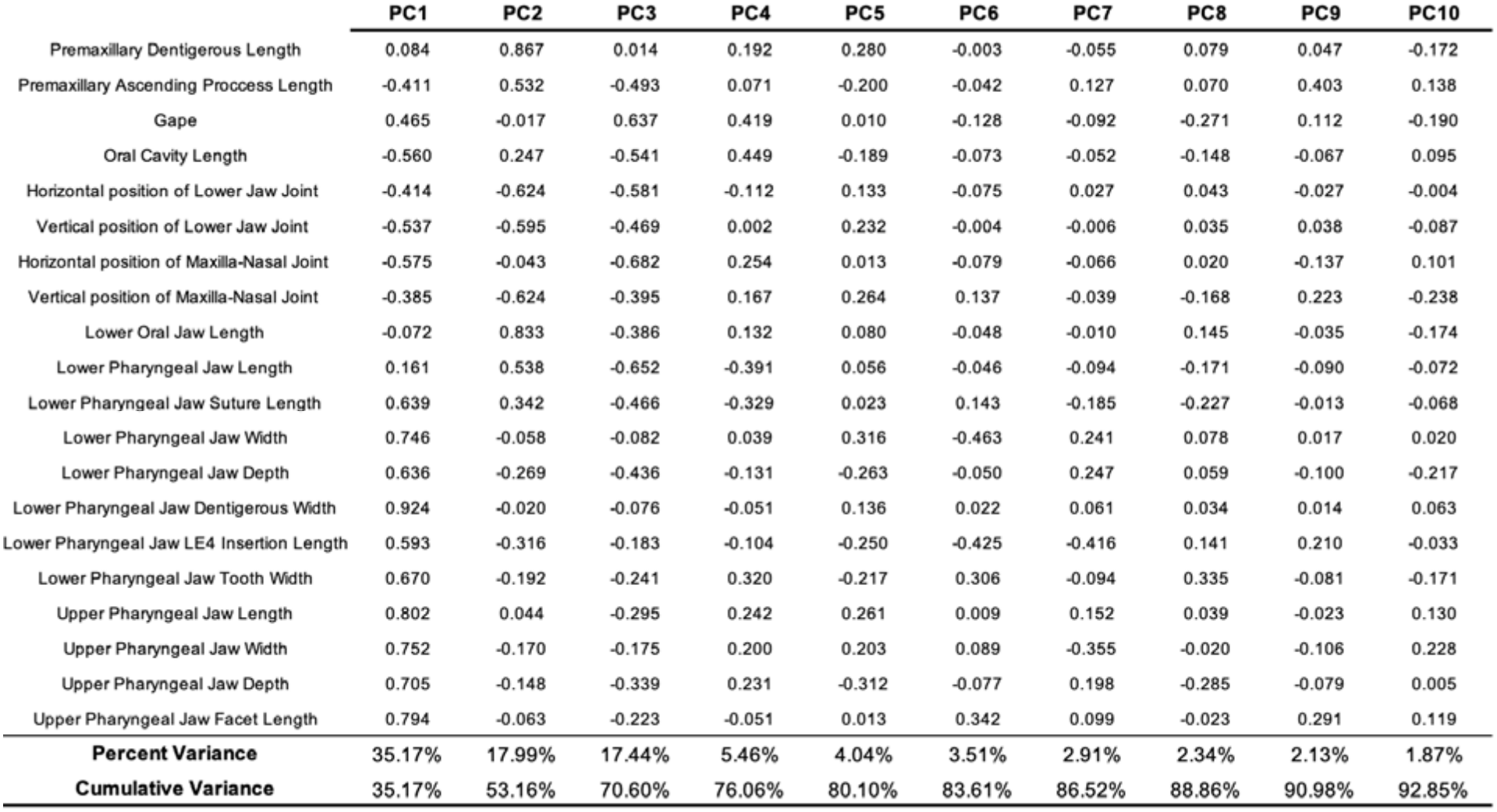
Loadings for the first ten phylogenetic principal component axes, representing ∼90% of variation in a pPCA of 20 feeding-related traits (Fig. 2A). Raw trait measurements for each specimen and log shape ratios for each species are available in Supplementary Tables 1 and 2. Detailed descriptions of the measurements and guides to measuring specimens in Avizo are available in the Supplementary materials.

**Supplementary Table 4:** Loadings for the three phylogenetic principal component axes, representing ∼100% of variation in a pPCA of three oral jaw kinematic traits (Supplementary Figure 1). Raw trait measurements for each specimen and log shape ratios for each species are available in Supplementary Tables 1 and 3. Detailed descriptions of the measurements and guides to measuring specimens in Avizo are available in the Supplementary materials.

|  | **PC1** | **PC2** | **PC3** |
|---|---|---|---|
| Opening Mechanical Advantage | 0.926 | 0.262 | -0.273 |
| Closing Mechanical Advangtage | 0.730 | -0.630 | 0.266 |
| Oral Jaw Kinesis | -0.231 | -0.939 | -0.254 |
| **Percent Variance** | 48.10% | 44.90% | 7.00% |
| **Cumulative Variance** | 48.10% | 93.00% | 100.00% |

## Additional Supplementary Materials

- Data files (.csv)*

- Raw data by specimen — Supplementary Table 1
- Log means by species — Supplementary Table 2
- Phylogenetic Trees (.tre)*

- Neotropical
- Lake Victoria
- Code*

- RMarkdown File (.Rmd)
- RevBayes Scripts (.txt/.Rmd)
- Linear Measurements Definitions + Avizo Protocol (.pdf)**

- Definitions and images of all measurements
- A guide to segmenting + taking measurements in Avizo (from A.S.R.H.)
- A <u>link</u> to the guide for measuring in 3D slicer (from M.L.)

*\*Supplementary data files, trees, and have been deposited on Data Dryad at* https://doi.org/10.5061/dryad.wwpzgmt32*, and will be publicly available upon manuscript acceptance. Please contact me (alexus.roberts [at] unibe [dot] ch or alexusrh [dot] phd [at] gmail [dot] com) with questions or to interest in accessing the data or code*.

*\*\*Linear Measurements Definitions + Avizo Protocol are uploaded as Supplementary Materials with this preprint*.

