## Supplementary Materials for "Evolutionary integration through time reflects a mosaic of constraint and adaptation"

### Linear Measurements in Avizo

#### Measurements describing the size, shape, and function of fish jaws

Supplemental Material for Roberts-Hugghis et al., Nature of Integration

### Oral Jaws + Craniofacial Traits

| Horizontal Reference Line | NT: Line from the center-posterior margin of the plates that extend posteriorly from the end of the vertebral column (i.e., caudal peduncle) to the anterior tip of the premaxilla (base of anterior tooth row); measured from photographs; same as the standard length measurement.<br><br>LV: Line from the center of the contact point between the neurocranium and the first vertebrae (identified using orthoslices) to the anterior tip of the premaxilla (base of anterior tooth row); same as the head length measurement.<br><br>In both datasets, this line was drawn, but not measured |
| --- | --- |

Lateral View

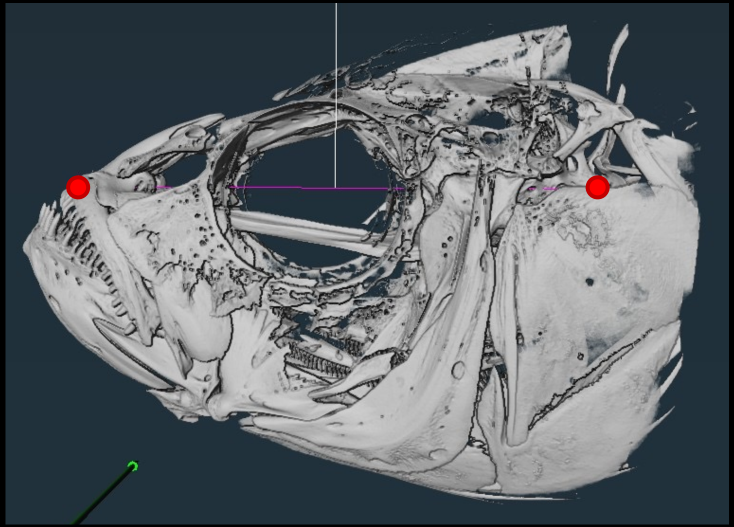

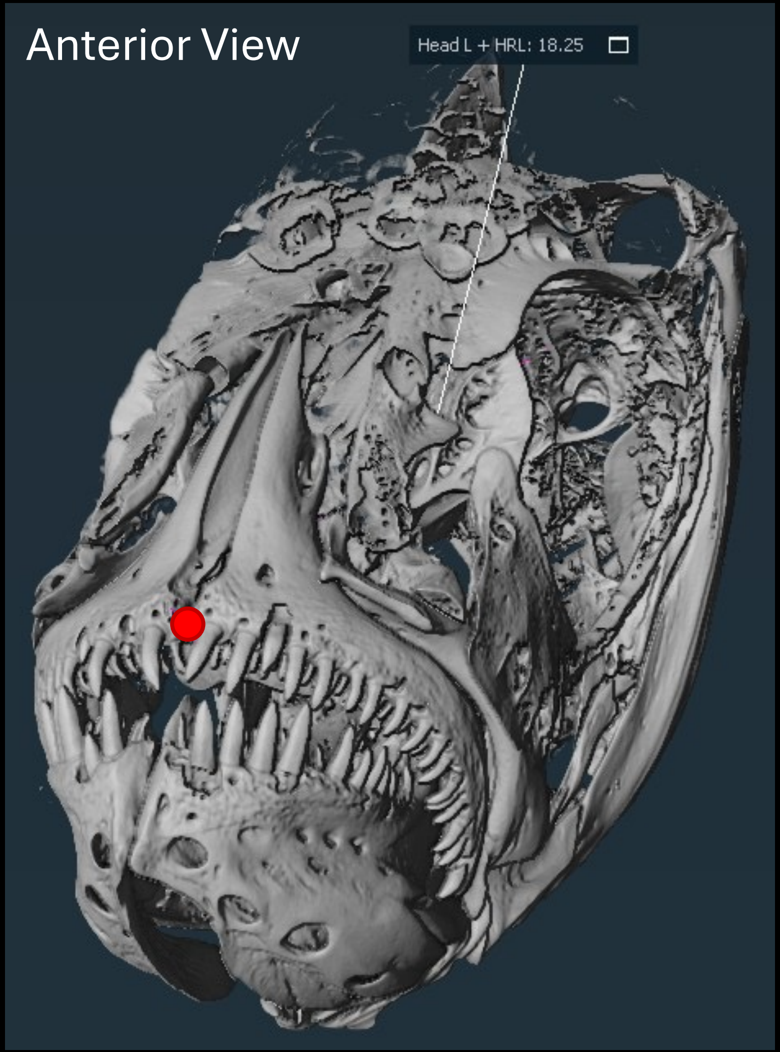



Anterior View

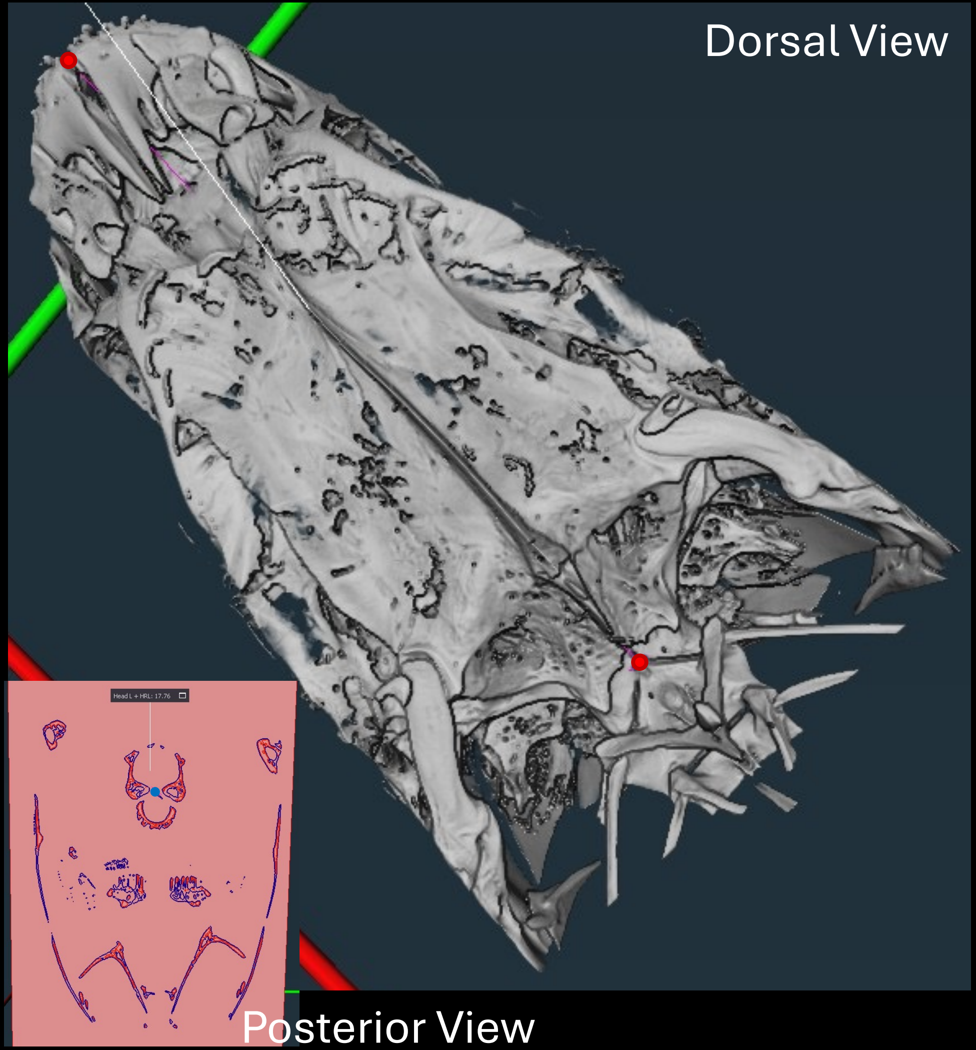



Dorsal View

Posterior View

See slide 5 for guidance on making this measurement on a C&S specimens (NT cichlids)

| | |
| --- | --- |
| Vertical Reference Line | Line perpendicular to the horizontal reference line that passes through the center of the orbit. Drawn on photographs in NT. |

Lateral View

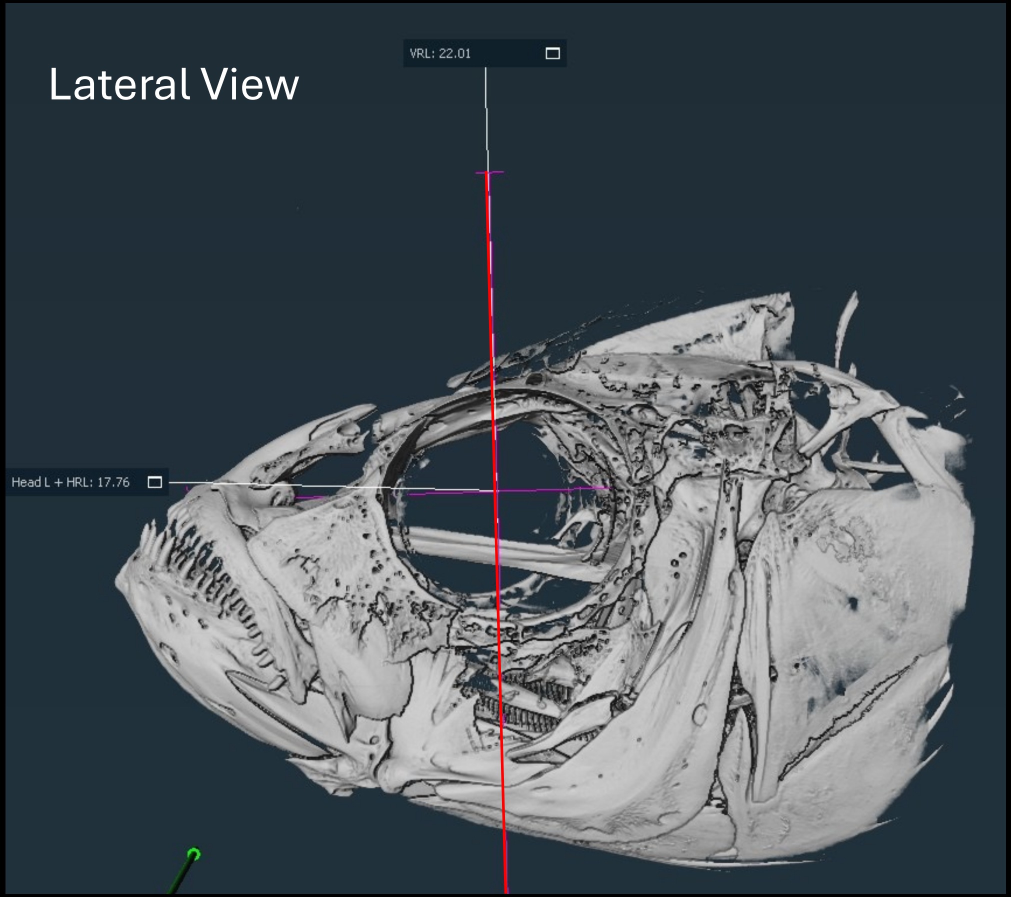


Dorsal – Lateral View

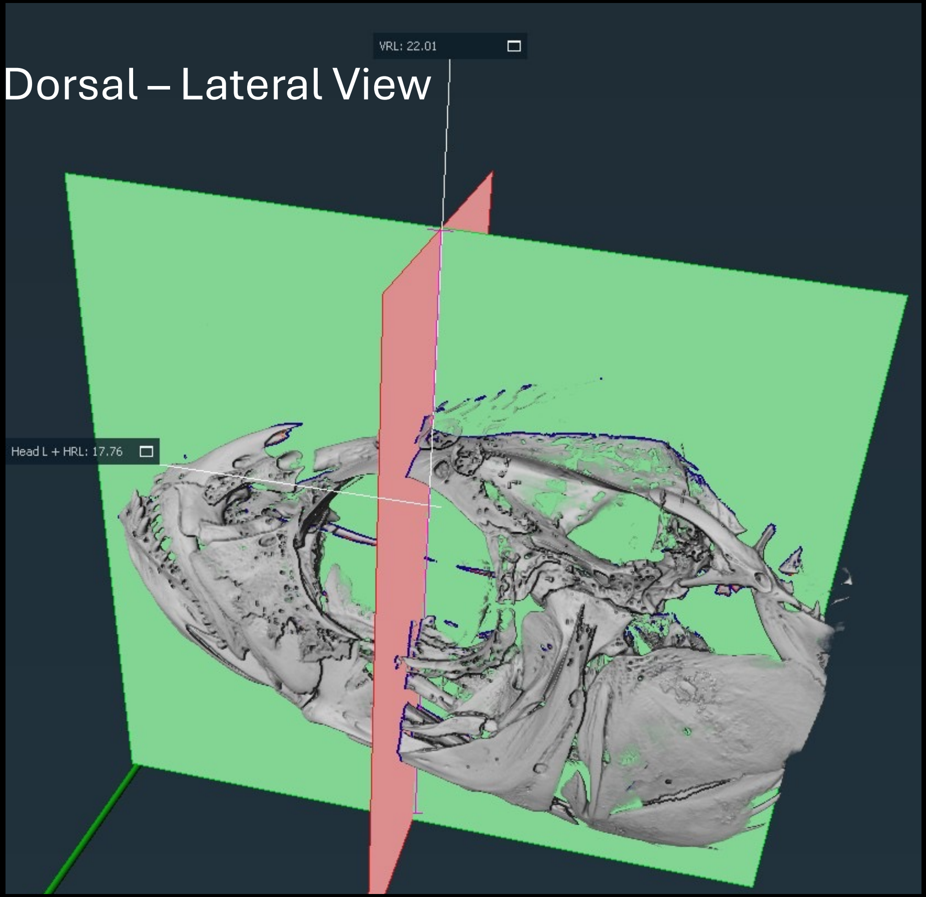

| | |
|---|---|
| Head Length | NT: Distance between the anterior tip of the premaxilla (base of first tooth row) and the contact point of the neurocranium with the first vertebrae; measured parallel to the horizontal reference line in photographs. Used for size correction only.<br><br>LV: Distance between the anterior tip of the premaxilla (base of anterior tooth row) and the center of the contact point between the neurocranium and the first vertebrae (identified using orthoslices); same as horizontal reference line. Used for size correction only. |

See slide 6 for additional guidance on making this measurement on a CT scans

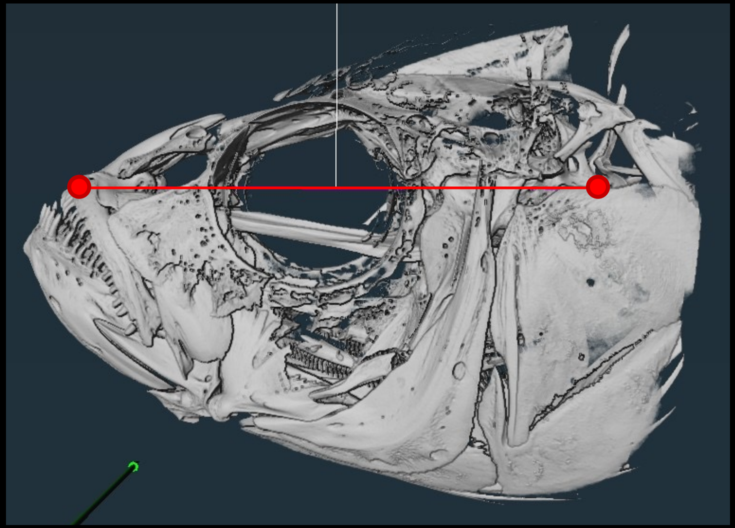

LV cichlid

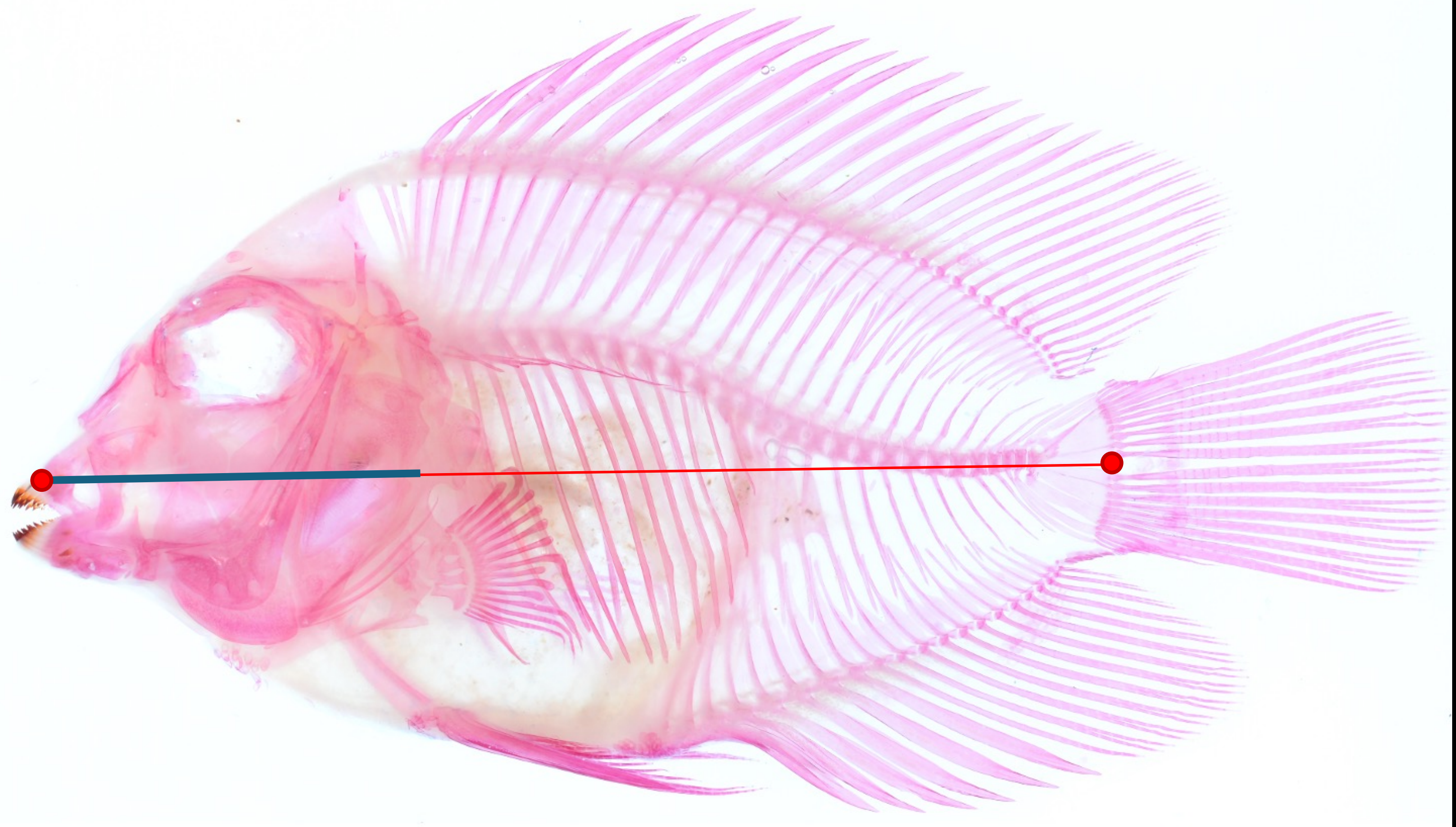

NT cichlid

Lateral Views

| | |
|---|---|
| Head Depth | Distance from the dorsal most point on the dorsal crest of the neurocranium to the ventral margin of the head aligned with the posterior margin of the operculum. Measured parallel to the vertical reference line in photographs in NT; measured using orthoslices in LV. Used for size correction only. |

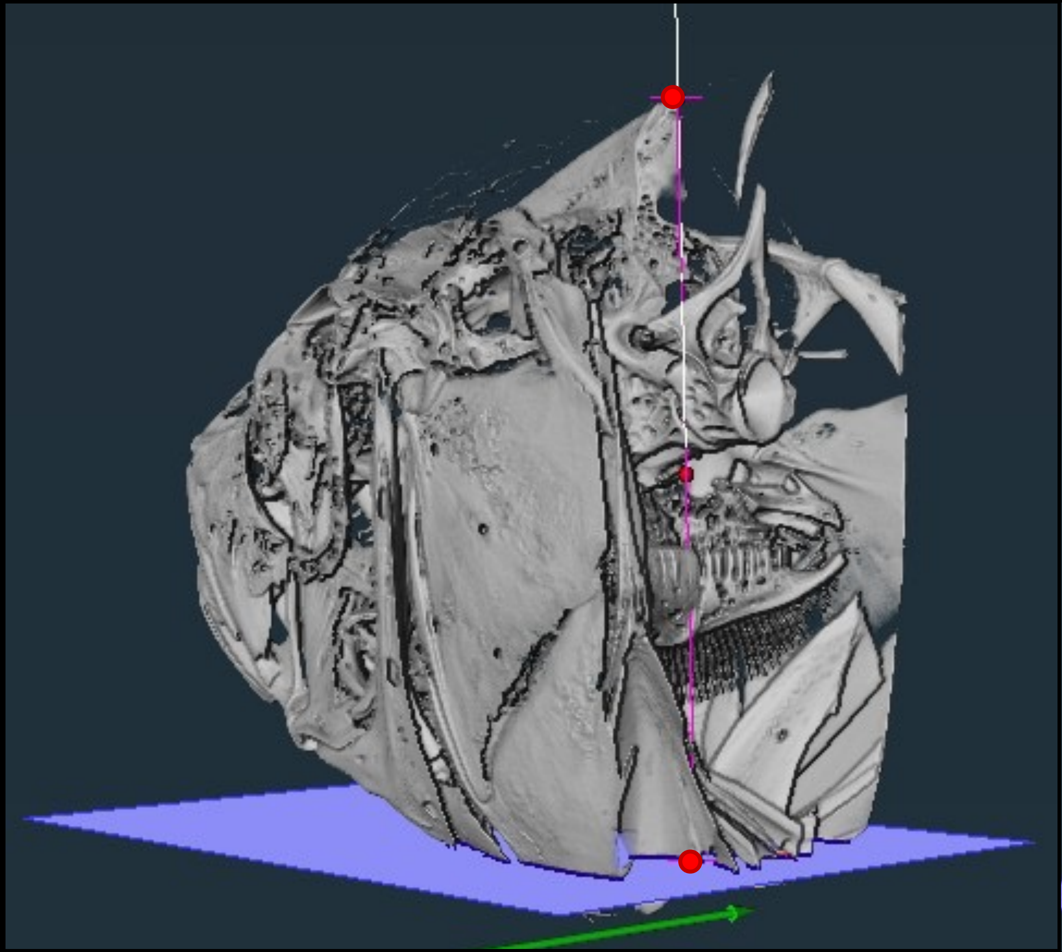

Posterior – Lateral View

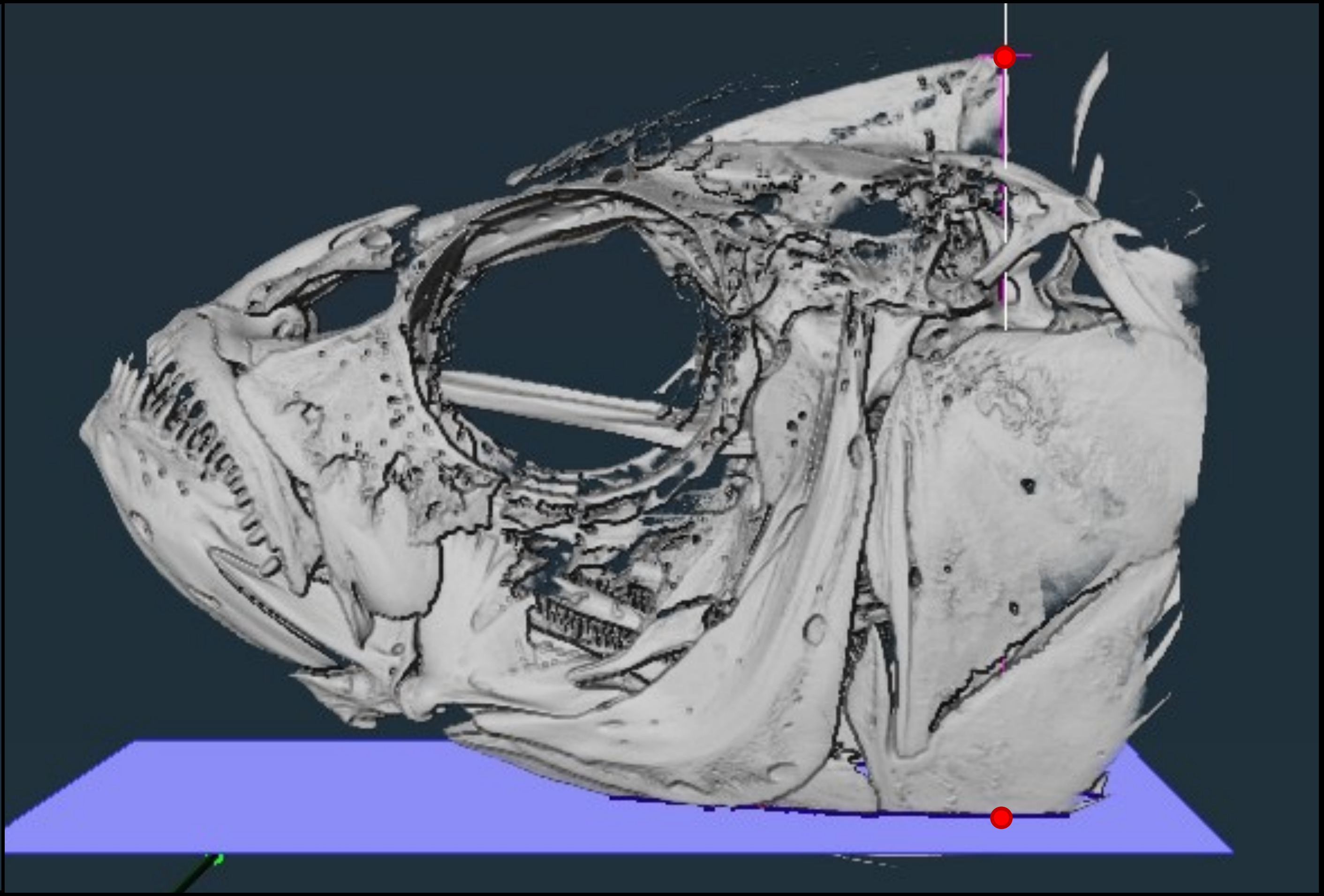

Lateral View

| | |
| --- | --- |
| Head Width | Maximum distance between the left and right sides of the head, perpendicular to the long axis of the fish. Typically behind the eye orbit on the thin, dorsal portion of the operculum. Used for size correction only. |

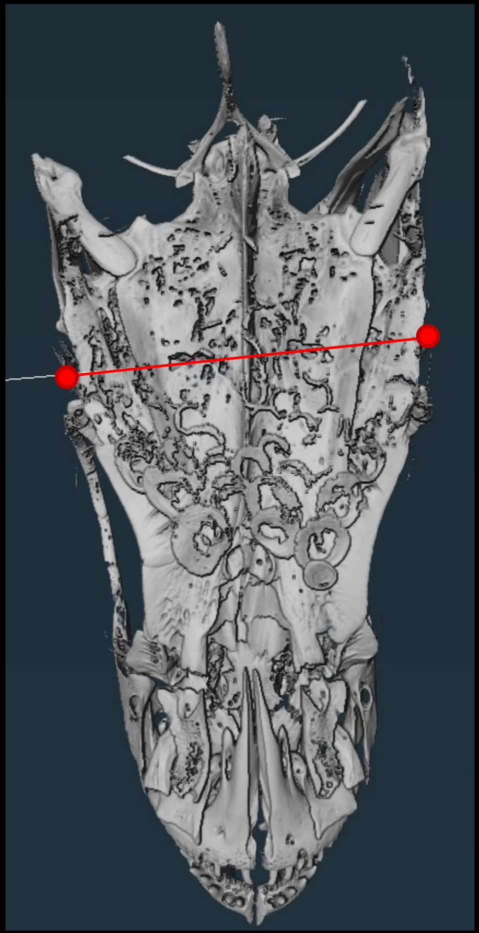

Dorsal View

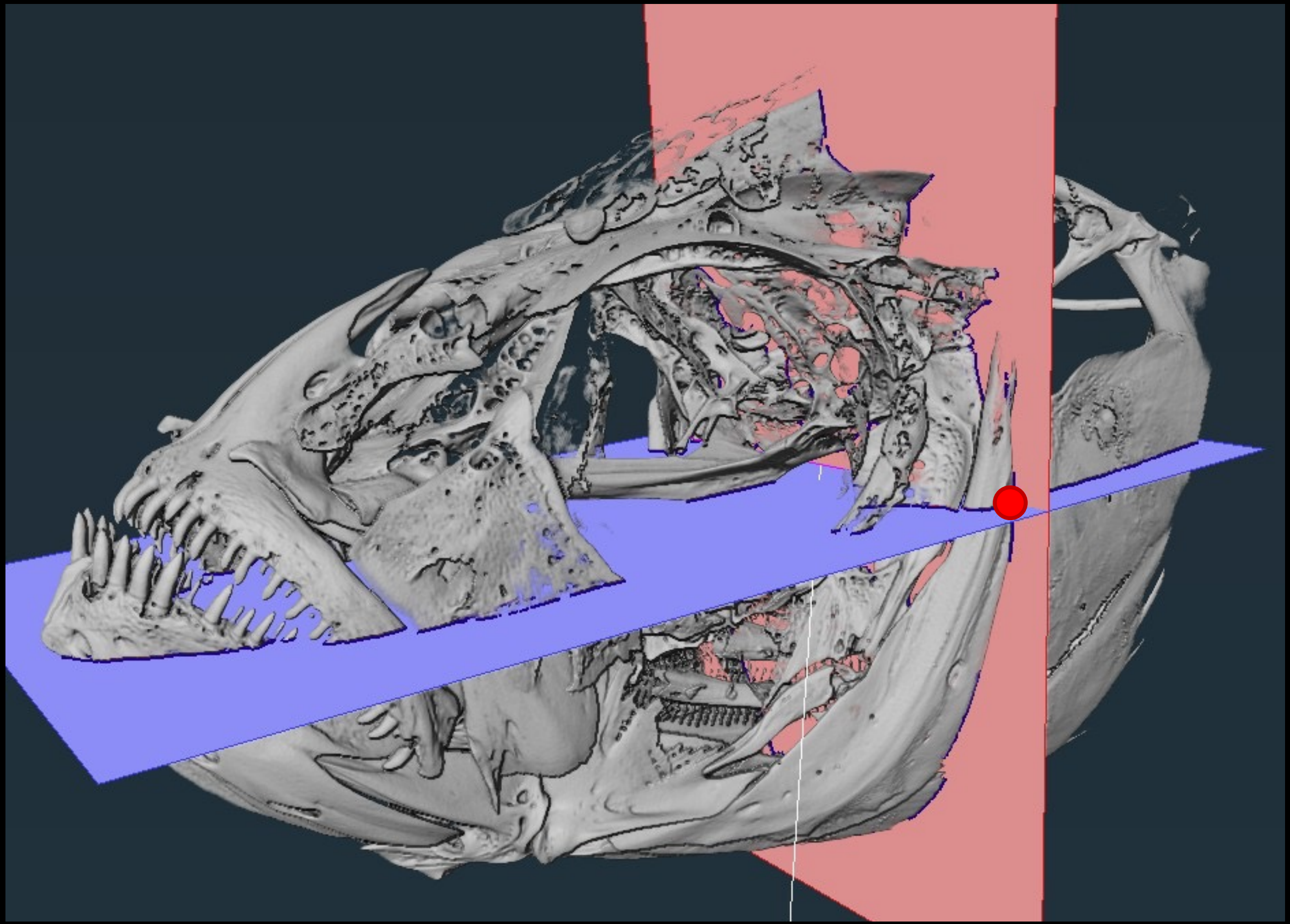

Anterior – Lateral View

| | |
| --- | --- |
| Gape | NT: Horizontal distance between the corners of the mouth while the jaws are protruded<br><br>LV: Horizontal distance between the articular-quadrate joints |

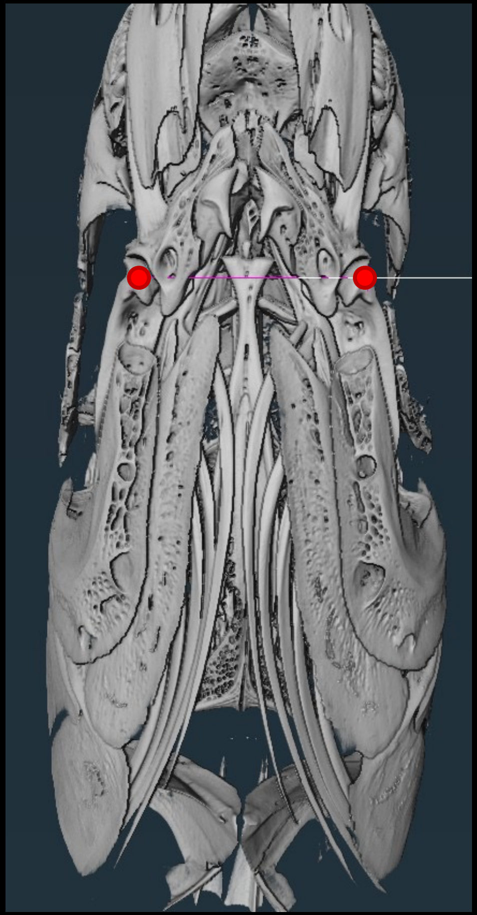

Ventral View

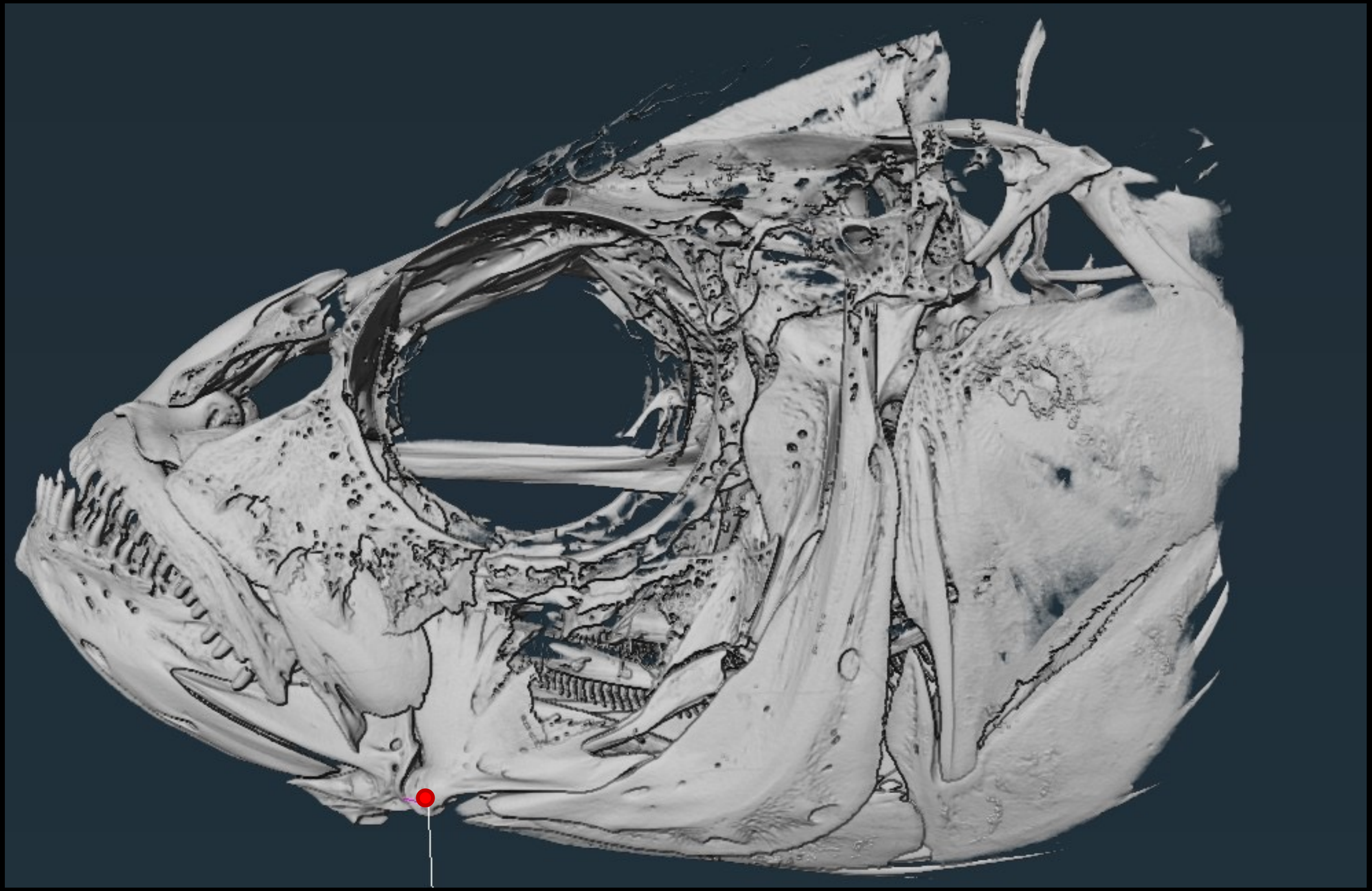

Lateral View

| | |
| --- | --- |
| Premaxillary Dentigerous Arm Length | Linear distance from the center of the base of the first tooth row to the posterior end of the premaxillary dentigerous arm (i.e., this measurement does not follow the curve of the arm) |

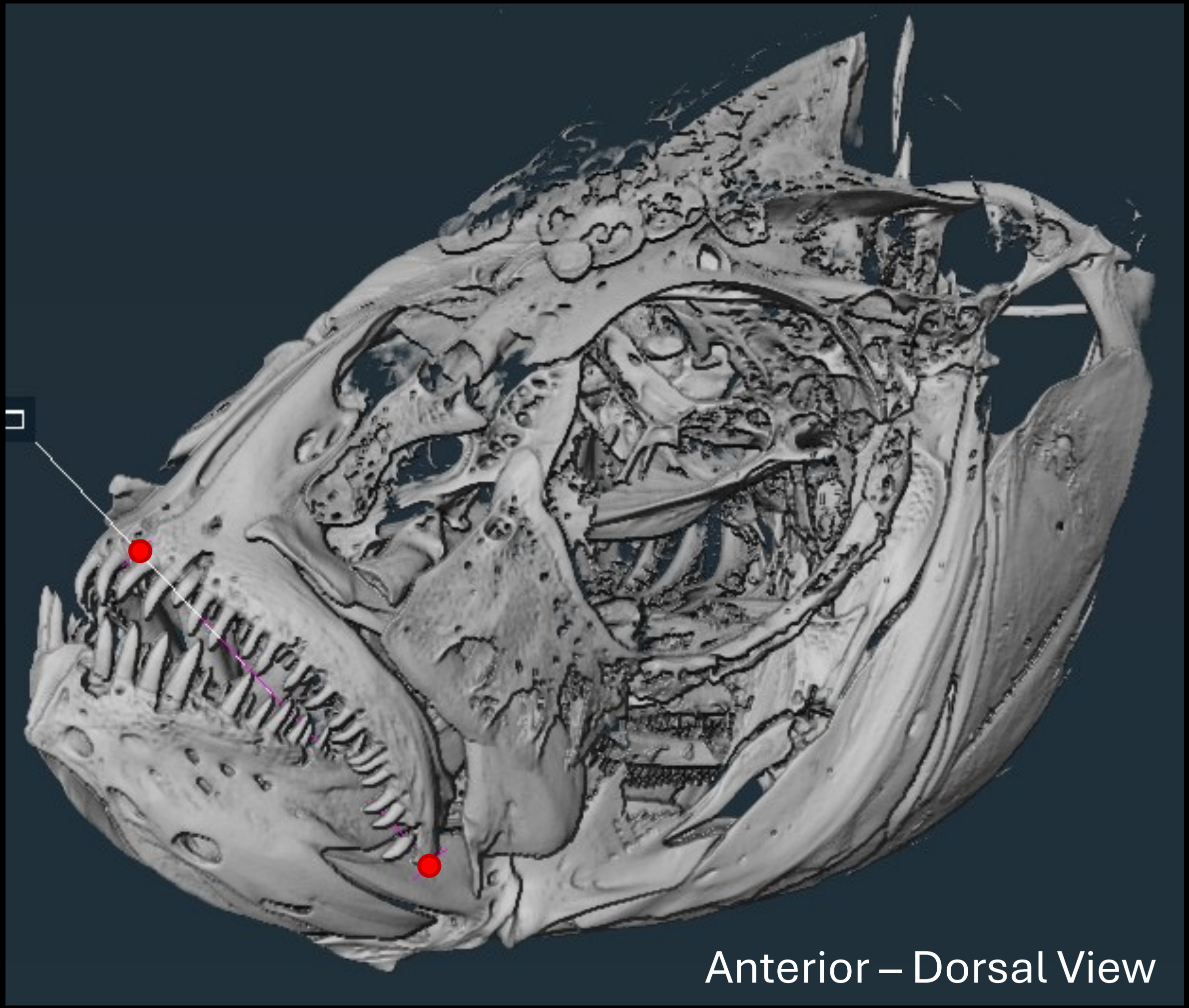

Anterior – Dorsal View

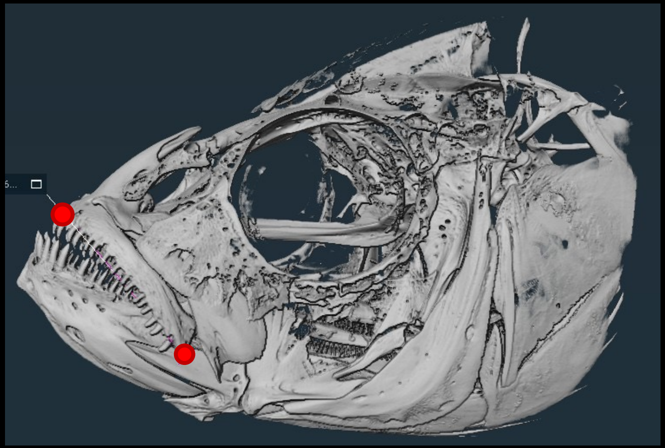


Lateral View

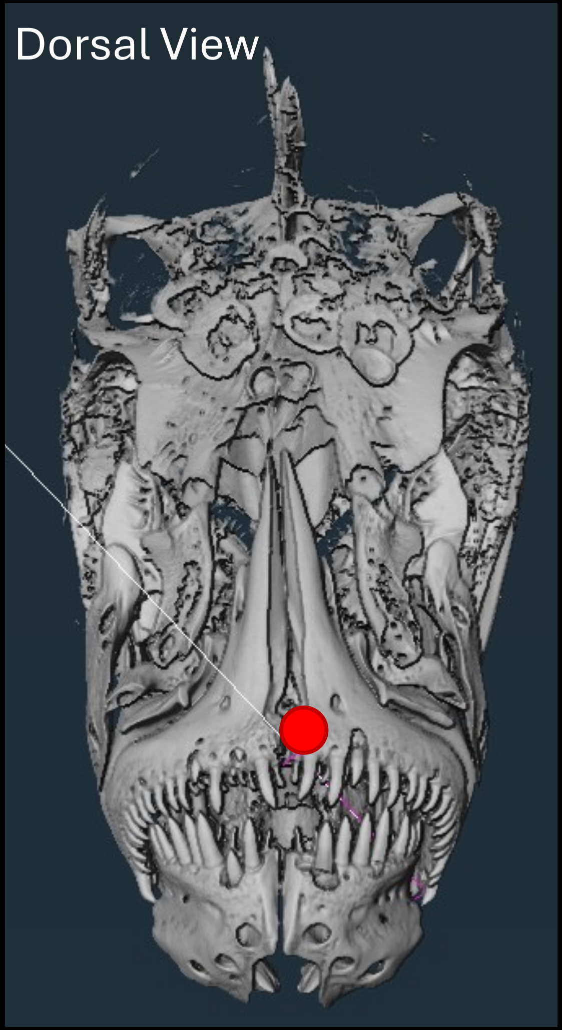

Dorsal View

| | |
|---|---|
| Premaxillary Ascending Process Length | Linear distance from the center of the base of the first tooth row to the dorso-posterior tip of the premaxillary ascending process |

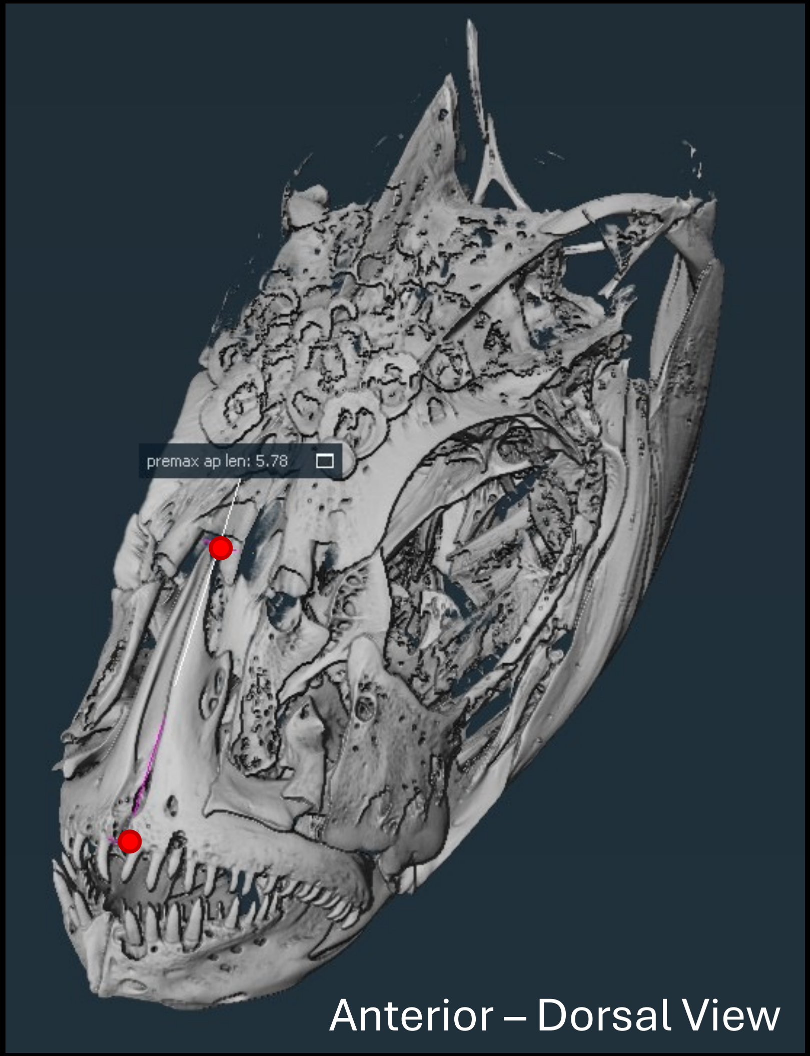


Anterior – Dorsal View

| Oral Cavity Length -- HRL | Distance from the anterior tip of the premaxilla to the anterior edge of the upper pharyngeal jaws (2nd pharyngobranchial), parallel to the horizontal reference line representing the total space that food can occupy without being processed by pharyngeal jaws. Measured on specimens, but referenced photographs in NT; measured using orthoslices in LV. |
| --- | --- |

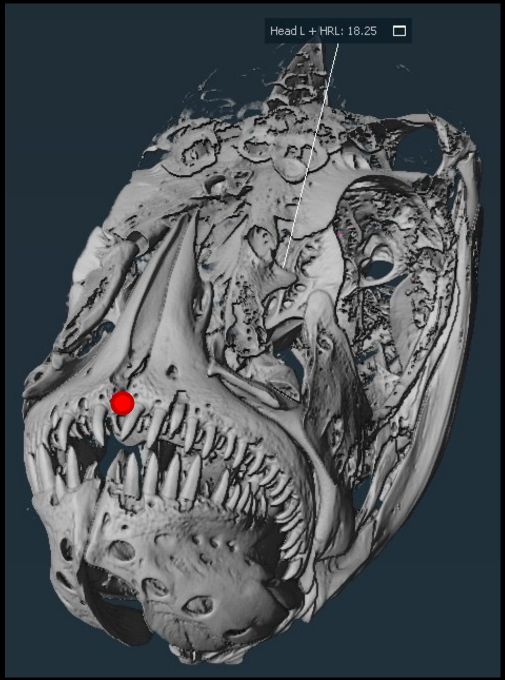


Anterior – Dorsal View

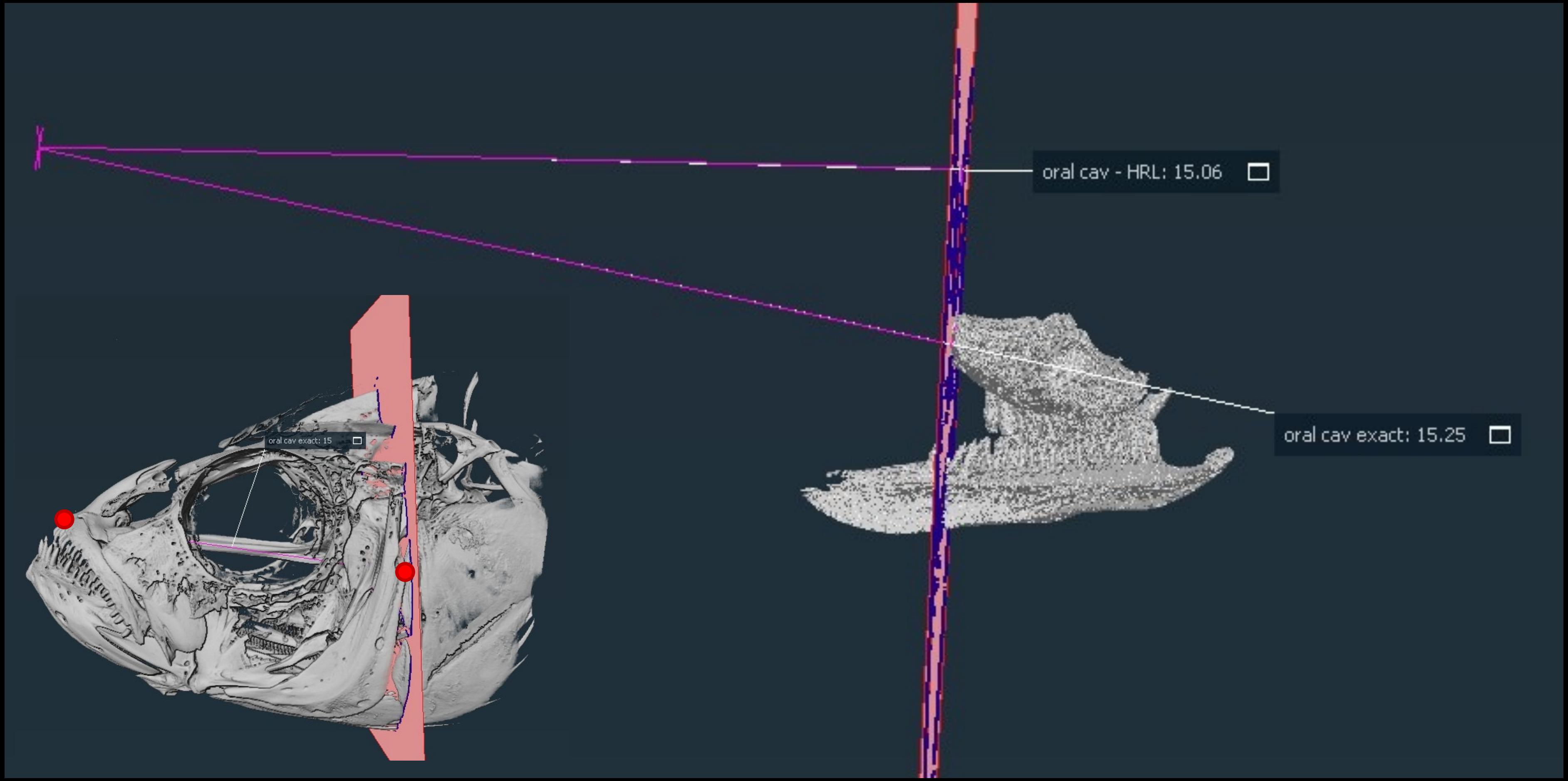


Lateral View

| | |
|---|---|
| Horizontal Position of Lower Jaw Joint | Anterior-posterior distance of the articular-quadrate joint to the vertical reference line where joints in front of or behind the vertical reference line are given positive or negative values, respectively. Measured from photographs in NT; measured using orthoslices in LV. |

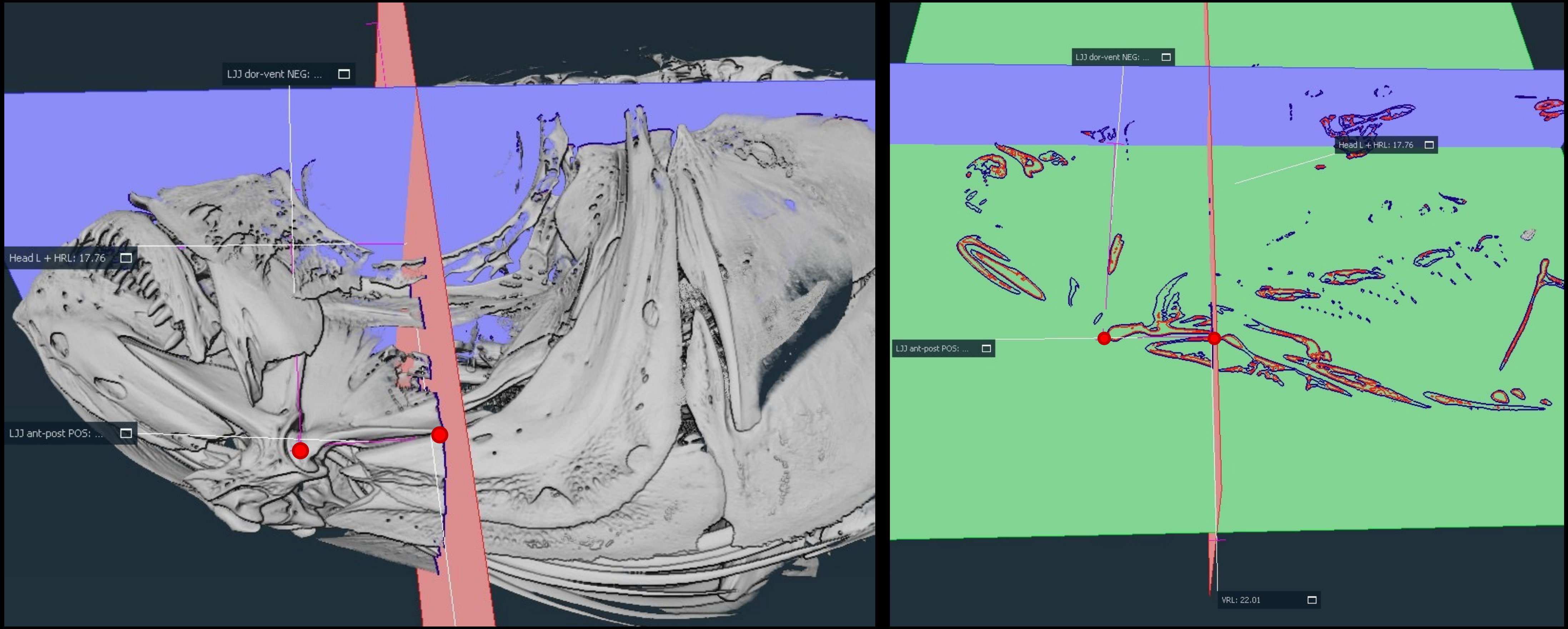


Lateral – Ventral View

| | |
|---|---|
| Vertical Position of Lower Jaw Joint | Dorsal-ventral distance of the articular-quadrate joint to the horizontal reference line where joints in above or below the horizontal reference line are given positive or negative values, respectively. Measured from photographs in NT; measured using orthoslices in LV. |

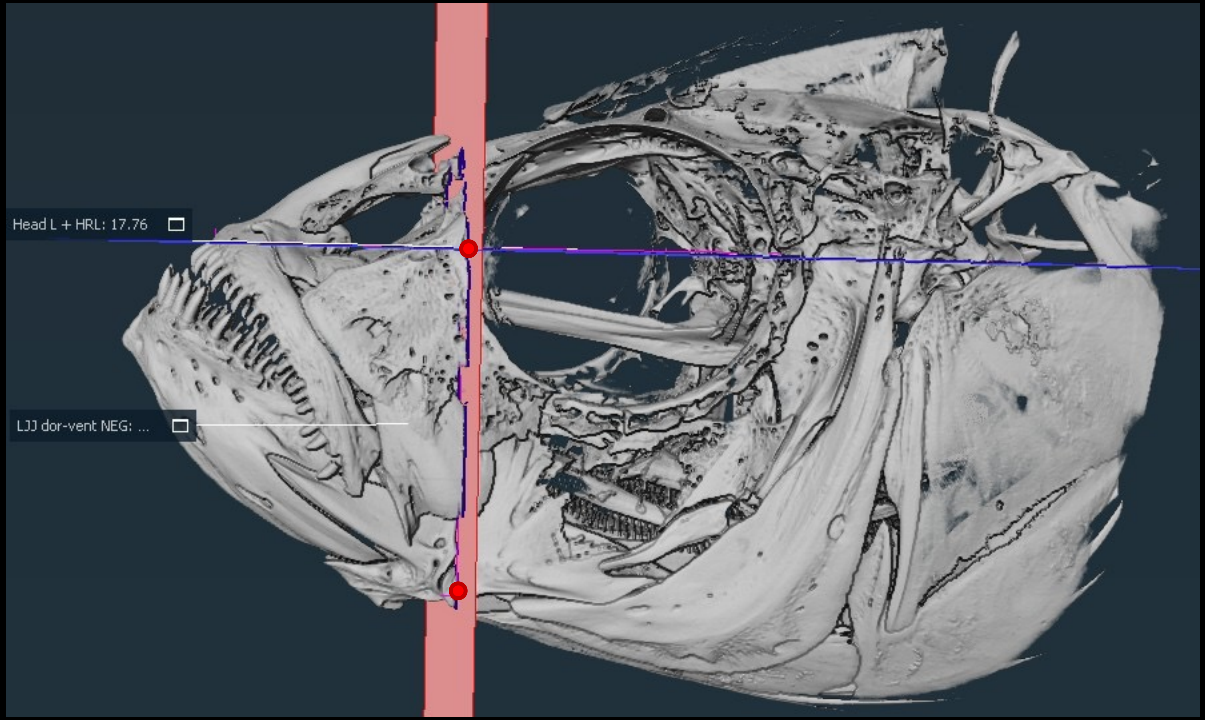


Lateral View

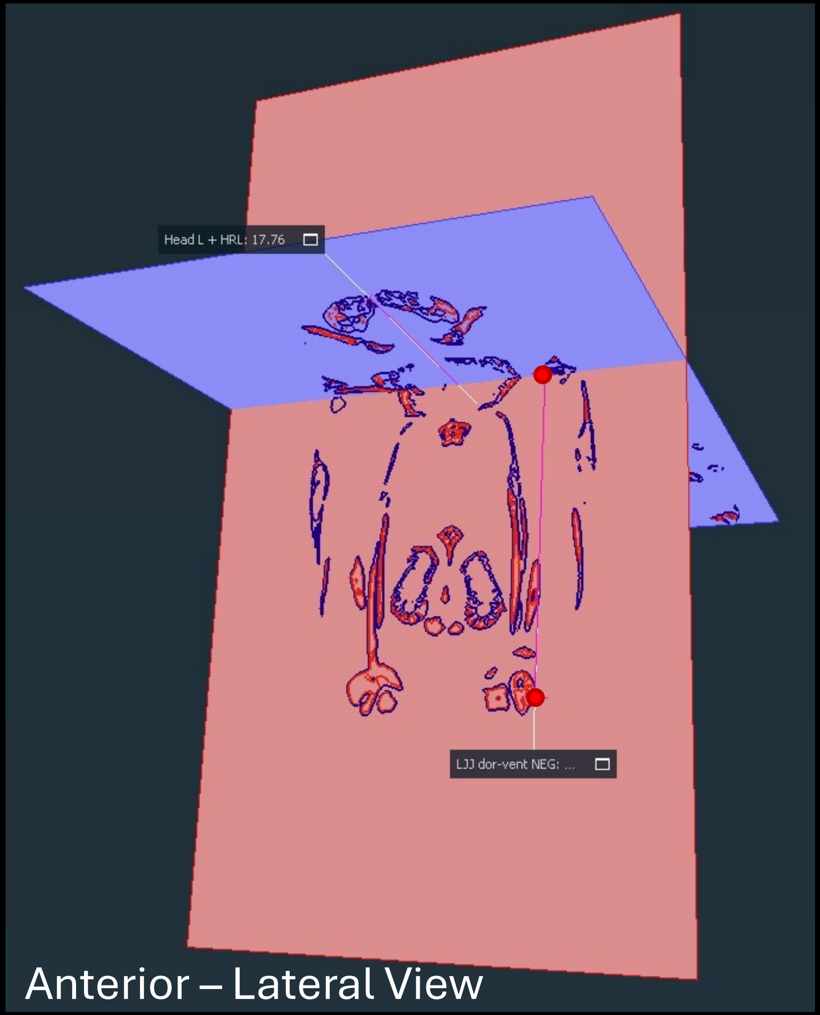


Anterior – Lateral View

| | |
|---|---|
| Horizontal Position of Maxilla-Nasal Joint | Anterior-posterior distance of the maxilla-nasal joint to the vertical reference line where joints in front of or behind the vertical reference line are given positive or negative values, respectively. Measured from photographs in NT; measured using orthoslices in LV. |

Note – the anterior point is in the space between the maxilla and the nasal, not on either bone directly

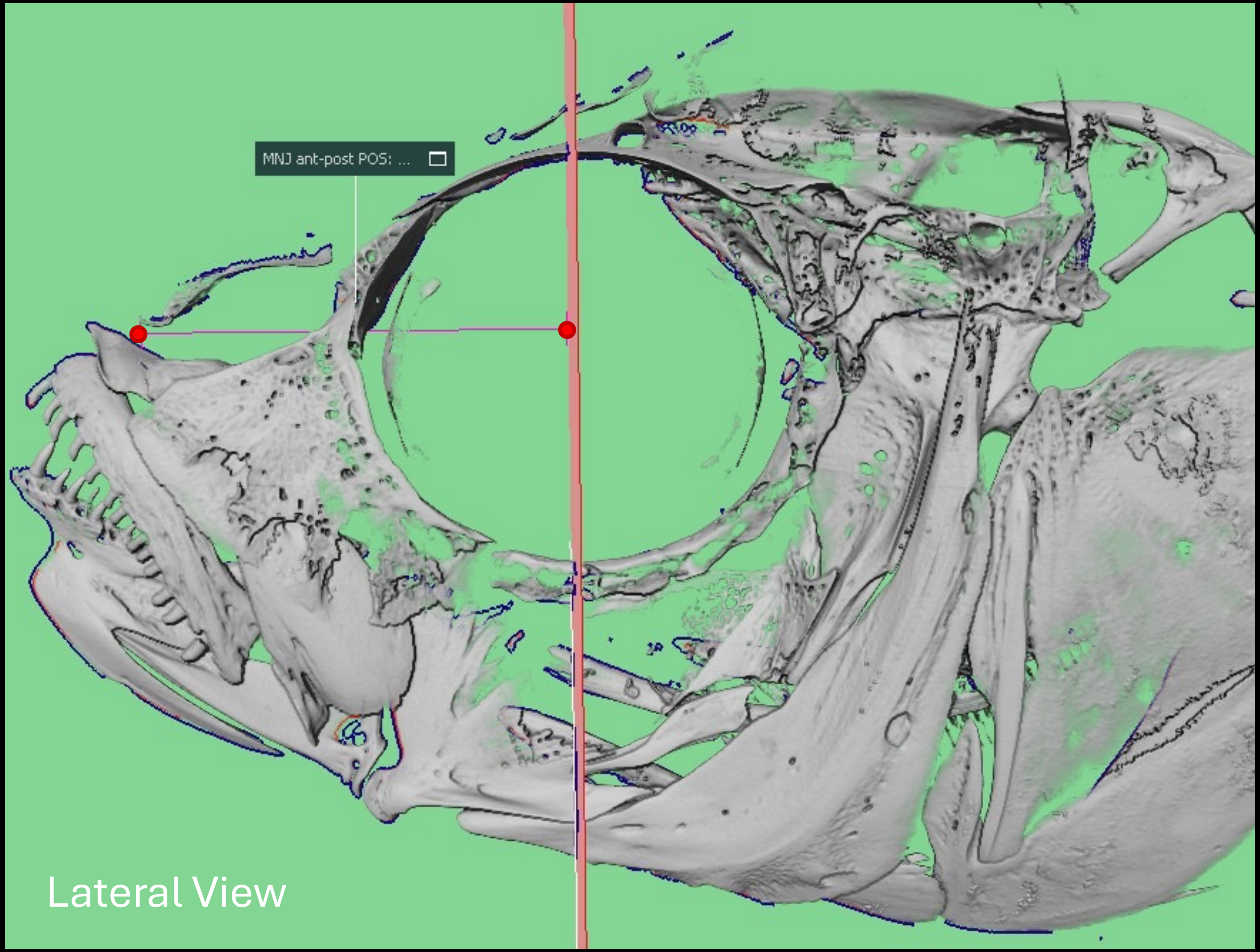

| | |
| --- | --- |
| Vertical Position of Maxilla-Nasal Joint | Dorsal-ventral distance of the maxilla-nasal joint to the horizontal reference line where joints in above or below the horizontal reference line are given positive or negative values, respectively. Measured from photographs in NT; measured using orthoslices in LV. |

Note – the anterior point is in the space between the maxilla and the nasal, not on either bone directly

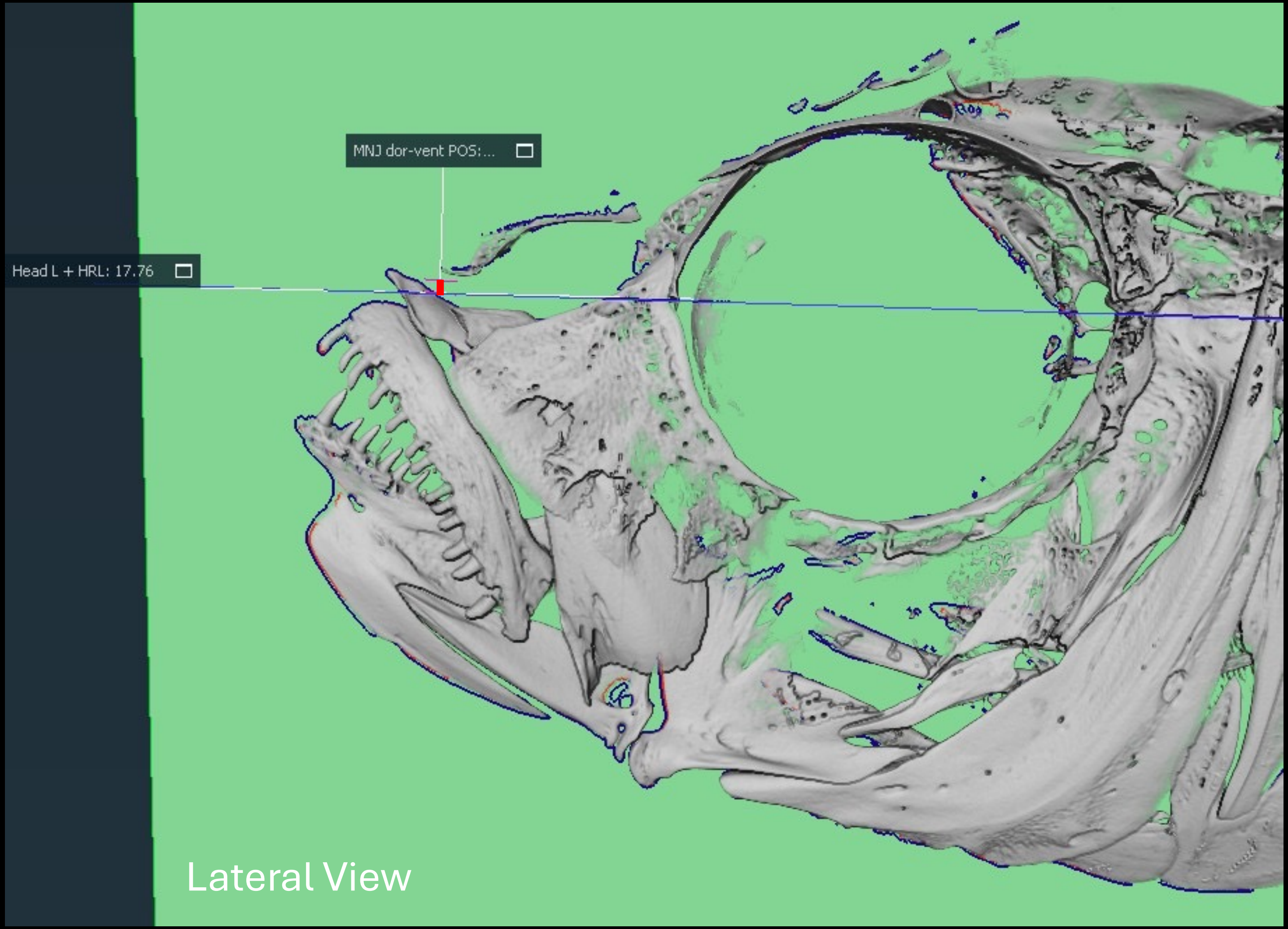

| | |
|---|---|
| Fixed Four-Bar Link (A) | Distance from where the nasal attaches to the neurocranium to the articular-quadrate joint; used to calculate kinesis. Measured using orthoslices in LV.<br><br>Kinesis -- Calculated according to procedures in Buress et al. 2020 (Evolution) describing the amount of shape change in the oral four-bar linkage following a fixed rotation of the mandible (Martinez et al., 2018) |

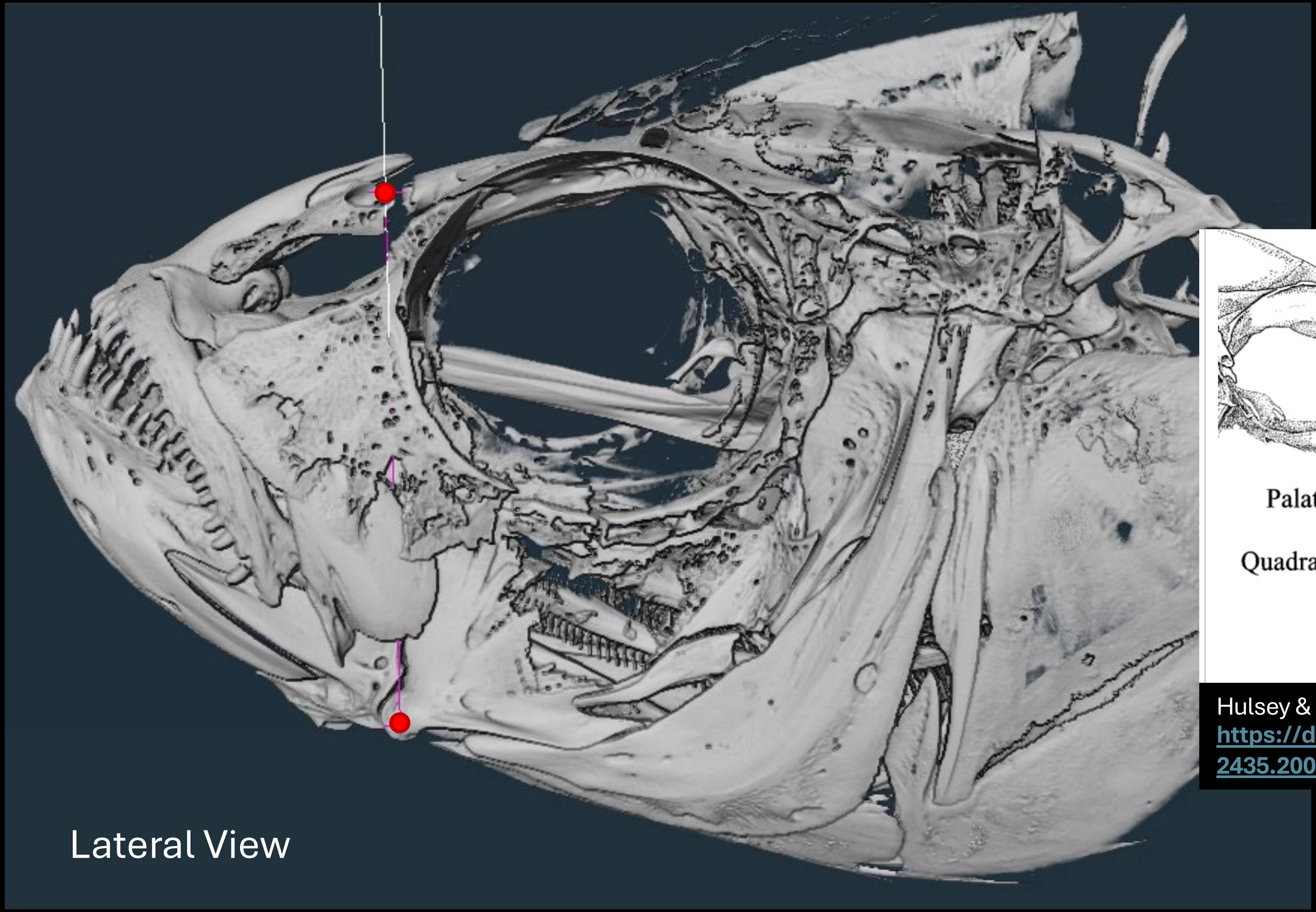



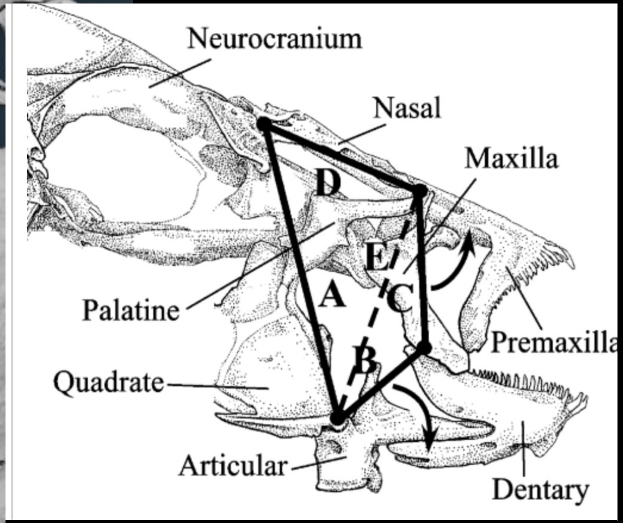



Hulsey & de León, 2005; Functional Ecology -- **https://doi.org/10.1111/j.1365-2435.2005.00987.x**

| | |
| --- | --- |
| Nasal Four-Bar Link (D) | Distance from where the nasal attaches to the neurocranium to the articulation point of the nasal on the maxilla; used to calculate kinesis. Measured using orthoslices in LV.<br><br>Kinesis -- Calculated according to procedures in Buress et al. 2020 (Evolution) describing the amount of shape change in the oral four-bar linkage following a fixed rotation of the mandible (Martinez et al., 2018) |

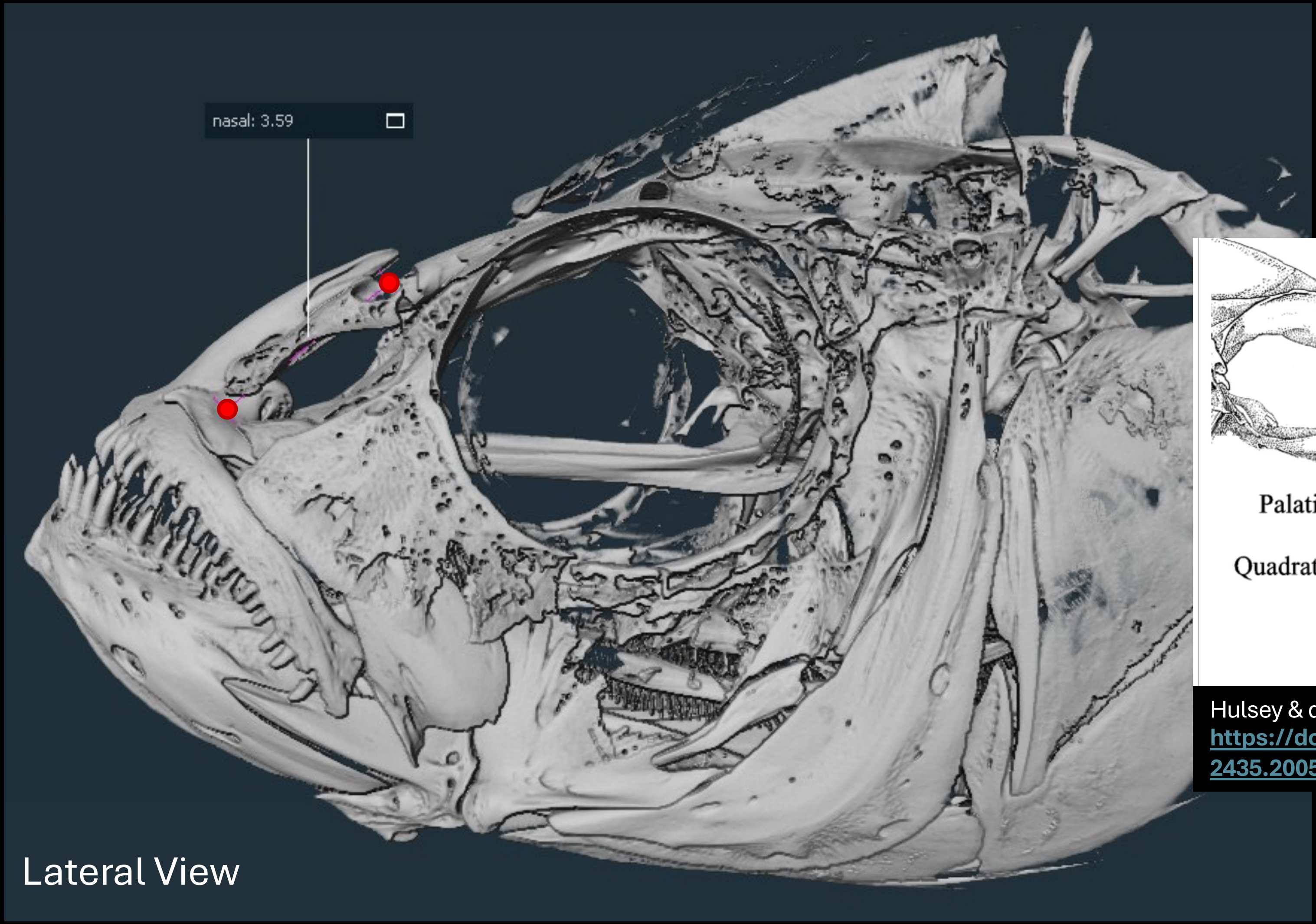


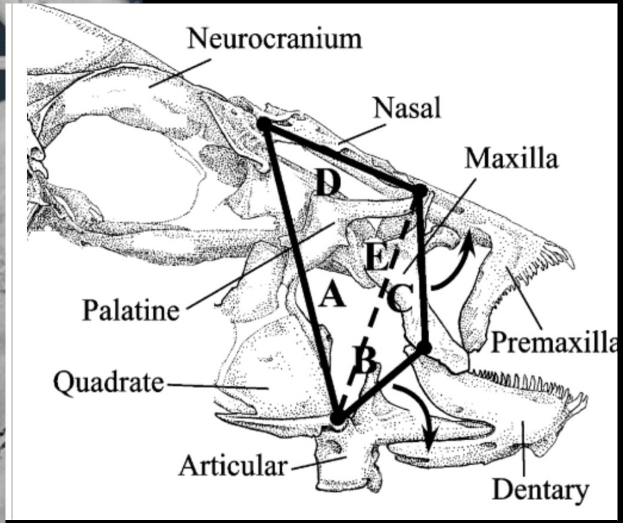


Hulsey & de León, 2005; Functional Ecology -- **https://doi.org/10.1111/j.1365-2435.2005.00987.x**

| | |
| --- | --- |
| Maxilla Four-Bar Link (C) | Distance between the articulation point of the nasal on the maxilla and the maxillary attachment site of the ligament between the maxilla and dentary; used to calculate kinesis. Measured using orthoslices in LV.<br><br>Kinesis -- Calculated according to procedures in Buress et al. 2020 (Evolution) describing the amount of shape change in the oral four-bar linkage following a fixed rotation of the mandible (Martinez et al., 2018) |

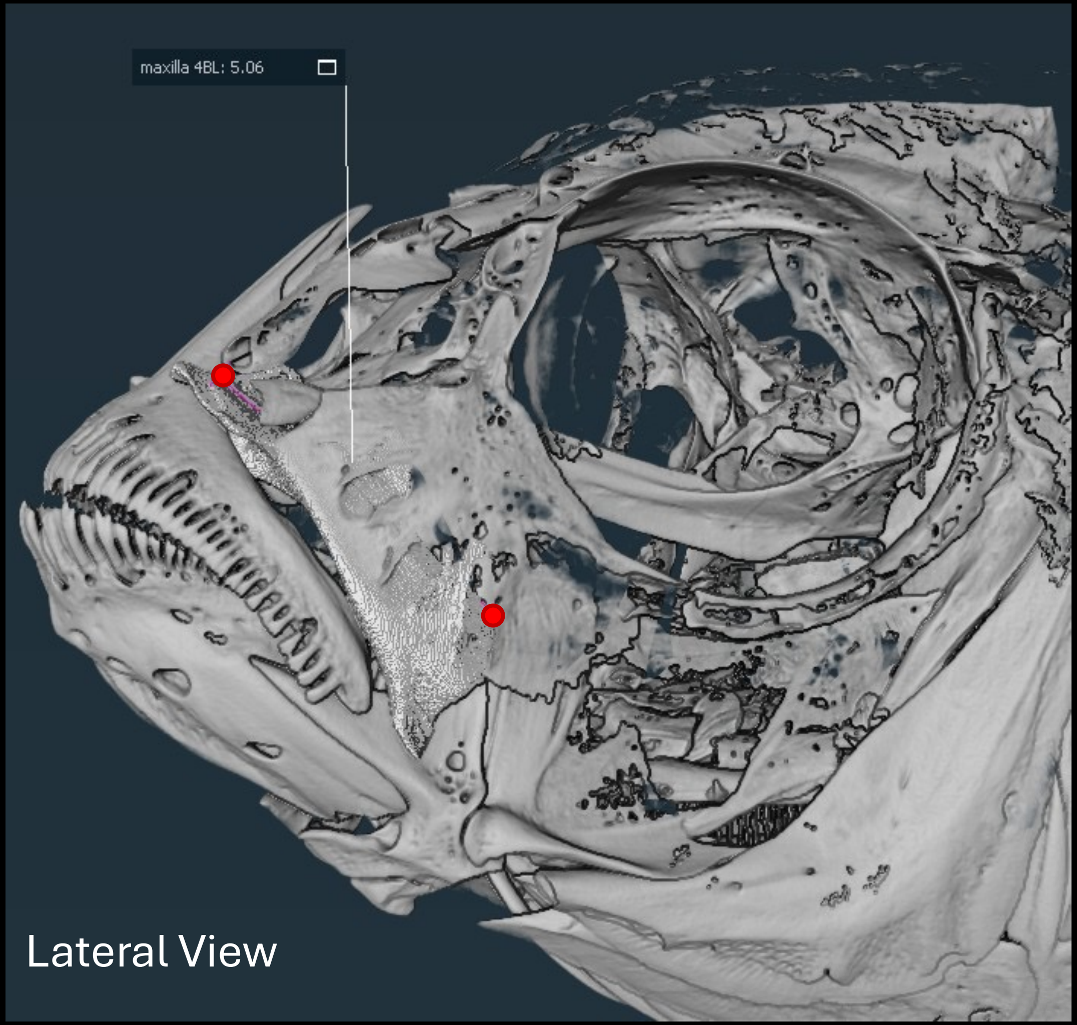


Lateral View

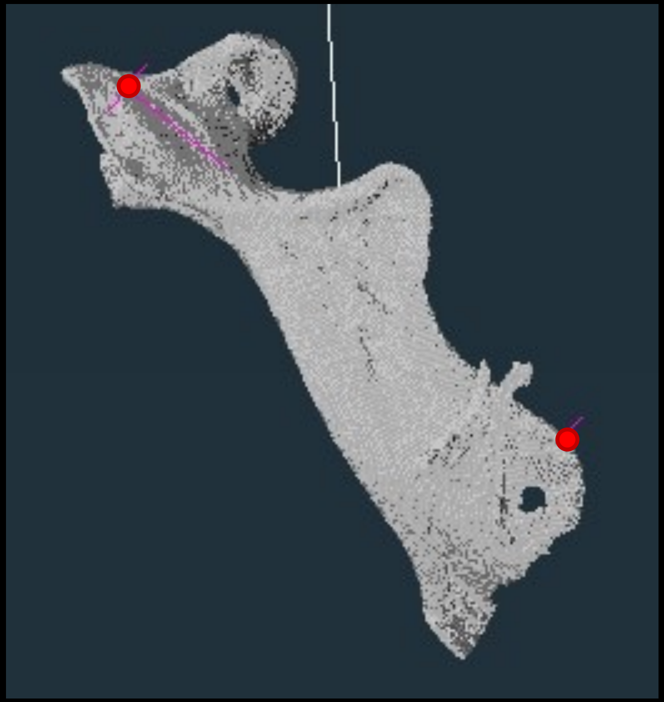

Posterior – Lateral Views

Hulsey & de León, 2005; Functional Ecology -- **https://doi.org/10.1111/j.1365-2435.2005.00987.x**

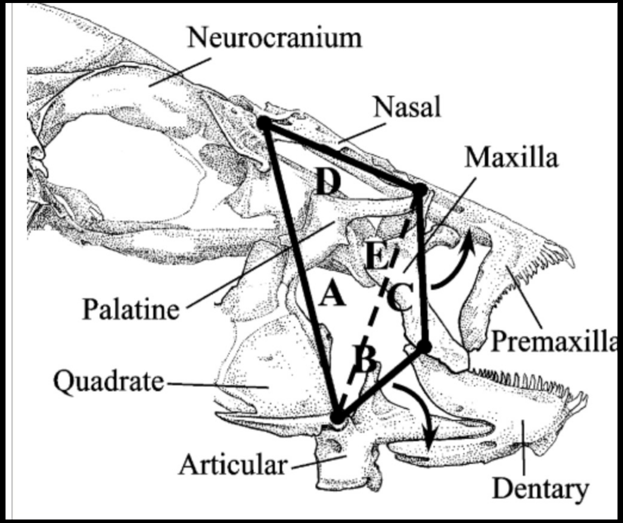


Note – the dorsal point is in the space between the maxilla and the nasal, not on either bone directly

| Jaw Four-Bar Link (B) | Distance from the articular-quadrate joint to the maxillary attachment site of the ligament between the maxilla and dentary; used to calculate kinesis. Measured using orthoslices in LV.<br><br>Kinesis -- Calculated according to procedures in Buress et al. 2020 (Evolution) describing the amount of shape change in the oral four-bar linkage following a fixed rotation of the mandible (Martinez et al., 2018) |
| --- | --- |

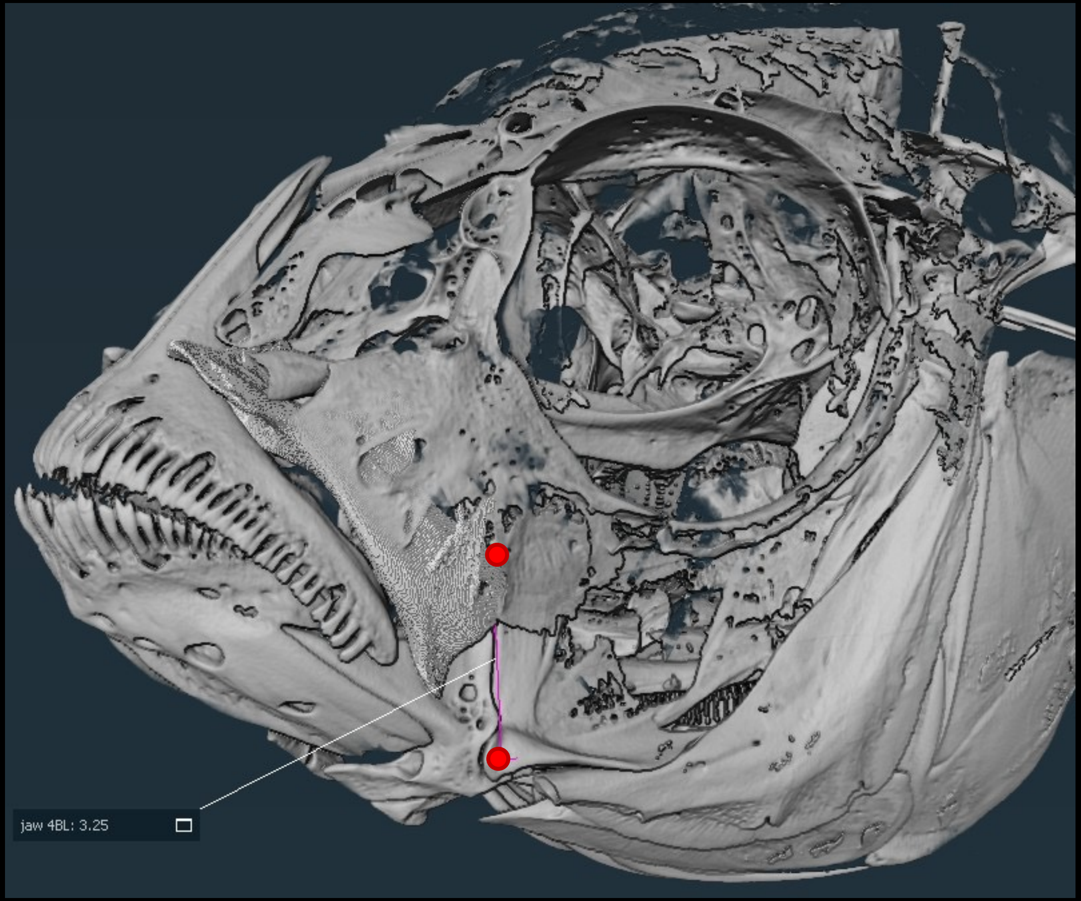


Anterior – Lateral View

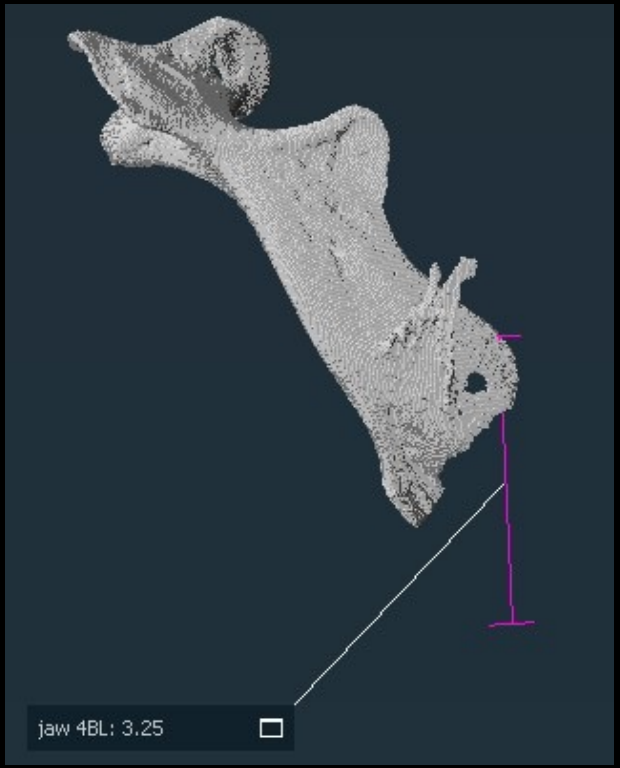


Posterior – Lateral View

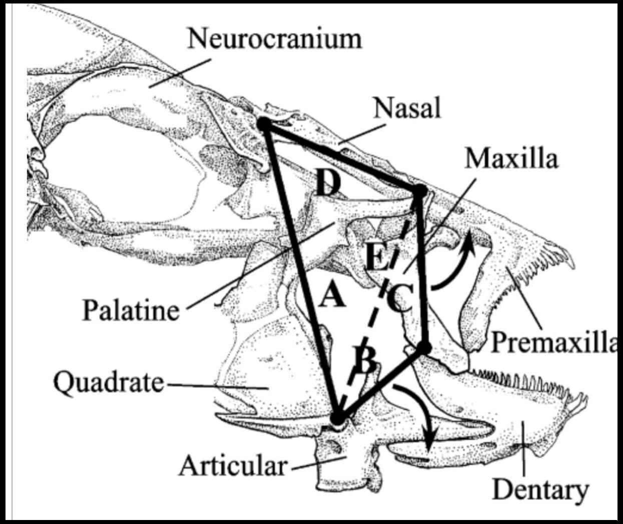


Hulsey & de León, 2005; Functional Ecology -- **https://doi.org/10.1111/j.1365-2435.2005.00987.x**

| | |
| --- | --- |
| Jaw Opening In-lever | Distance from the articular-quadrate joint to the midpoint of the attachment site of the interopercular-mandibular ligament on the articular bone (i.e., the back corner of the rectangular projection below the AQ joint). Used to calculate opening mechanical advantage -- (In-lever for Lower Jaw Opening) divided by (Lower Jaw Length). |

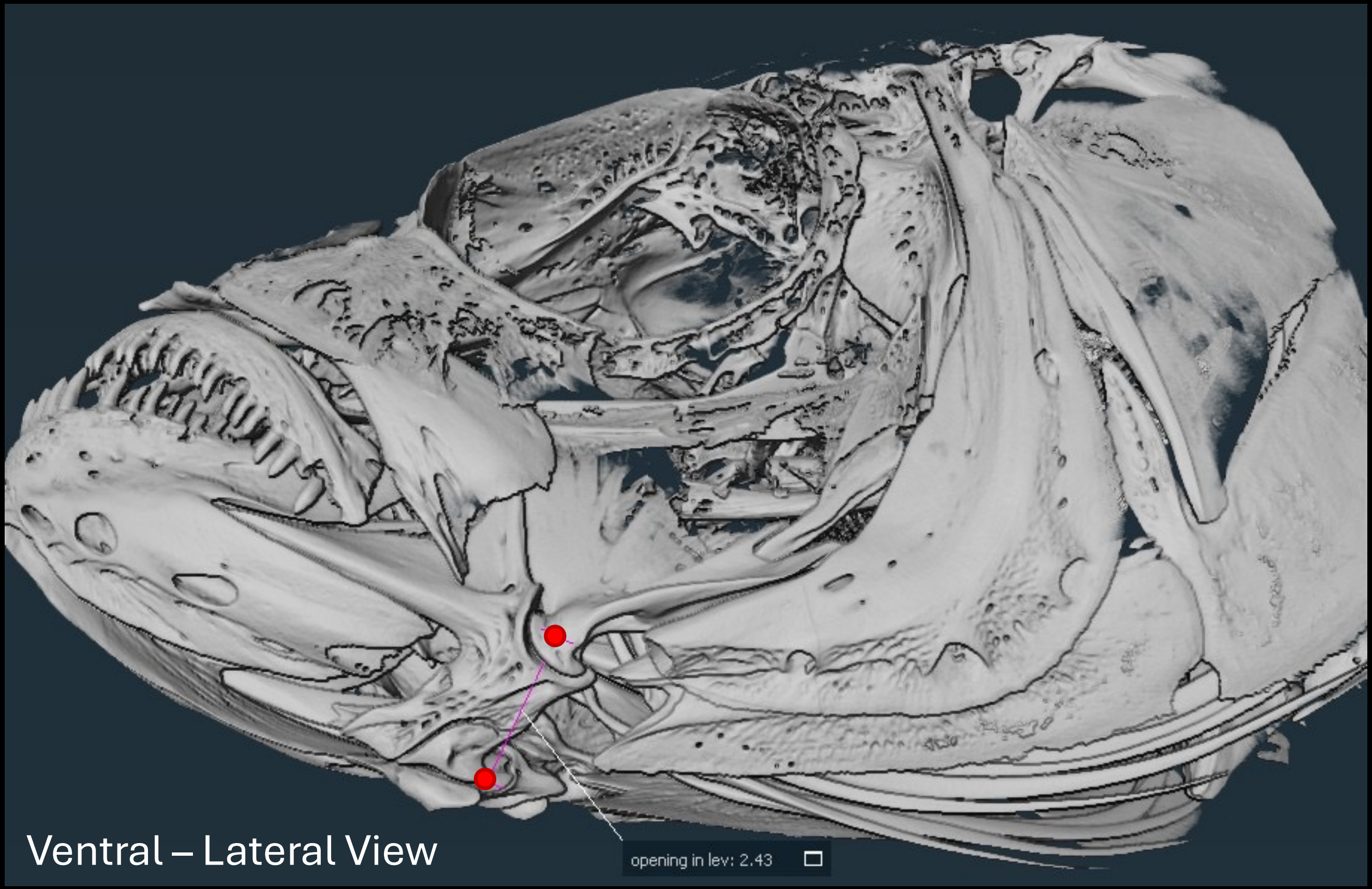

| | |
|---|---|
| Jaw Closing In-lever | Distance from the articular-quadrate joint to the dorsal most tip of the coronoid process of the articular (i.e., the dorsal point of the sharp tipped triangle protruding up from where the AQ joint is). Used to calculate closing mechanical advantage -- (In-lever for Lower Jaw Closing) divided by (Lower Jaw Length). |

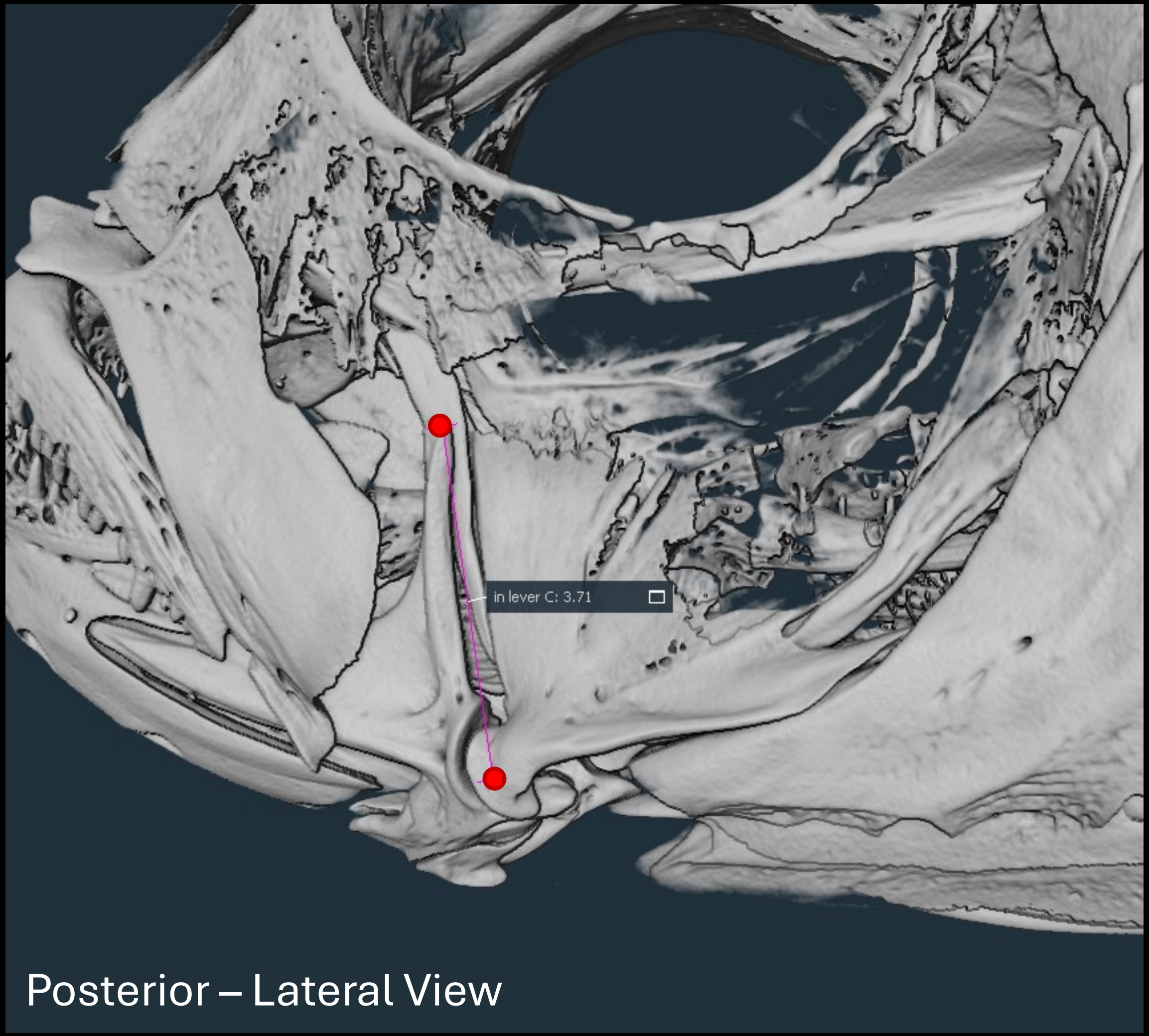


Posterior – Lateral View

| | |
|---|---|
| Lower Jaw Length | Distance from the articular-quadrate joint to the center of the anterior tip of the dentary, representing the lower jaw out lever distance |

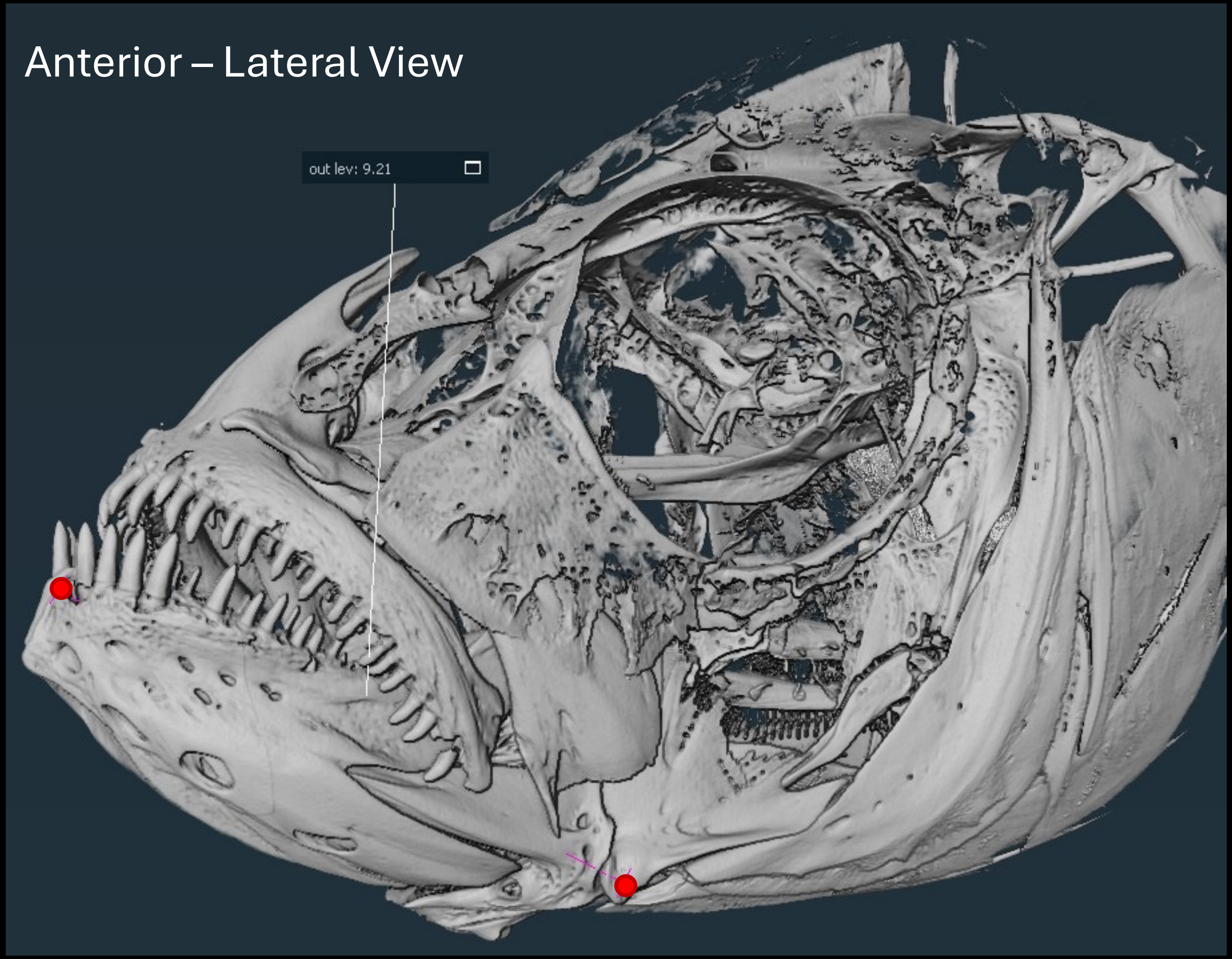

### Pharyngeal Jaws

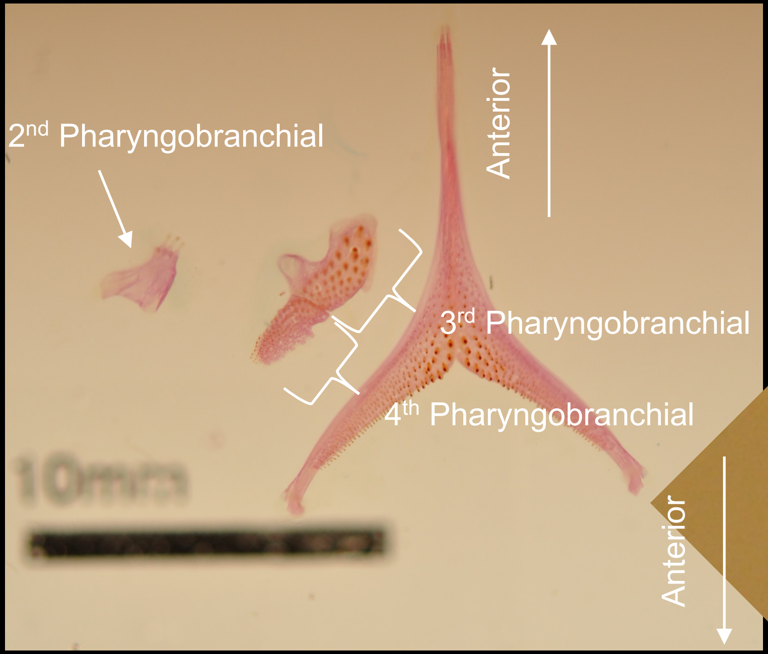


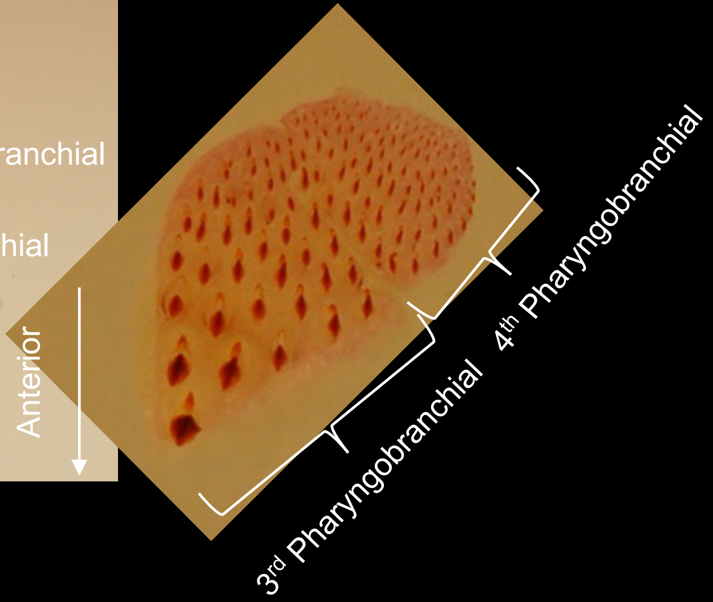


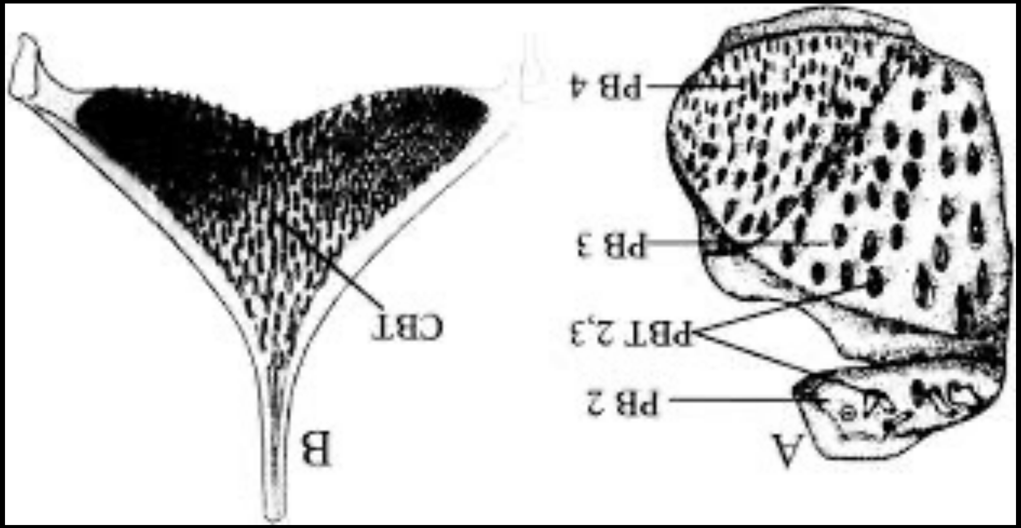


Vandewalle et al., 2000; Cybium: international journal of ichthyology -- **https://sfi-cybium.fr/sites/default/files/pdfs-cybium/03.vandewalle.pdf**

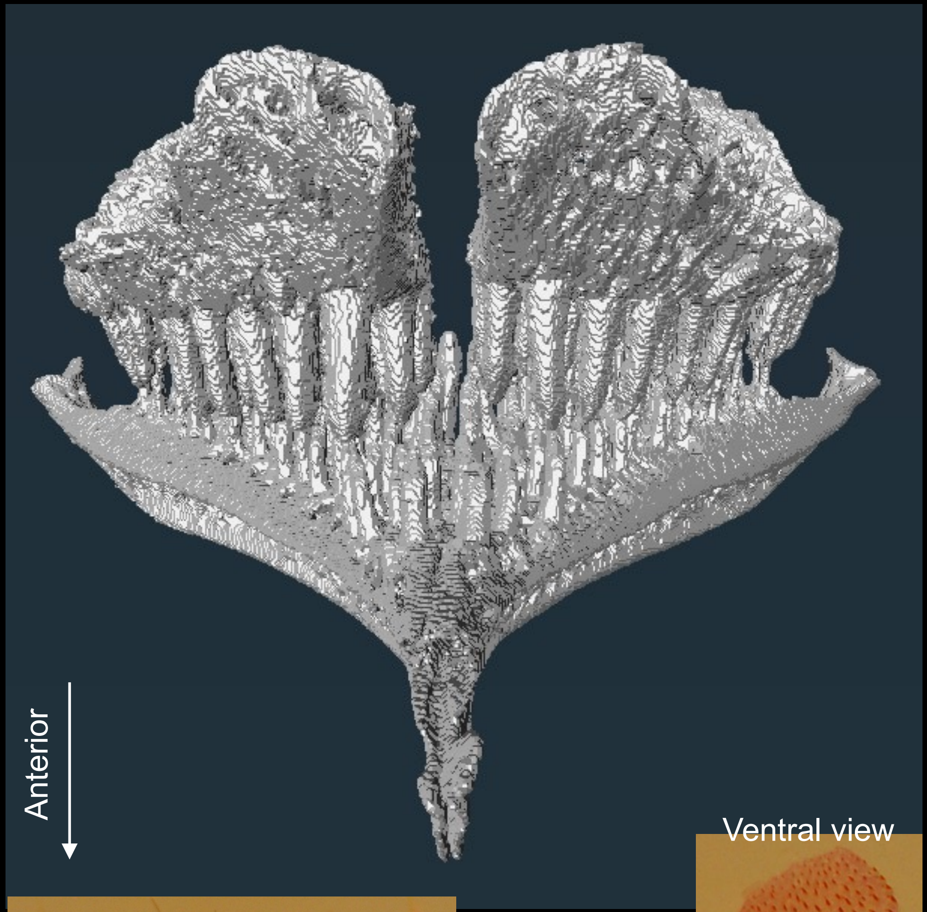


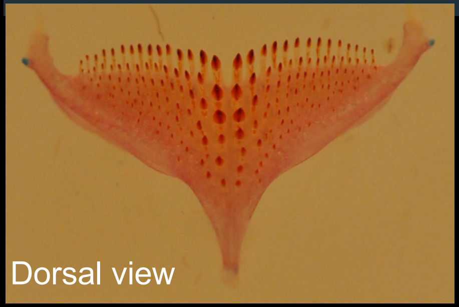


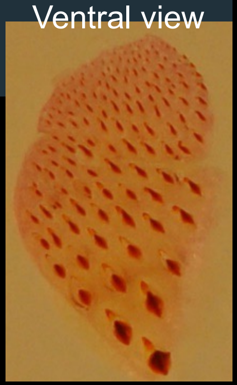


For measurements on C&S specimens, I usually start with bone positioned in the dorsal view with anterior pointed towards me

| | |
|---|---|
| Lower Pharyngeal Jaw Width | Distance between the posterior tips of the lateral processes on the fifth ceratobranchial bone.<br><br>In LV, two measurements were made to the interior and exterior edges of the lateral processes; LPJ_W_extPostProc was chosen as it was more comparable to NT measurements. |

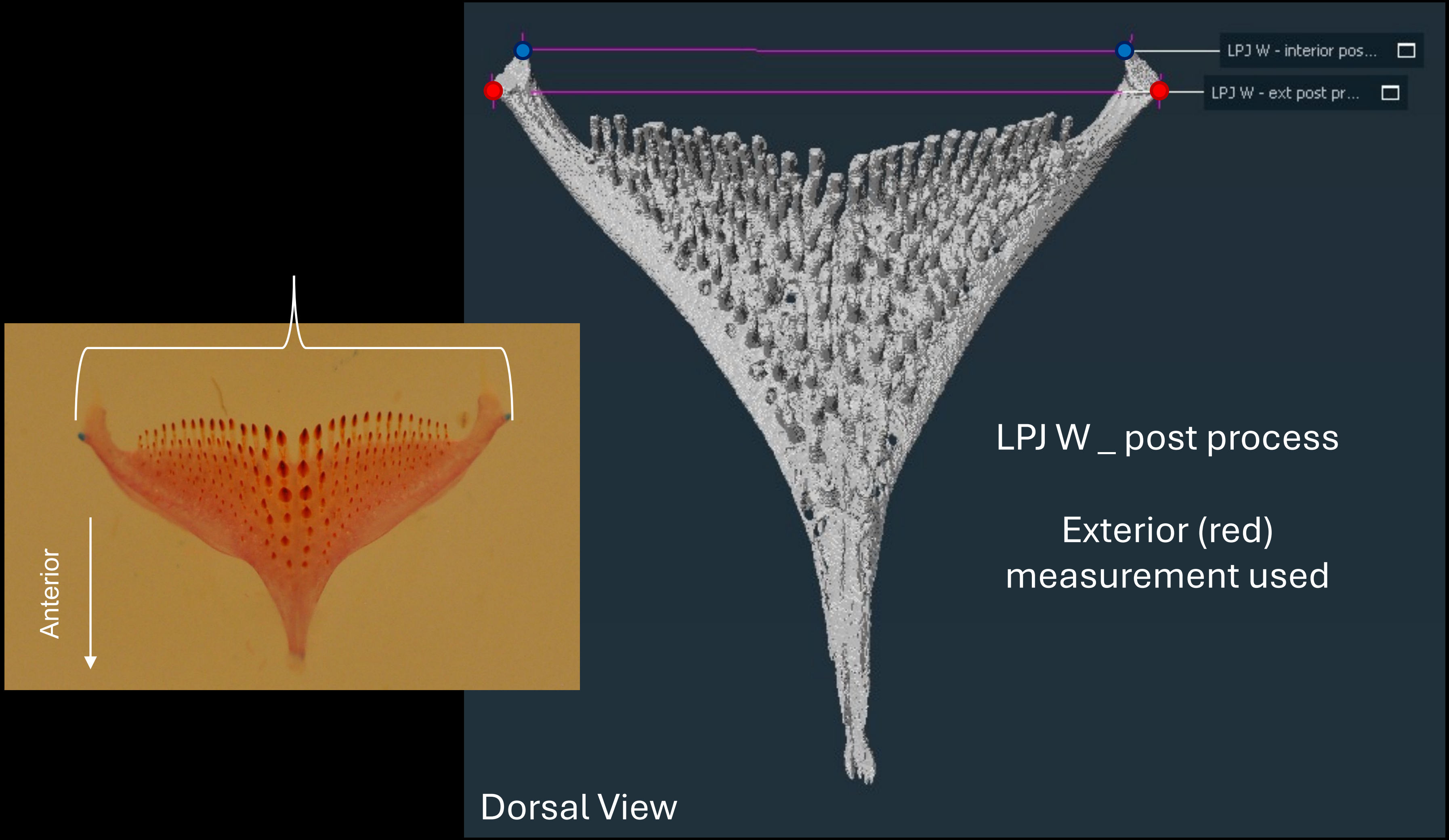

| | |
|---|---|
| Lower Pharyngeal Jaw Length | Distance between the anterior tip of the medial process and the center of the posterior process width measurement of the fifth ceratobranchial bone, drawn in line the sutured midline.<br><br>In LV, two lower pharyngeal jaw width measurements were made, thus two length measurements were made; LPJ_L_extPostProc was chosen as it was more comparable to NT measurements. |

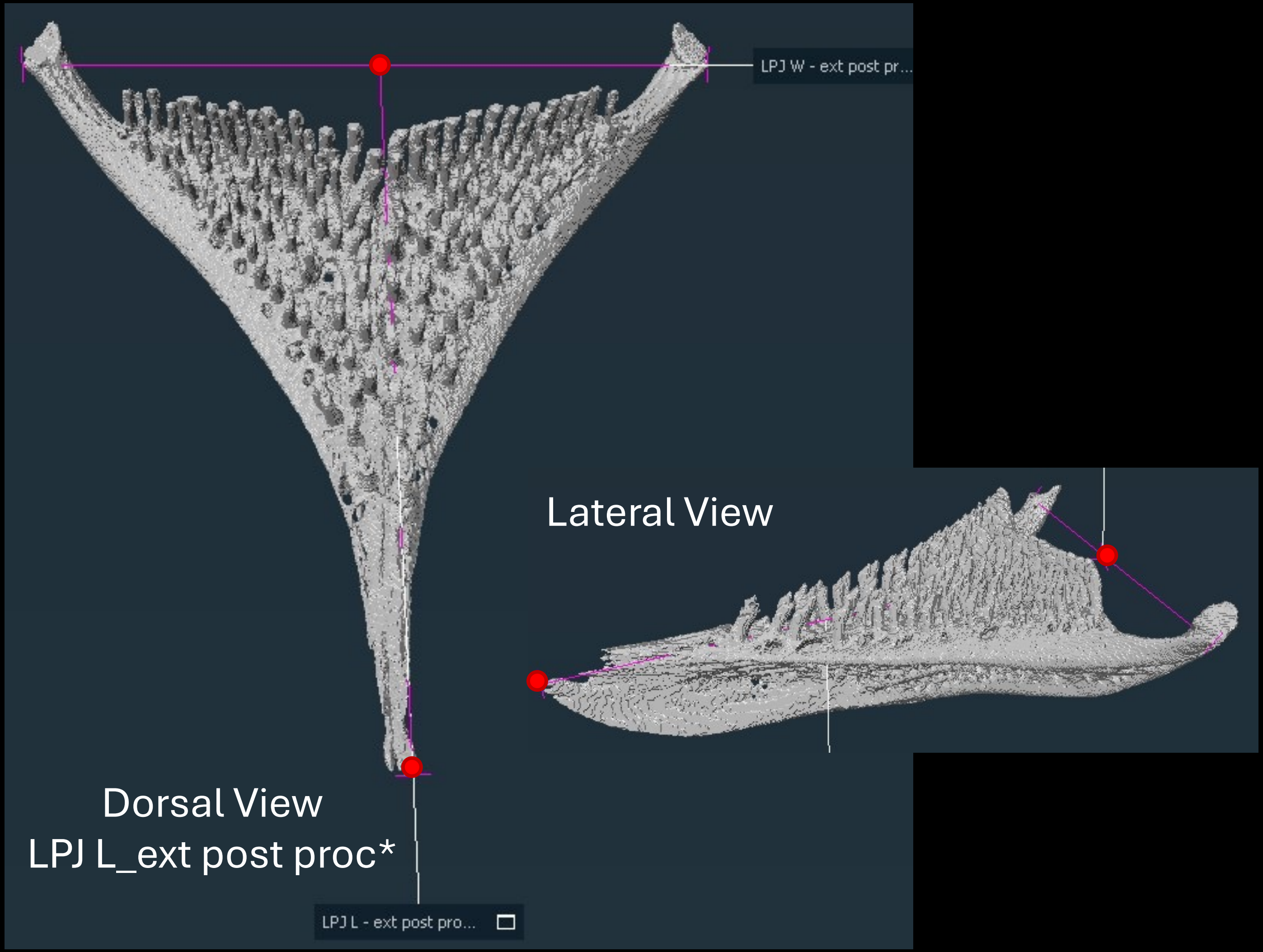



Dorsal View
LPJ L_ext post proc*

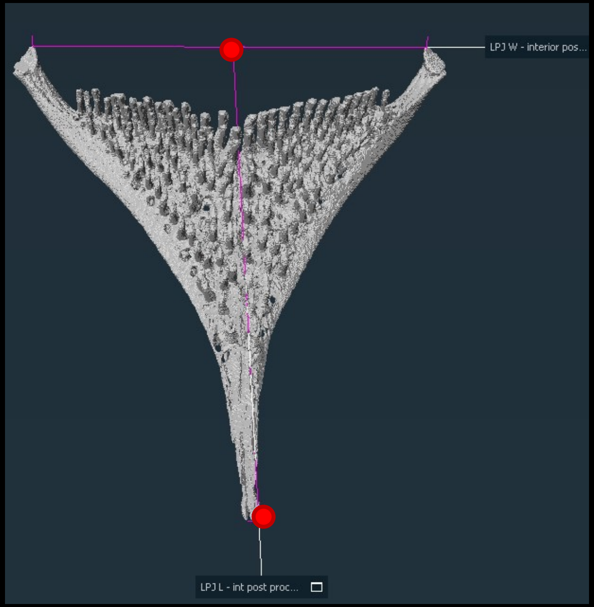



Dorsal View
LPJ L_int post proc

| | |
| --- | --- |
| Lower Pharyngeal Jaw Suture Length | Distance between the anterior and posterior tips of the medial process along the sutured midline on the fifth ceratobranchial bone |

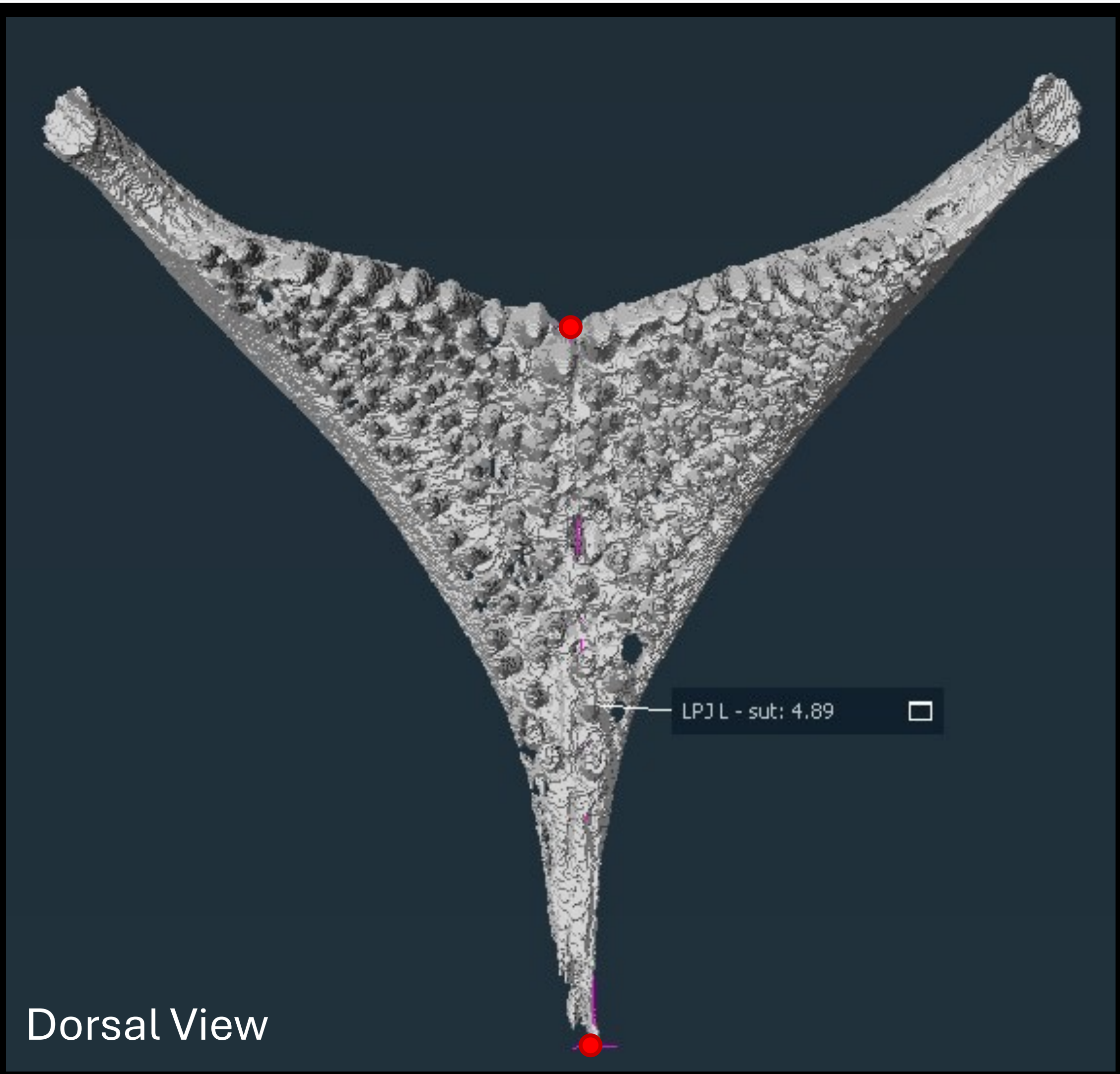

| | |
| --- | --- |
| Lower Pharyngeal Jaw Depth | Maximum dorsal-ventral axis of the posterior keel on the fifth ceratobranchial bone including teeth (i.e., perpendicular to the sutured midline of the fifth ceratobranchial bone). In LV, a second measurement was made to the middle of the posterior keel, but this was determined to be incomparable to NT. |

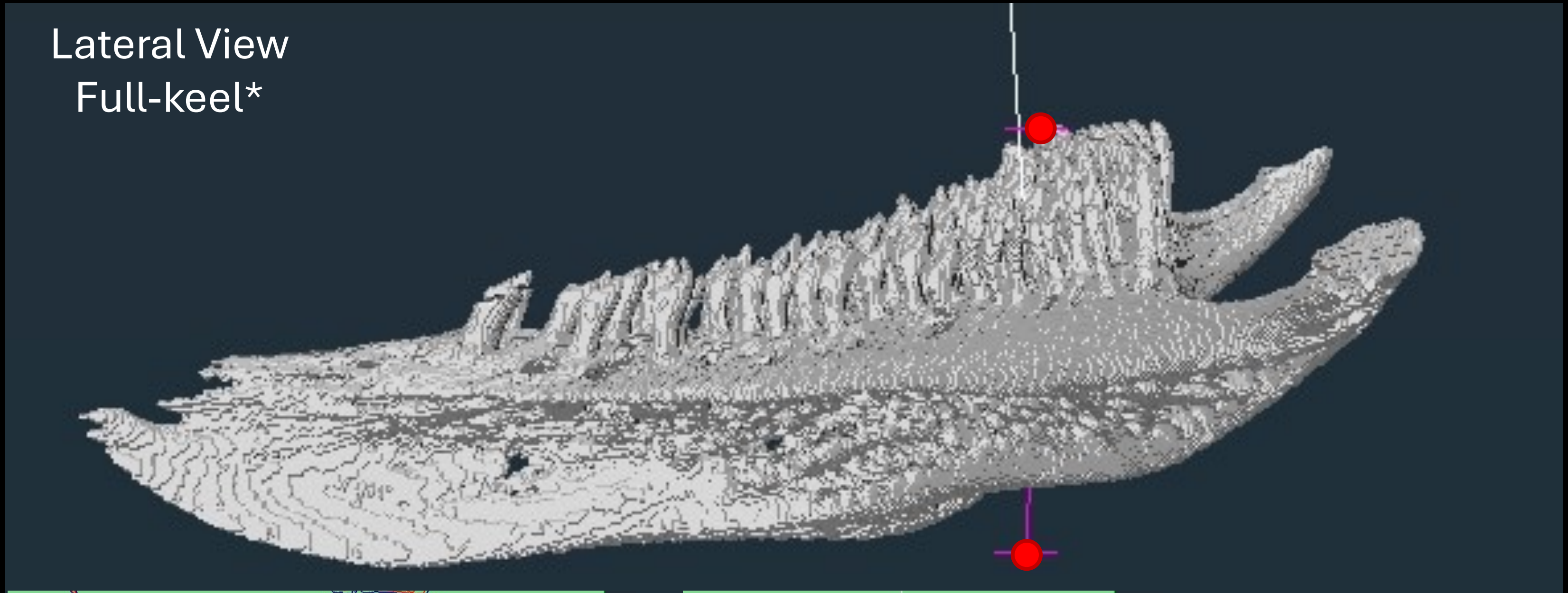


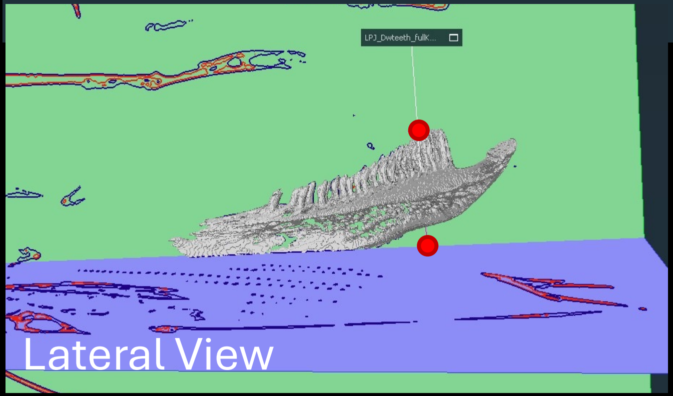


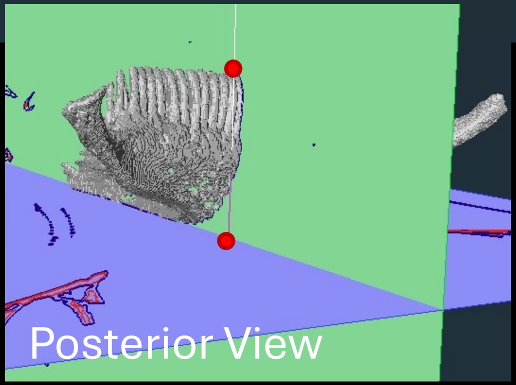


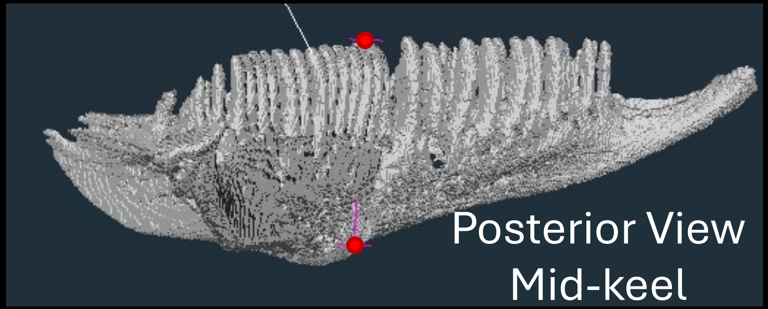

| | |
|---|---|
| Lower Pharyngeal Jaw Dentigerous Width | Maximum distance from the posterior sutured midline to the lateral margin of the fifth ceratobranchial bone |

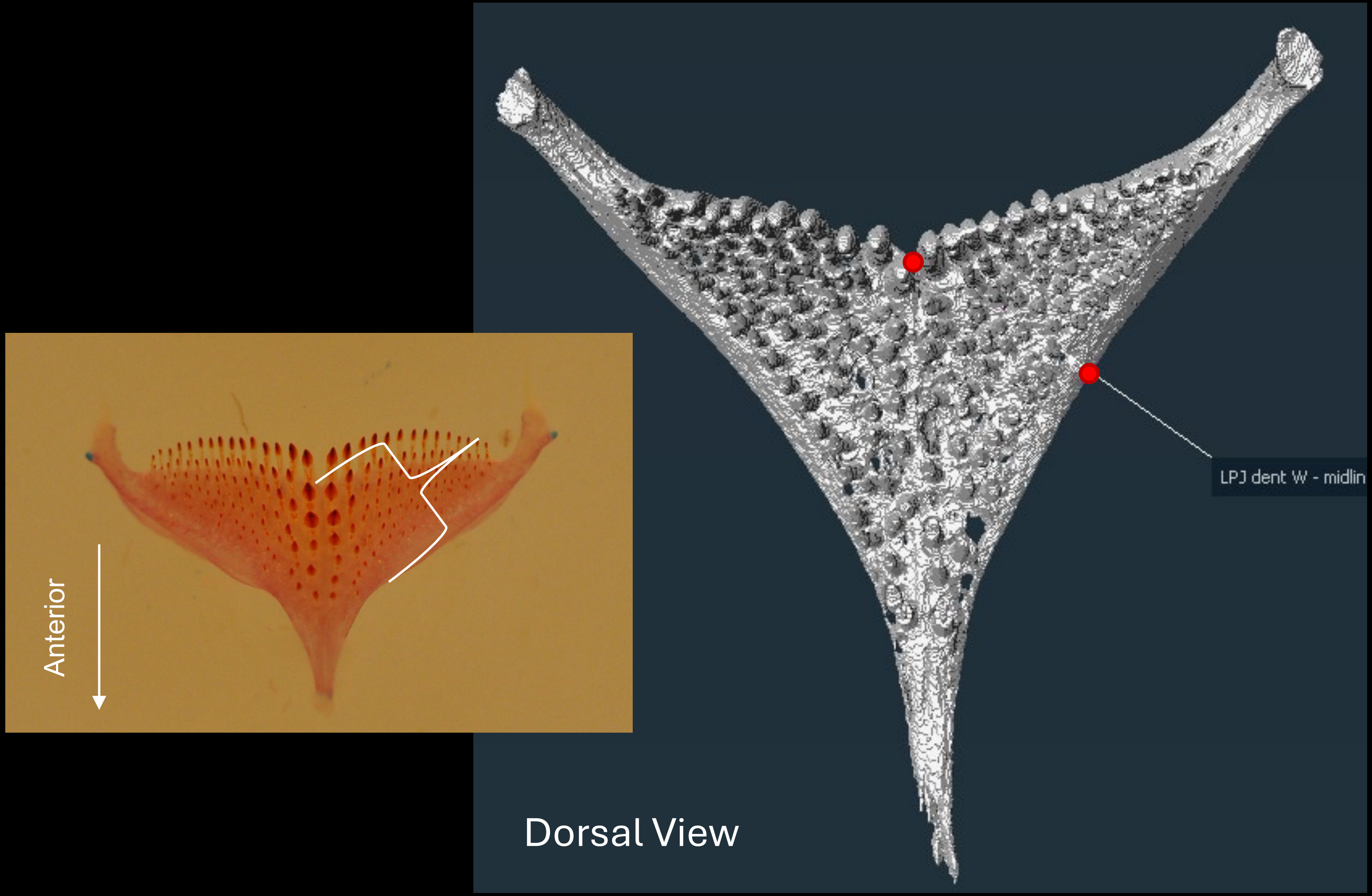



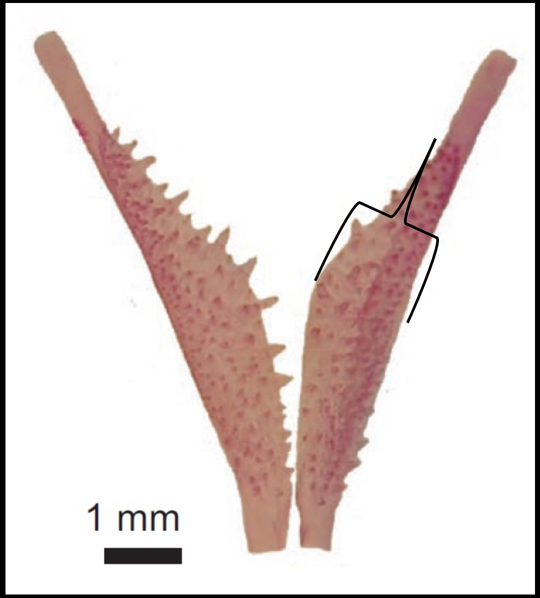



Equivalent measurement can be taken in fishes without modified pharyngeal jaws as done in Roberts-Hugghis et al., 2023

| | |
| --- | --- |
| Lower Pharyngeal Jaw LE4 Insertion Length | Lateral diameter of the insertion site of the muscular sling on the lateral process of the fifth ceratobranchial (i.e., drawn between the interior and posterior edges of the process) |

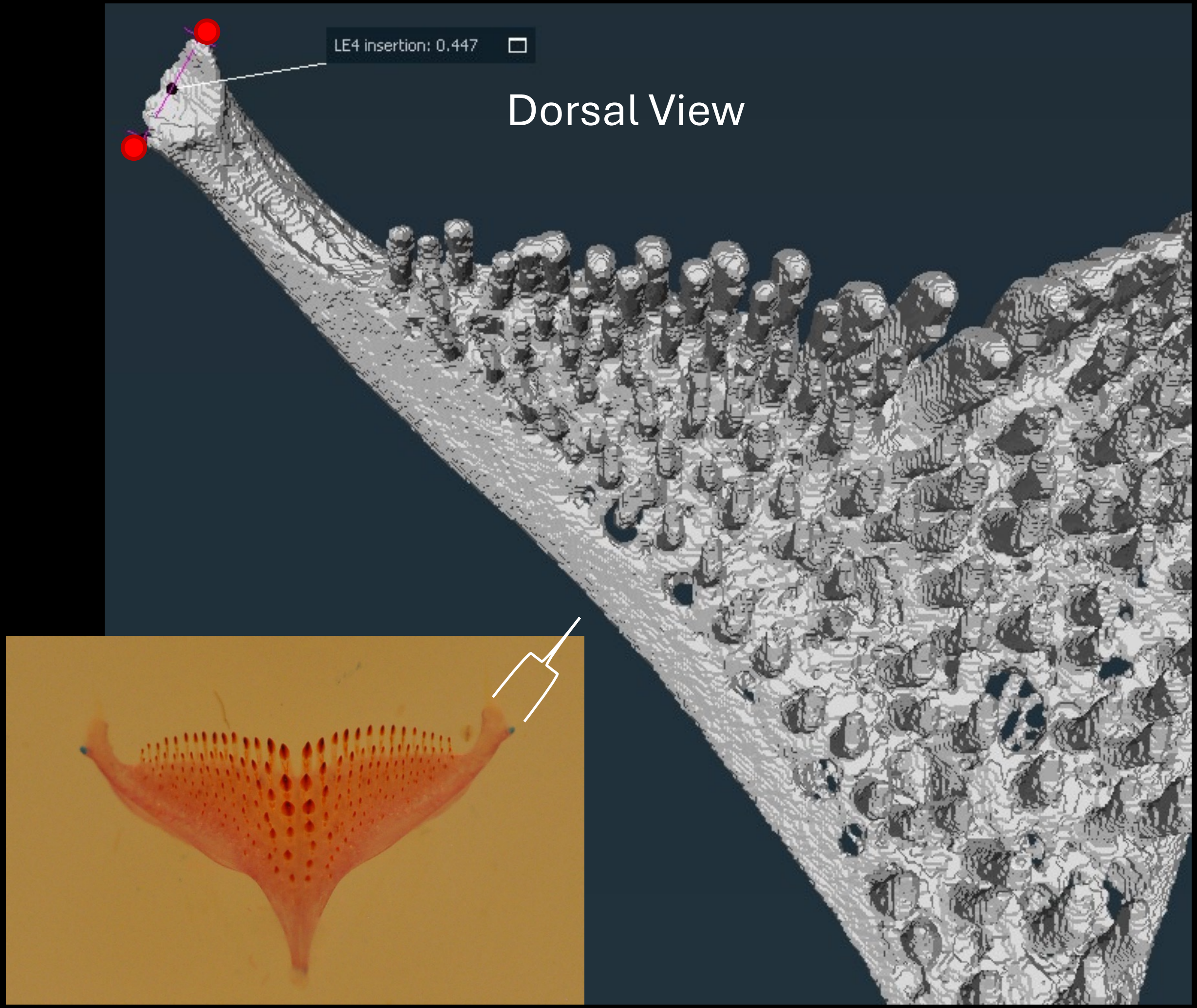



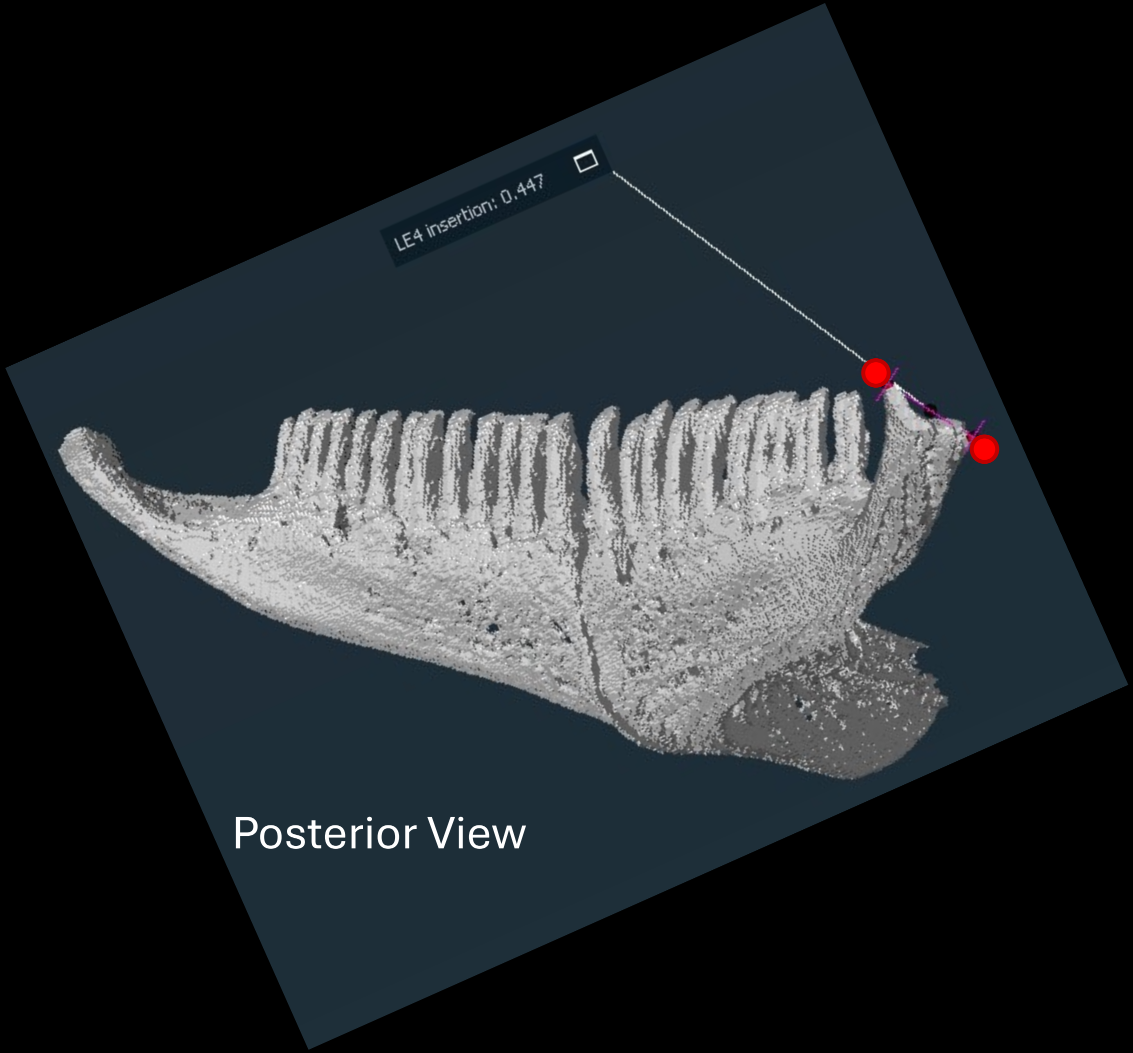

| Lower Pharyngeal Jaw Tooth Width | Average diameter of the three largest teeth on the fifth ceratobranchial bone. Measured using orthoslices in LV. |
| --- | --- |

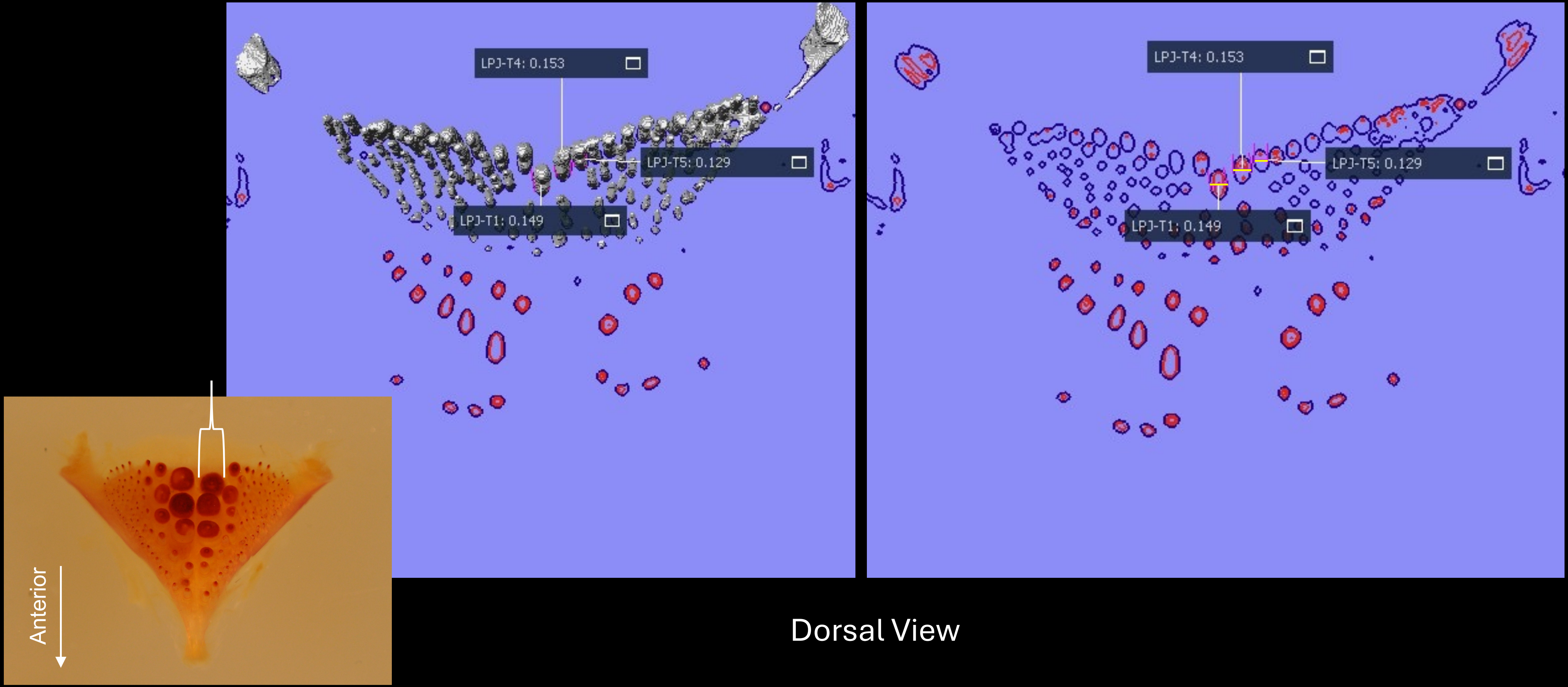


Dorsal View

| Upper Pharyngeal Jaw Length | Maximum anterior-posterior axis of the third and fourth pharyngobranchial bones |
| --- | --- |

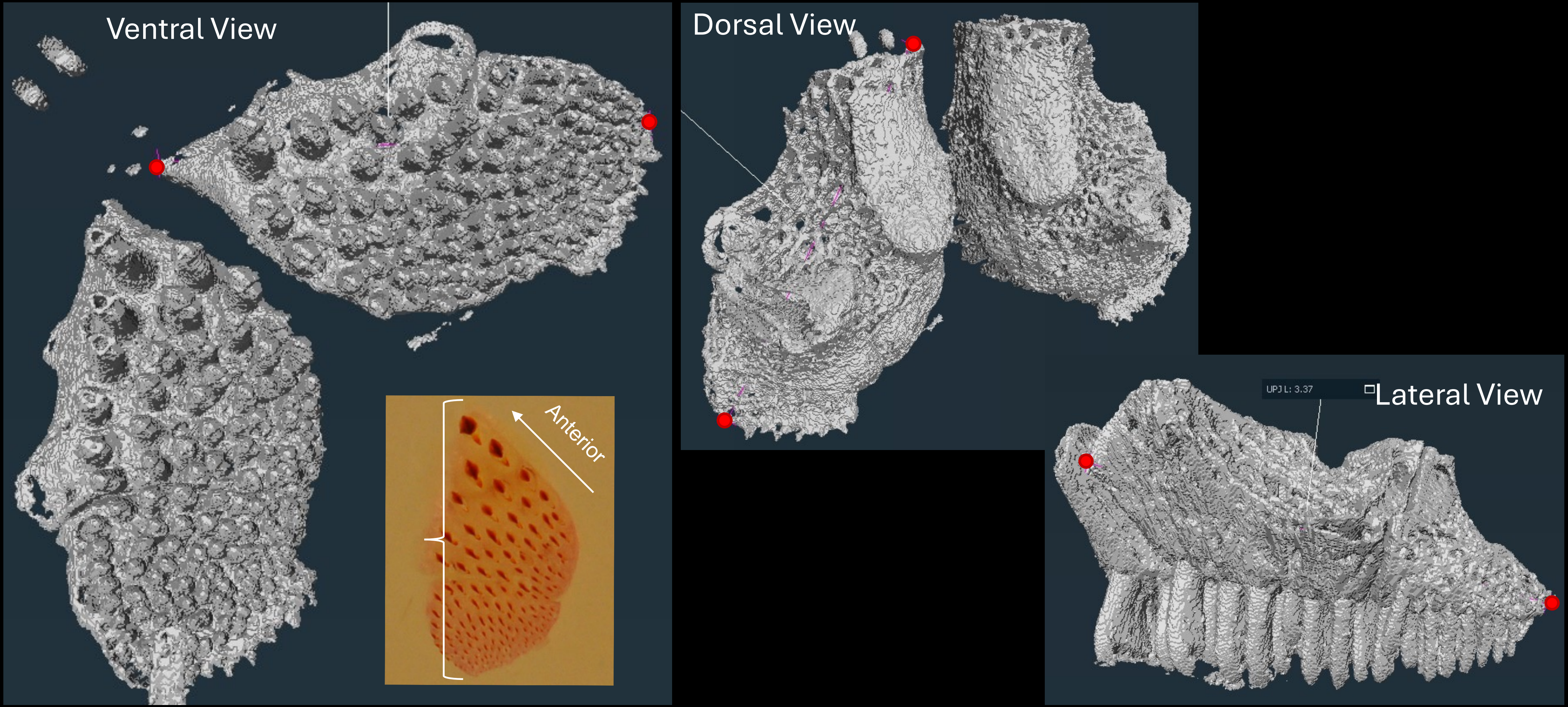

| | |
|---|---|
| Upper Pharyngeal Jaw Suture Width | Distance along the sutured line between the third and fourth pharyngobranchial bones |

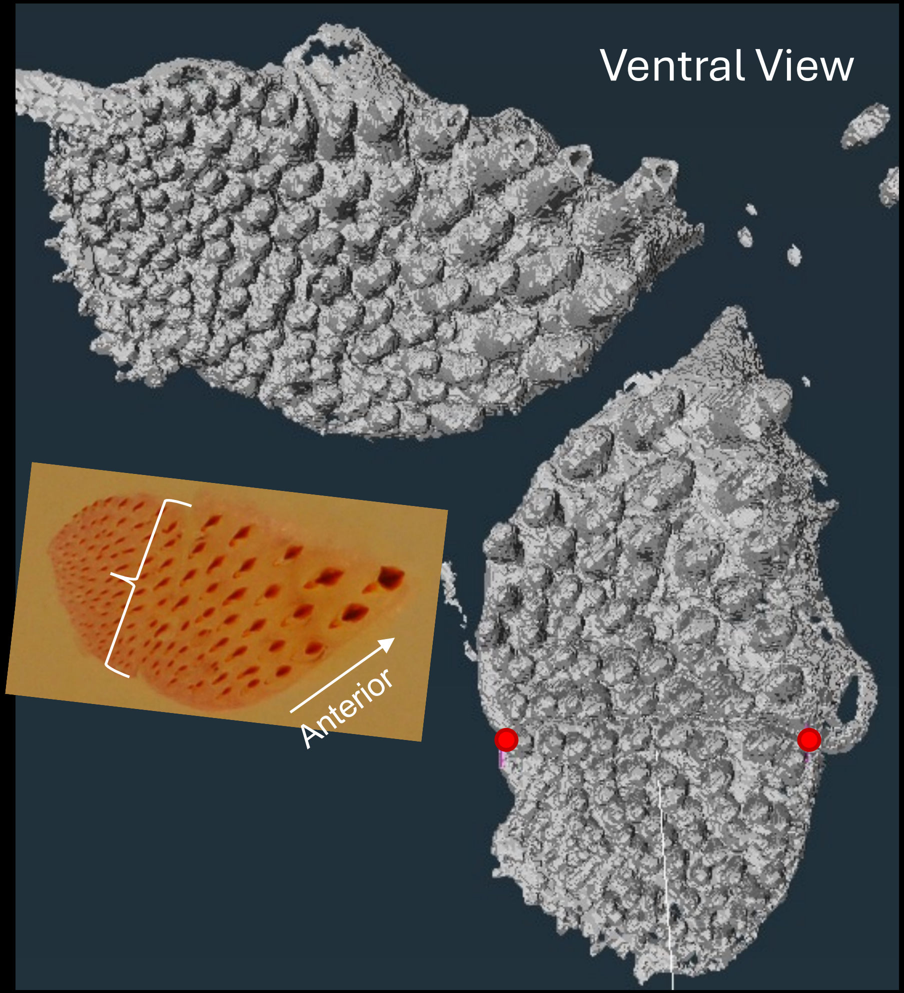



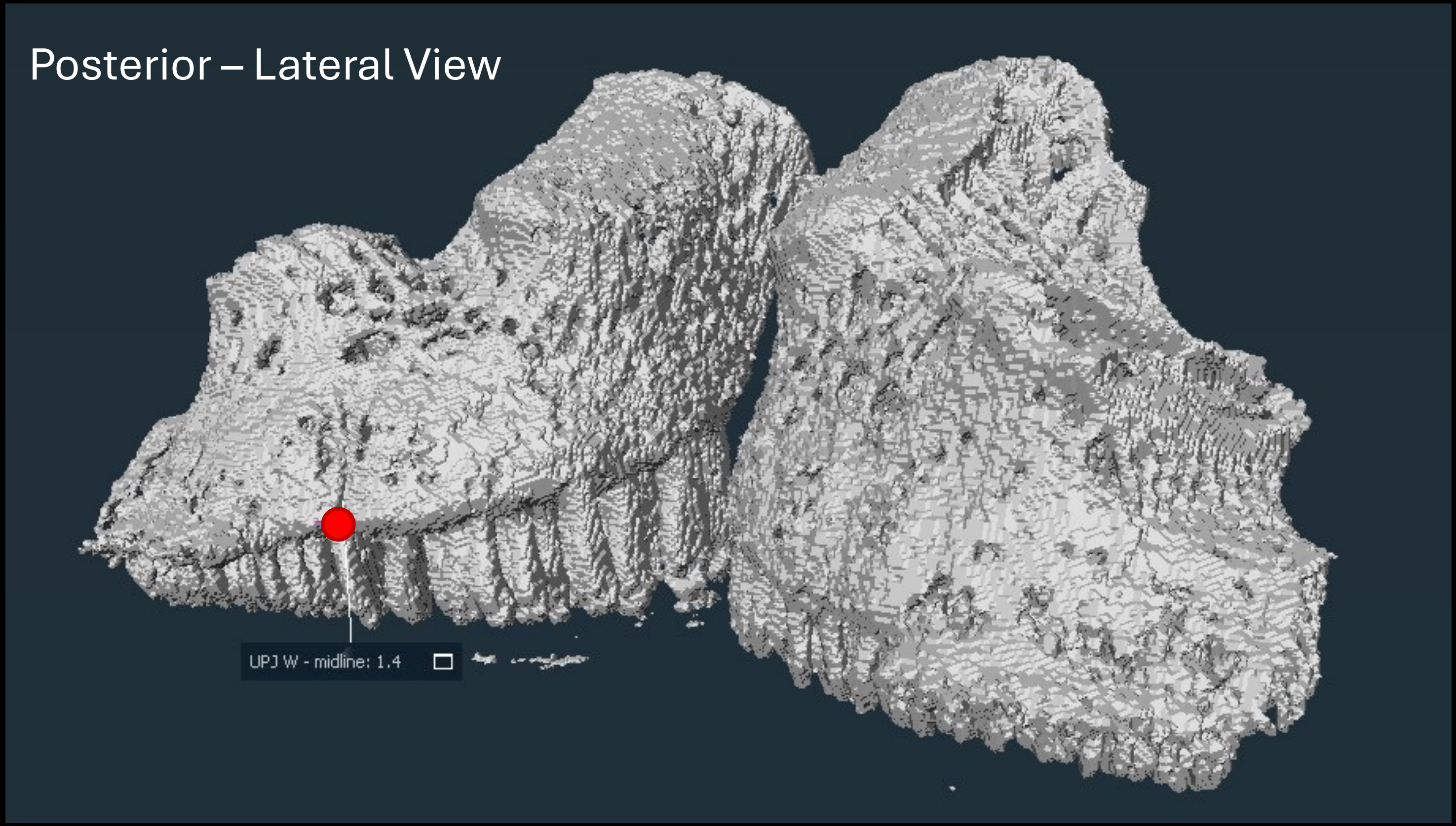

| | |
|---|---|
| Upper Pharyngeal Jaw Depth | Maximum dorsal-ventral distance of the third pharyngobranchial bone. Two measurements were made to include teeth and exclude tooth length (i.e., measured from the tip or the base of the most anterior tooth, respectively, to the dorsal margin of the third pharyngobranchial bone). |

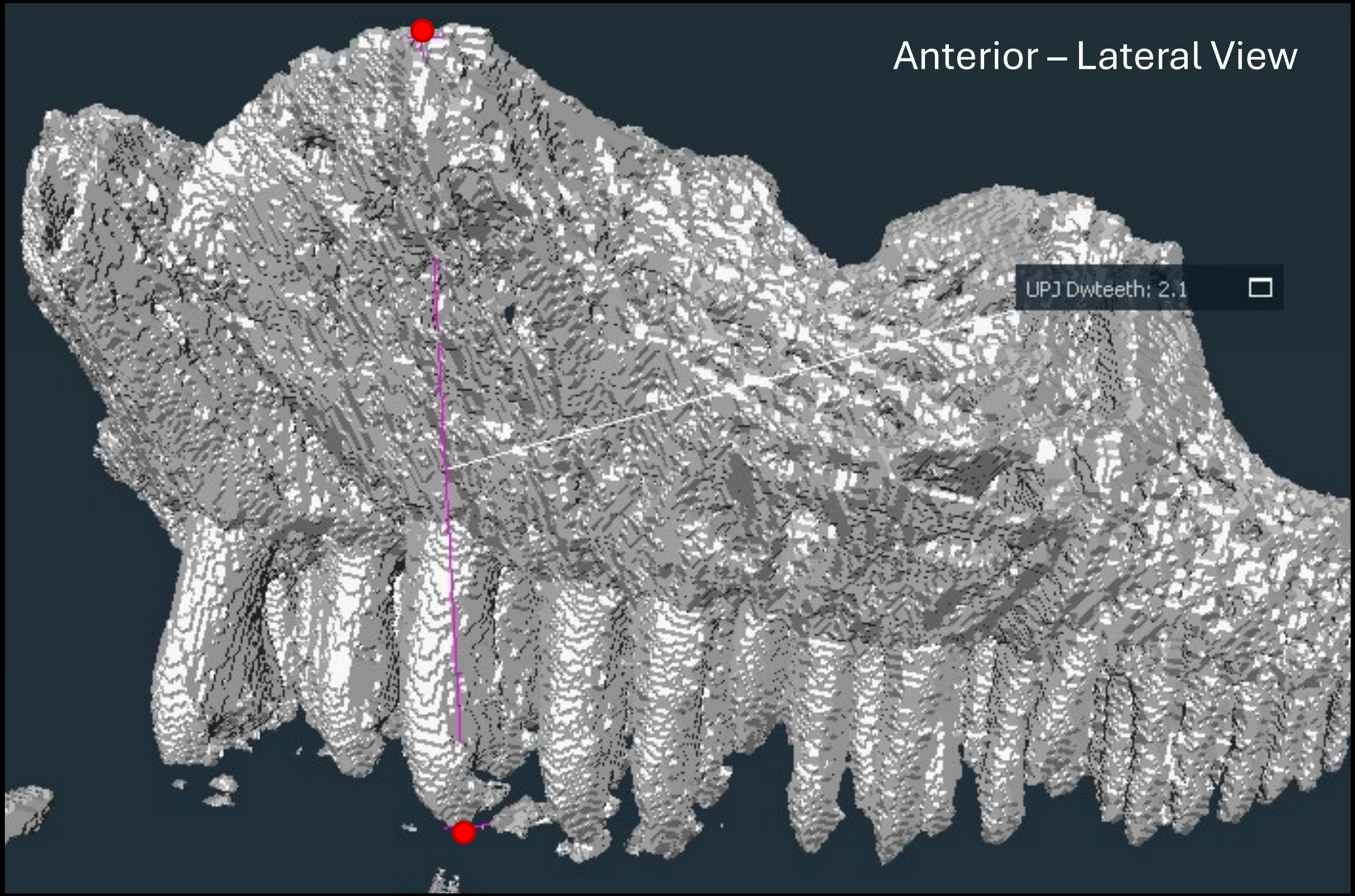


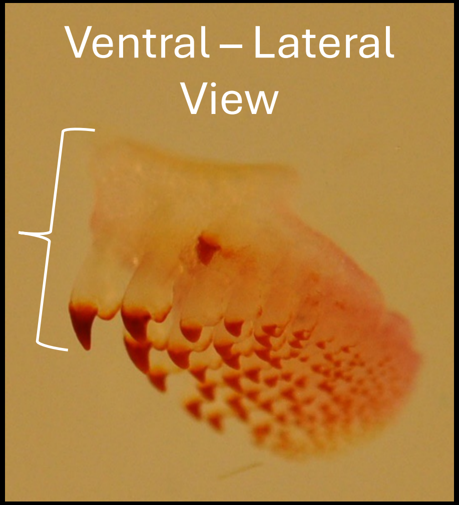

| | |
|---|---|
| Upper Pharyngeal Jaw Facet Diameter | Anterior-posterior distance of the articulation facet of the third pharyngobranchial bone that contacts the neurocranium |

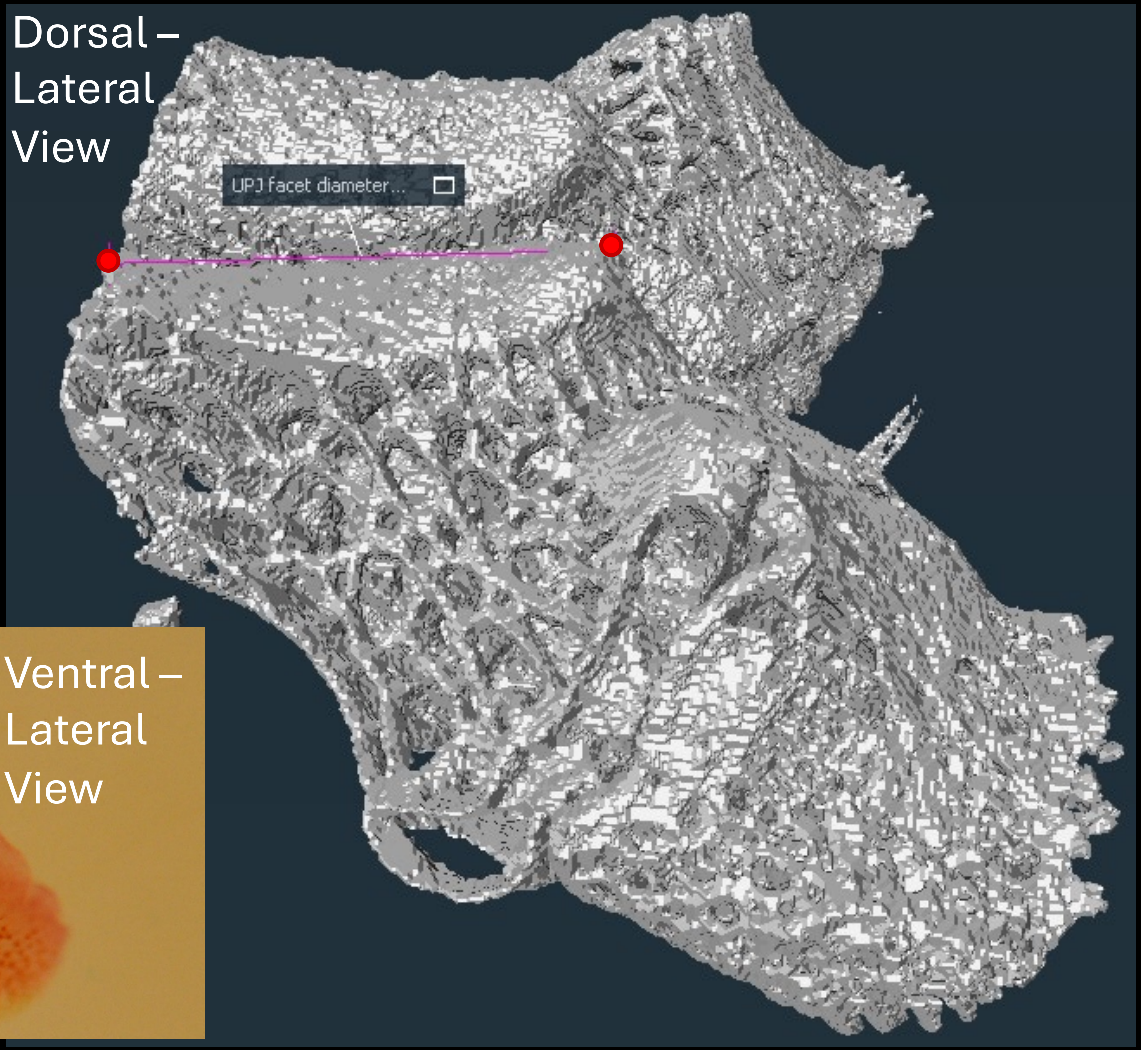


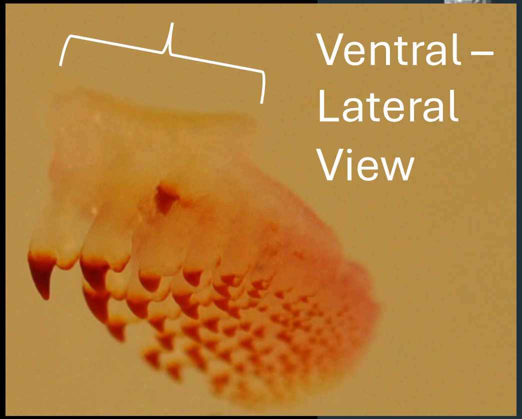


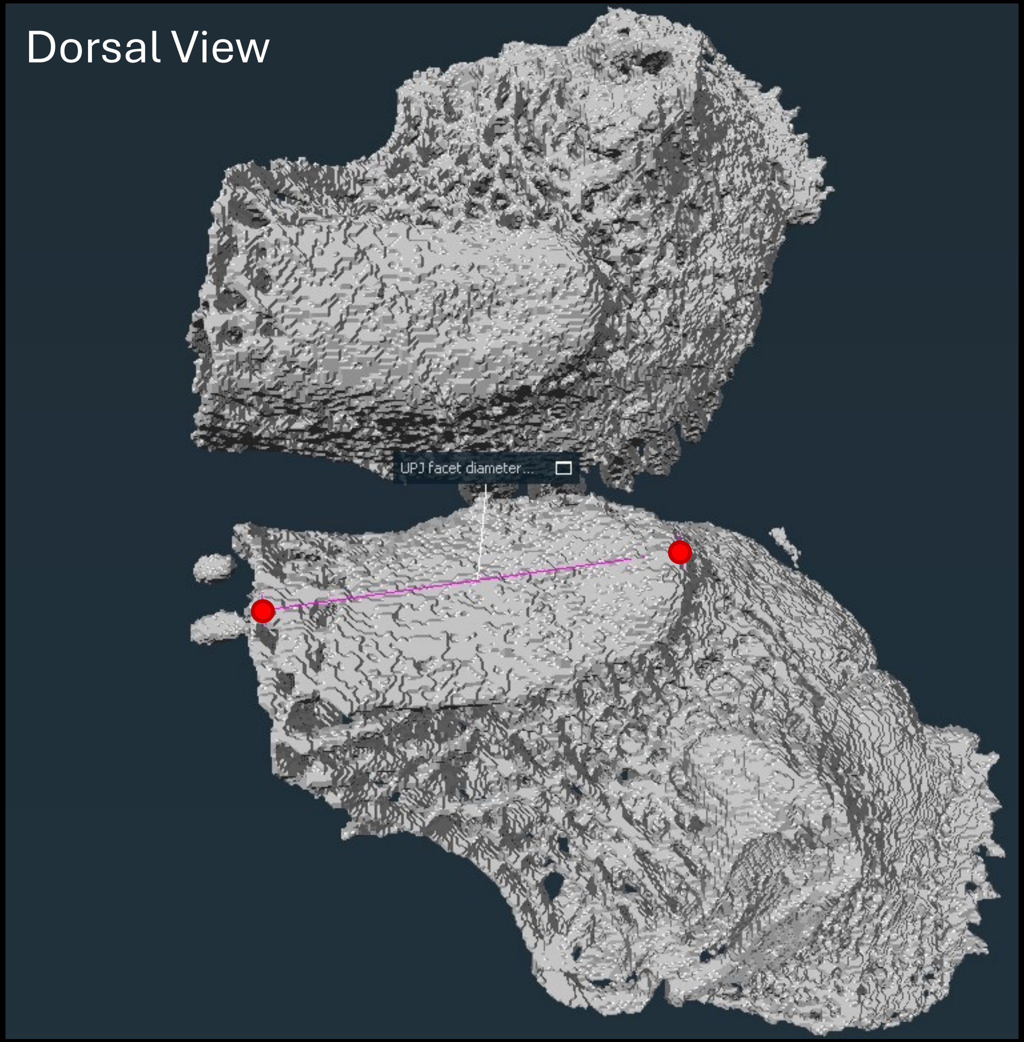

### Collecting linear measurements in Avizo

#### PART 1: Overview of Avizo

With the following resources, you can begin to familiarize yourself with Avizo – general help, scan reorientation

#### PART 2: Load and reorient data

1. Record the **specimen information** in data sheet
2. Determine **slices of interest** -- start and endpoints
   a. Record total slices and start + end points of the loaded slices in your data file (sections count in the rec file)
3. Determine **voxel size** (image pixel size in rec file)
   a. Record image pixel size in data file – this value, along with the number of files (higher the better) and the amnt of image rotation (lower the better), tells you about the resolution. The smaller the value the more resolution
   b. Transform this from micro to millimeters (divide by 1000)
   c. Enter information into Avizo
4. Select to **load the whole file** into Avizo memory
5. Create a **volume rendering** (Select data → search + select volume rendering)
   a. Adjust the setting so you only see the structures you are interested in. To do this toggle both knobs so they are moreso in the middle of the color scale
      i. Can also adjust opacity
   b. Record the range values in your datasheet for future use
   c. Turn off the auto adjust range (edit → options → uncheck auto adjust range)
   d. Look at the volume rendering from different angles to make sure all traits of interest are visible
6. Add **line probe** and use it to set your horizontal axis the horizontal axis through the specimen (Select data → search and select line probe)
   a. Use the cursor to move the orange and red points to the end points of the horizontal axis.
      i. Note – these points may flip around but it will stay on your selected areas
7. Add **axes** to orient your specimen in 3D space (View (top left drop down menu)→ axes)
   a. This box should not be connected to your specimen23
8. **Reorient your data** in 3D space so that your horizontal axis is parallel to the x axis (red) and perpendicular to the z axis (y)
   a. Select data → search + select **Transform editor** (can also select by clicking the box the circles in the middle and around the edges)
   b. Use the cursor + the green spheres to toggle the specimen into the correct orientation
      i. Be sure to look at the specimen in all views (e.g., xy, xz (most important), and yz)
      ii. Head should be facing left, pointing towards the z axis (blue) which will also outline the dorsal-ventral margin of the spp; the x axis (red) should outline

the anterior-posterior margin of the spp; the y axis (green) should outline the medial-lateral margin of the spp

        iii. DO NOT make the scan larger or smaller using the white boxes. This will change your raw measurements
            1. Moving in the space (click within the white box to move) should be fine

**9. Resample the transformed image** (Right click data → search + select Resample transformed image)
    a. Choose Lanczos interpolation, extended mode, and voxel size preservation
    b. Select Apply
        i. Note – this may be quick or it could take a while depending on the size of your file.
        ii. Note – This step will make your data significantly larger but we will take care of that in the next step
    c. Add a **volume rendering** (Use the cursor to drag the line from the original volume rendering to connect to the transformed data; or create a new rendering)
        i. Adjust the range settings if necessary
        ii. Look at the volume rendering from different angles to make sure all traits of interest are visible
        iii. Add a bounding box to the new data to determine the size/amount of space in the resampled data. If extra space, proceed to step 9

10. **Crop** the resampled data
    a. Turn off transform editor transform editor, line probe, and any other tools used to visualize the resampled data
    b. Search and select **extract subvolume**
        i. **Use the** cursor to adjust the blue corners of the box to encompass the space the you want to sample – be sure
            1. Be sure to look at the specimen in all views (e.g., xy, xz (most important), yz, and from a dorsal view (no button))
        ii. Click apply
        iii. Turn off extract subvolume (click the blue square within the box)

**11. Save project** as a brand new project (File → save project as)
    a. Move volume rendering, bounding box, and any other visualization tools to the newest data object
    b. Create a new folder with the specimen name including the tag and species name
    c. Save the data (I’d suggest only save the cropped data) + the project (File → save project as; save the data)
        i. Select minimize computation
    d. Delete all excess items in the project space to clear up memory in Avizo
        i. Select all old data and action object (shift + select) and move them to the trash to delete them
    e. Save project one more time

### PART 3: Make linear measurements

***Additional Resources –*** *segmentation*, *creating animations*, *point-by-point guide*

1. **Add multiple Ortho slices** for each axis view (3 minimum; can do more if you want ant-post or dor-vent slices for certain measurements). For each…
   a. Change the frame color to match the color of the axis that it is moving along
   b. Change the colormap to constant (edit → constant color) and change it to a light shade of frame color (i.e., if frame color is red, change the color to light red; double click box and select color)
   c. Change the colormap range to match the range of the volume rendering
   d. Rename to the axis label (e.g., Ortho Slice_xz_G; select ortho slice → click F2 on keyboard)
   e. Pin the slice number so that is easily accessible when making measurements
   f. Add isocontour slice (right click ortho slice → search + select isocontour slice)
      i. Set colormap to physics (edit → physcis.icol)
      ii. Change the range to match that of the volume rendering + orthoslice
      iii. Set Quality to low and Values: set num a bit higher so you can see an outline of the specimen in that slice clearly when the volume rendering is off
2. **Segment pharyngeal jaws and other elements** (right click data → search + select ‘edit new label field’ – this will create …labels.am dataframe in the project view)
   a. Unselect 3D and 2D views for the exterior and inside materials
   b. Click Add under the materials panel to create a new material
      i. Double click to rename the material
      ii. Double click the colored square to change material to a new color
      iii. Select the 3D and 2D views
   c. Toggle the slices in each view to see the pharyngeal jaws clearly
   d. Select ‘Volume’ and ‘Show in 3D’ within the selection panel to on
   e. For each structure of interest – select the structures of interest with the magic wand (find and click the magic wand in the Selection panel)
      i. Set the masking range to match that of the volume rendering + isocontour slices – this will make all bone structures a blue color; Make sure you are only previewing in 2D
      ii. Set *All slices and Same material only* to on
      iii. Use the magic wand to click on the pharyngeal jaw in one of the views – This will make all structures of the same density(?) light up in purple on the 2D slices and in 3D in the morphospace
         1. Toggle the masking range to expand or reduce the selected structure
      iv. Once you have the structures of interest, select the material you’d like to add it to in the materials panel and click the plus button in the selection panel to add the selection to the material
         1. You can use the erase button in the selection panel to deselect everything
         2. You can use the subtract button in the selection panel to remove selected structures from the materials panel
      v. If too many structures are highlighted with the wand…

            1. add everything to the material
            2. Then use the lasso to circle the areas that you want to remove in the 3D panel. This will select all materials in that area in every slice through the scan. It will take a while to select everything
            3. Once everything is selected, select the material you’d like to subtract the selected area from in the materials panel and click the minus button in the selection panel to subtract the selection to the material (this may take a minute to complete)
    - **f.** Switch back to the project view
    - **g.** Toggle the volume rendering off
    - **h.** Right click .labels.am dataframe → search + select **Generate Surface**
        - **i.** Change Settings so only extra material is on and no smoothing occurs
        - **ii.** Click apply – this will create a .surf dataframe in the project view
    - **i.** Right click .surf dataframe → search + select **Surface View** (this will show the segmented materials)
    - **j.** Change surface view settings to
        - **i.** Draw style → more options → opaque (leave everything else as is)
        - **ii.** Colors – constant if youd like to change the colors
            1. Colormap – Change the range to match that of the volume rendering + orthoslices; double click the box to change the color
    - k. Pin the buffer mode to the properties panel.
        - i. To turn off a material…
            1. Select the material of choice in the second dropdown box
            2. Click show/hide
            3. Click remove
        - ii. To turn on a material…
            1. Select the material of choice in the second dropdown box
            2. Click show/hide
            3. Click add

**3. Make linear/angular measurements on head**

    - a. Click the **measuring tool** to start a new entry
    - b. For linear measurements – Click once using the cursor to set the first endpoint; use the hand and/or the axis view buttons to rotate the view of the structure and use the orthoslices if needed to pinpoint the location of certain endpoints; Click again with the cursor to set the second endpoint
        - i. If using the slices to pinpoint an endpoint…
            1. you may need to change what the endpoint is snapping to using the Snap box
            2. once you pinpoint a location, turn off the volume rendering and put the endpoint where the 3 slices intersect
            3. Use the blue boxes in the project or properties view to toggle volume rendering, ortho slices, and any other tools on and off
        - ii. Most of the time you can use the fast measurement mode. At times it may be better to use the accurate measurement mode when there is extra

material in the scan (this is especially necessary when measuring internal structures such as the pharyngeal jaws)

   c. Add the relevant info to the Text box
      i. Add the trait name in the title box
      ii. Add any notes to the note box
         1. I often add the slice numbers if I have used them to pinpoint a specific locations and any concerns I have about the measurements
         2. For any ant-post or dor-vent positions record if it is in front/above (pos) or behind/below (neg) reference lines
   d. Check to make sure the measurement is correct
      i. Is it on the right endpoints?
      ii. Inputting the voxel size when you load in the data allows the computation of trait lengths in millimeters. Does the measurement seem to be in millimeters?
         1. If you need to change the voxel size, select the data → crop editor → change the voxel size in all three boxes
      iii. Does it seem to be correct in terms of scale, compared to other measurements?
   **e.** Lock/unlock the measurement so you do/don’t have the ability to move it with the lock; view/hide the measurement with the eye

**4. Measurement definitions and images can be found prior to this guide**

For similar guides on doing this process in 3D slicer, please refer to this guide by Mikki Law and Buser et al., 2020 – *The Natural Historian's Guide to the CT Galaxy: Step-by-Step Instructions for Preparing and Analyzing Computed Tomographic (CT) Data Using Cross-Platform, Open Access Software*
